# Retinoic acid-mediated epithelial reprogramming drives tube morphogenesis in hidradenitis suppurativa

**DOI:** 10.64898/2026.12.01.770381

**Authors:** Alex S. Reznik, Laura P. Doyle, Andrew M. Overmiller, Khashayar Afshari, Kyutae D. Lee, Takashi K. Satoh, Sandra Predic, Lauren Fernandez, Raji R. Nagalla, Tammy Gonzalez, Nathan C. Balukoff, Devin Miller, Gabriela E. Beraja, Jelena Marjanovic, Andrew P. Sawaya, Rivka C. Stone, Tongyu Cao Wikramanayake, William Silverman, Laura Calabrese, Barry I. Resnik, Sydney Resnik, Natasa Strbo, Robert S. Kirsner, Maria I. Morasso, Hadar Lev-Tov, Lars E. French, Marjana Tomic-Canic, Irena Pastar

## Abstract

Tube morphogenesis is fundamental to organ formation but mostly dormant in adult epithelialized tissues outside neoplasia. During embryogenesis, retinoic acid (RA) gradients direct tissue patterning and cell-fate specification, whereas in adult tissues, RA primarily regulates epithelial homeostasis and stem-cell function. Hidradenitis suppurativa (HS) is a chronic inflammatory disease originating in the hair follicle, with genetic susceptibility linked to the epithelial stem-cell regulators SOX9 and KLF5. HS lesions can progress into epithelialized luminal structures known as tunnels that resist current therapies and frequently require surgery. How follicular progenitors undergo the profound cell-state transition required to generate these structures remains unknown. Here we identify spatially organized RA-associated epithelial programs across histological states of HS progression. The earliest hair follicle-to-tunnel transition was marked by induction of the RA-synthesizing enzyme ALDH1A3, positioning RA pathway activation at the onset of tunnel morphogenesis, while network analyses identified PITX1 as an upstream regulator of keratinocyte reprogramming toward an oral mucosal-like epithelial state. Epidermal PITX1 overexpression in an inducible mouse model recapitulated epithelial cell-state switching through modulation of SOX9 and KLF5, increased immune-cell infiltration, whereas pharmacological ALDH inhibition reversed PITX1-dependent phenotypes. Systemic treatment with isotretinoin was also associated with earlier progression to surgery in patients with HS. Together, these findings identify an autoregulatory ALDH1A3-RA-PITX1 circuit that drives epithelial reprogramming in HS. Thus, pathological epithelial structures can arise through reactivation of embryonic tissue-patterning programs while remaining distinct from oncogenesis.

## INTRODUCTION

Tissue regeneration requires adult cells to reacquire lineage plasticity and maintain tissue identity. Retinoic acid (RA), a conserved morphogen governing embryonic patterning and organogenesis, is selectively redeployed in adult tissues to control progenitor identity, lineage plasticity, and repair^1–3^. Recent animal studies have shown that local RA availability regulates hair follicle stem cell (HFSC) plasticity during wound healing^3^, and restoring RA synthesis can confer regenerative capacity to otherwise non-regenerative adult mammalian tissues^2^. Whether lineage plasticity can be persistently reactivated in adult human epithelia to drive tissue morphogenesis remains unknown.

Hidradenitis suppurativa (HS), an inflammatory skin disease originating from the pilosebaceous unit^4–7^, provides an ideal human context to study this phenomenon. As HS progresses, epithelial progenitors invade the dermis and generate branching epithelialized tubes that form tunnels in advanced disease. HS tunnels are persistent structures that sustain inflammation and are frequently refractory to anti-inflammatory therapy^8,9^. Thus, rather than representing dysregulated repair alone, HS provides a human model for investigating how epithelial reprogramming drives de novo tubular morphogenesis in chronically inflamed adult skin.

RA provides a potential mechanistic link between lineage plasticity and pathological morphogenesis in HS. In murine skin, injury-induced changes in RA permit HFSCs to enter a state of lineage plasticity that must subsequently resolve to restore tissue identity^3^. This state is characterized by convergence of normally distinct SOX9 and KLF5 lineage programs, a form of lineage infidelity that is transient during wound repair but persists in skin cancers, where lineage and stress transcription factors cooperate to activate oncogenic enhancers^3,10,11^. Intriguingly, SOX9 and KLF5 are also implicated in genetic susceptibility to HS^12–14^. HS therefore presents an unusual biological paradox: epithelial progenitors acquire sustained lineage plasticity sufficient to construct a new epithelialized tubular architecture yet remain largely constrained from malignant transformation^15,16^. Understanding how HS uncouples persistent lineage plasticity from oncogenesis may reveal mechanisms that preserve epithelial identity and suppress cancer during tissue reprogramming in the adult organism.

Here we show that HS tunnel morphogenesis is governed by spatiotemporal reactivation of RA signaling gradients. The earliest HF-to-tunnel transition is marked by induction of the RA synthesizing enzyme ALDH1A3, while network analyses identify PITX1 as an upstream regulator that redirects keratinocytes towards an oral mucosal-like epithelial identity. Together, these findings define an autoregulatory ALDH1A3-RA-PITX1 circuit that reinstates developmental patterning in adult human skin. HS thus reveals an unexpected capacity for adult human epithelial progenitors to undergo extensive lineage reprogramming and generate de novo epithelial tubes while avoiding malignant transformation, providing a human model for dissecting how to facilitate regenerative plasticity and restrain oncogenesis.

## RESULTS

### Spatial transcriptomics maps the histological spectrum of HS lesions

Tissue heterogeneity has challenged previous efforts to resolve the transcriptional states that incite and sustain HS tunnel morphogenesis^8,16–20^. Leveraging this intrinsic heterogeneity, we assembled spatial transcriptomic (ST) profiles of 20 HS samples spanning Hurley stages I–III and a range of lesion morphologies to compare epithelial states across the histological spectrum of disease (**Supplementary Table 1**), thereby capturing key transitions along the natural course of HS progression and tunnel formation (**Fig. 1a-c**)^20,21^.

**Figure 1.**
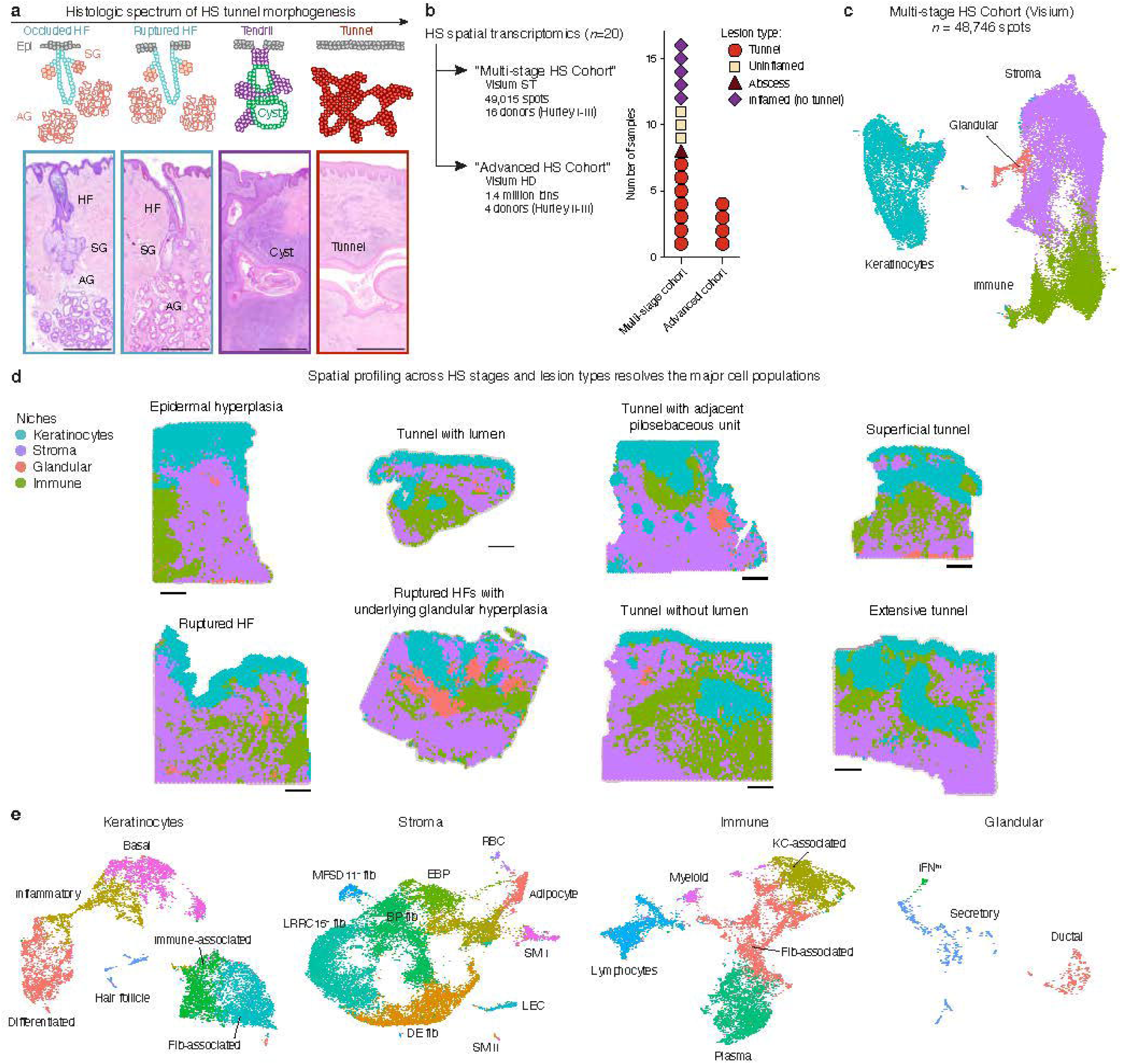
Spatial transcriptomic profiling across the clinical and histologic spectrum of hidradenitis suppurativa skin lesions. **a**, Representative histological images of hidradenitis suppurativa (HS) skin samples, spanning from early HS histology (left, follicular dilation and rupture, cyst formation) to advanced (right, dermal tunnel). Hematoxylin and eosin staining. Histological examination verified features of early and late tunnel development including hair follicle (HF) occlusion, dilation, and rupture, as well as cysts, epithelialized tendrils, and tunnels. Scale bar, 1 mm. **b**, Cohort design of multi-stage and advanced HS cohorts. Each cohort addressed different HS clinical stages and lesion types and was profiled with complementary spatial transcriptomics platforms (ST, *n* = 20 patients). The multi-stage cohort was profiled on the Visium platform (*n* = 16 patients, Hurley I-III HS). The advanced HS cohort was profiled on the Visium HD platform (*n* = 4 patients, Hurley II-III HS). Each point represents an individual sample from a single donor. **c**, UMAP from 16 HS skin samples in the multi-stage HS cohort labeled by major cell niches. Each point represents a 55 μm Visium spot. **d,** Spatial localization of major HS cell niches across Hurley stages. Major cell niches labeled in **d** mapped onto Visium sections from two representative samples per Hurley stage. Scale bar, 1 mm. **e**, UMAPs of the keratinocyte, stromal, immune, and glandular populations identified by Visium and labelled by subniche. Fib, fibroblast; DE, dermal-epidermal interface; BP, B cell/plasma cell-associated; EBP, endothelial/B cell/plasma cell-associated; SM, smooth muscle; RBC, red blood cell; LEC, lymphatic endothelial cell; KC, keratinocyte; IFN, interferon; UMAP, Uniform Manifold Approximation Projection. See **Extended Data Fig. 1** for the annotation markers and **Extended Data Fig. 2 and 3** for comprehensive spatial maps of all 16 samples by niche and histologic annotation.

We defined the major keratinocyte, stromal, immune, and glandular populations in HS across 16 patients with and without tunnels using Visium ST (hereafter “multi-stage HS cohort”) (**Fig. 1d,e, Extended Data Fig. 1a-d**). Keratinocytes were detected across all HS stages and proximate to inflammatory infiltrates, supporting their involvement in the structural transformation of the pilosebaceous unit into the tunnel epidermis (**Fig. 1a-e, Extended Data Fig. 2,3**), and consistent with active tissue remodeling in HS and other fistula-associated diseases^7,18,22–29^. Notably, a glandular niche was readily detected across the multi-stage cohort, whereas fewer hair follicle (HF) niches were detectable in advanced lesions (**Extended Data Fig. 3)**.

### HS keratinocytes undergo developmental reprogramming during tunnel formation

Given the loss of HF architecture, and prior evidence of transcriptional remodeling in HS lesional skin^22,30^, we leveraged within-donor surface-tunnel pairs using lesional interfollicular epidermis (“surface”) as disease matched comparator to identify epithelial programs driving tunnel morphogenesis (**Fig. 2a-d, Extended Data Fig. 4**). This paired design controls for inter-individual variability and distinguishes tunnel-associated programs from the broader transcriptional changes of HS lesional skin. Among 6 donors with matched surface and tunnel epithelium, we identified 2,276 differentially expressed genes (DEGs),1,315 enriched in tunnel, and 961 enriched in surface epidermis (**Fig. 2c-d**, **Extended Data Fig. 5a**, and **Supplementary Table 2**). Tunnel epidermis acquired a mucosal-like *KRT4*/*KRT13* program, in line with recent studies^18,19^, accompanied by induction of RA pathway genes (*ALDH1A3*, *CRABP2*, *STRA6*) and developmental regulators (*PITX1*, *FOXC1, PRICKLE1, WNT11*)^31–34^. *WNT11* transcripts localized to the tunnel roof and dilated HF, whereas *FOXC1* transcripts were detected in tunnel epidermis, dilated HF, and glands, consistent with the activation of developmental signaling programs associated with branching morphogenesis in kidney and lung development^35–37^ (**Extended Data Fig. 5b**). The upregulated RA signature of HS tunnel keratinocytes was reproduced across multiple bulk and scRNA-seq profiles of HS (**Extended Data Fig. 6,7**).

**Figure 2.**
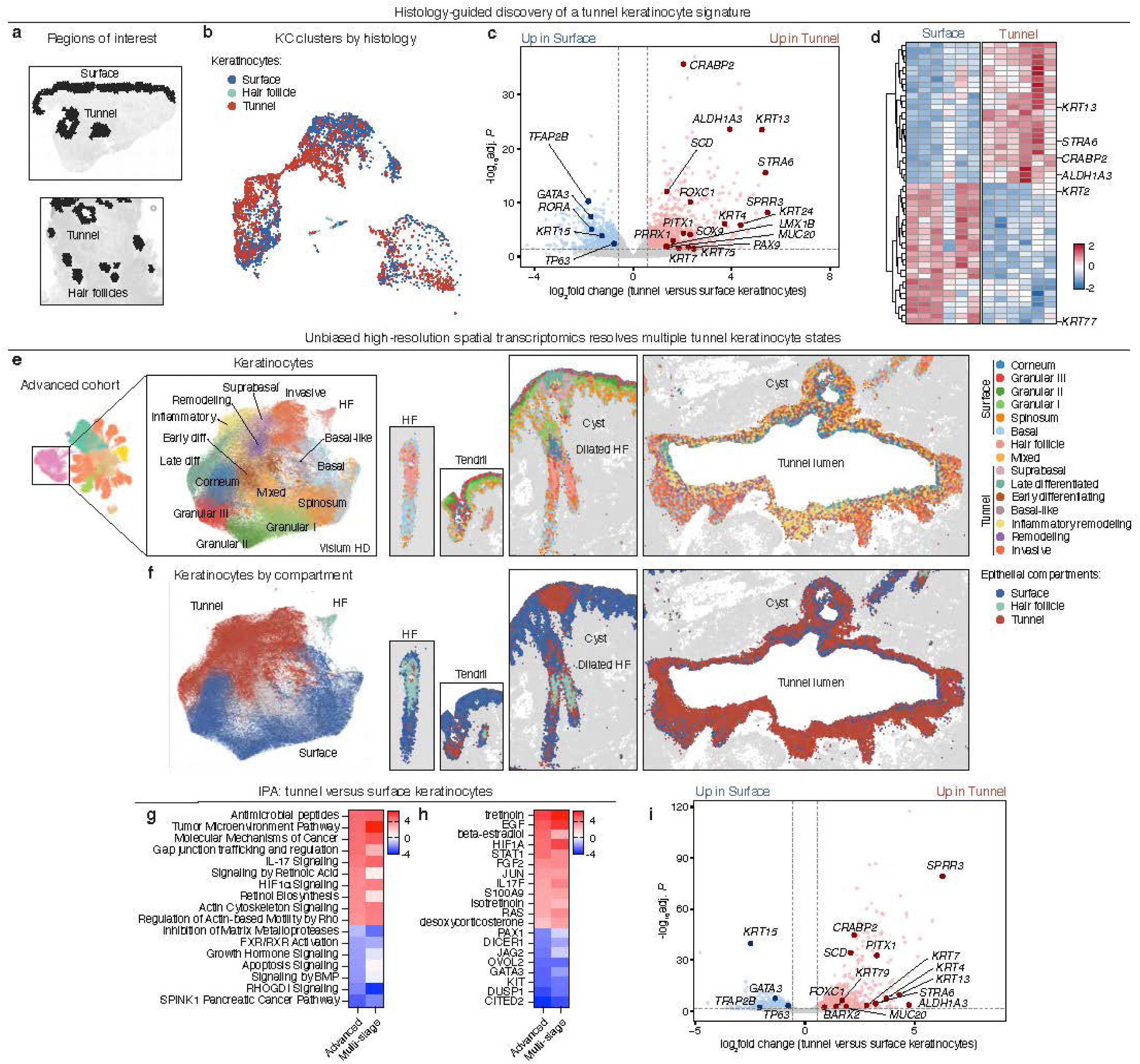
The HS tunnel keratinocyte state is characterized by dysregulated retinoic acid and developmental epithelial programs. **a**, representative tunnel-containing samples with surface, tunnel, and HF compartments. The samples were manually annotated by a board-certified dermatopathologist. Histological annotations of all 16 samples are shown in **Extended Data Fig. 3**, and by compartment in **Extended Data Fig. 4. b**, UMAP of keratinocytes from 16 HS skin samples in the multi-stage HS cohort, labelled by surface, tunnel, and HF. **c**, Volcano plot representing differential expression of tunnel versus surface epidermis from the multi-stage cohort profiled by Visium. *n* = 6 paired surface and tunnel epidermis samples. Spots were aggregated into donor-level pseudobulk profiles and analyzed using DESeq2. DEGs were defined by *P*_adj_ < 0.05 (horizontal dashed line) and |log_2_fold-change| > 0.585 (vertical lines). Red and blue points indicate significantly upregulated and downregulated genes, respectively; grey points did not meet significance thresholds. **d**, Heatmap showing top DEGs between tunnel and surface keratinocytes in the multi-stage cohort. **e-g**, Unbiased high-resolution Visium HD spatial transcriptomics was performed on four HS skin samples from the advanced cohort (Hurley II-III). **e**, Left, UMAP of coarse cell-type annotations. Colors correspond to different cell populations. Specific annotations of the advanced cohort are shown in **Extended Data Fig. 9 and 10**. Right, UMAP of keratinocyte subclusters with unbiased clustering and mapping to histologic compartments (surface, tunnel, hair follicle). Accompanying spatial maps of representative advanced HS cohort samples spanning early and late HS histology, from left to right. **f**, Keratinocyte UMAP with surface, tunnel, and HF annotations, with accompanying spatial maps. **g-h**, Ingenuity pathway analysis of tunnel versus surface keratinocytes from the advanced and multi-stage HS cohorts. **g**, Canonical pathways. **h**, upstream regulators. **i**, Volcano plot of DEGs between tunnel and surface keratinocytes from the advanced HS cohort. Significance thresholds were identical to panel **c**. HF, hair follicle DEGs, differentially expressed genes; UMAP, uniform manifold approximation projection.

Supporting the specificity of RA pathway activation in HS tunnels, the RA-synthesizing enzyme ALDH1A3 was uniquely elevated in HS compared with 26 other inflammatory skin diseases (**Extended Data Fig. 8a-d**). Conversely, epidermal fate regulators *KLF5*, *GATA3*, and *RORA*^11,38–41^ were selectively suppressed in tunnels compared to both surface and HF epidermis (**Fig. 2c**), suggesting that tunnel formation involves coordinated loss of epidermal identity and acquisition of RA-associated developmental reprogramming. Gene ontology (GO) analysis further supported epithelial morphogenesis as a dominant HS tunnel program, with enrichment in epiboly (Normalized Enrichment Score [NES] = 2.08, False Discovery Rate [FDR] = 0.005), epithelial sheet morphogenesis (NES = 1.84, FDR = 0.019), and spreading of epidermal cells (NES = 1.83, FDR = 0.019) (**Supplementary Table 3**). Concordantly, NicheNet predicted FGF (FGF1/2/7), TGFB (TGFB1/2/3), and BMP4 signaling as candidate regulators of tunnel programs converging on pathways that govern HS^42,43^ (**Extended Data Fig. 9a-c**). These predicted interactions are consistent with epithelial-mesenchymal signaling programs implicated in appendage development and repair including HF-to-sweat gland fate transitions^44,45^.

To resolve tunnel programs at higher resolution, we profiled four prospectively collected Hurley II-III samples (hereafter “advanced HS cohort”) using Visium HD (**Fig. 2e**, *n* = 1,375,027 spots) (**Extended Data Fig. 10-12** and **Supplementary Table 4**). Unsupervised clustering of the advanced cohort resolved 15 keratinocyte states that segregated to the tunnel, surface, and HF epidermis (**Fig. 2e,f, Extended Data Fig. 11a**), confirming that epithelial transcriptional programs align with HS histologic compartments. The tunnel epidermis revealed transcriptional architectural polarization, with the roof enriched for barrier-forming programs, early and late differentiated (*DSG1*, *DSC1*, *FLG*, *LOR*) whereas protrusions were marked by invasive (*MMP1, TMSB4X*, *KRT16*), remodeling (*SPRR1B*; implicated in rapid mucosal healing^46^), and inflammatory (*IL36G* and *PI3*) programs (**Fig. 2e,f**, **Extended Data Fig. 13a,b, 14a-l**).

To assess cell-fate transitions during tunnel morphogenesis, we ordered keratinocytes in pseudotime using Monocle3. Pseudotime analysis ordered keratinocyte states along trajectories linking surface- and follicle-associated states with invasive and differentiated tunnel-associated programs (**Fig. 2**, **Extended Data Fig. 15**). Along this trajectory, we detected an early burst of tumor suppressors (*BRCA1*, *TP53*, *GRHL3*) followed by developmental (*HOXA7*, *PAX6*, *TP63*, *LHX2*, *NKX2-2*) transcription factors ([TFs], **Extended Data Fig. 15a-d**) and stress and mucosal-associated keratins (*KRT13*, *KRT6*, *KRT16*, *KRT17*, *KRT78*; **Extended Data Fig. 15e**). Coordinated *TP63* and *BRCA1* dynamics across pseudotime were consistent with positive regulation of TP63 by BRCA1 (**Extended Data Fig. 15a**), a mechanism that preserves epithelial identity and restrains carcinogenesis^47^. Consistent with this trajectory, pathway analyses found that the tunnel epidermis acquired hallmarks of tissue morphogenesis, including RA, cytoskeletal, invasive, and matrix metalloproteinase (MMP) signaling (**Fig. 2g**). Gene expression analysis further recapitulated these findings and the fidelity of our ST data (**Extended Data Fig. 16**), identifying 652 concordant genes between the multi-stage and advanced cohorts, including RA and developmental regulators (**Fig. 2h**, **Supplementary Table 2,4**). Multiple RA target genes were altered in tunnel keratinocytes, including induced *SOX9*, *KRT4*, and *KRT13*, and downregulated *GATA3* (**Fig. 2c, i**). These changes suggest transient lineage infidelity during tunnel formation, characterized by ectopic convergence of follicular, epidermal, and glandular epithelial programs that are spatially segregated in a steady state^11^.

Finally, retinoids, isotretinoin and tretinoin, ranked among the top predicted upstream regulators of HS tunnel programs in both cohorts (**Fig. 2h**), further implicating RA signaling in tunnel epithelial reprogramming consistent with the established roles of RA as a potent morphogen controlling ectodermal lineage plasticity, and progenitor fate during development and tissue repair^3,48–50^.

### Spatial organization of RA acid-associated programs in HS lesions

To define how RA-driven intercellular communication supports HS tunnel morphogenesis, we analyzed our ST data across both cohorts using CellChat (**Fig. 3**, **Extended Data Fig. 17a,b, 18a, 19a-d**). CellChat inferred invasive and inflammatory remodeling tunnel keratinocytes as multifaceted RA signaling hubs, engaging in extensive autocrine and paracrine crosstalk with epithelial populations and HF-associated mesenchymal compartments including papillary fibroblasts (**Fig. 3a**, **Extended Data Fig. 17a**). To decipher the role of epithelial RA signaling during tunnel development, we examined RA production, response, and degradation programs using custom module scores (**Fig. 3b**, **Methods, Extended Data Fig. 18b,c**). Within the multi-stage cohort, glandular epithelial cells emerged as key RA producers within keratinocyte populations, while the non-glandular epithelium supported all three RA states (production, response, and degradation) (**Fig. 3c**). In contrast to the multi-stage cohort, the advanced HS cohort, consisting of four samples with mature tunnels, was characterized by a striking decrease of the RA degradation program while maintaining RA producers and responders (**Fig. 3c, Extended Data Fig. 18c**). Spatial mapping revealed dynamic RA programs across HS stages (**Fig. 3di-iii**, **Extended Data Fig. 18b**). In early HS lesions, pilosebaceous units and AGs formed a spatially organized epithelial hierarchy, with AGs serving as a major source of RA and establishing a paracrine gradient that directed hair-follicle growth towards the deeper dermis (**Fig. 3di**). At intermediate disease stages, apocrine-derived RA gradients converged on adjacent HFs, further redirecting epithelial growth deeper into the dermis. (**Fig. 3dii).** In established tunnels, focal tunnel keratinocytes established locally sustained RA signaling niches independent of the glandular source (**Fig. 3diii, 3e**). Across both cohorts, tunnel keratinocytes had higher RA producer and responder scores, which coupled with the lack of RA degradation, supports the autonomously sustained RA signaling loop (**Fig. 3f**, **Extended Data Fig. 18c,d**).

**Figure 3.**
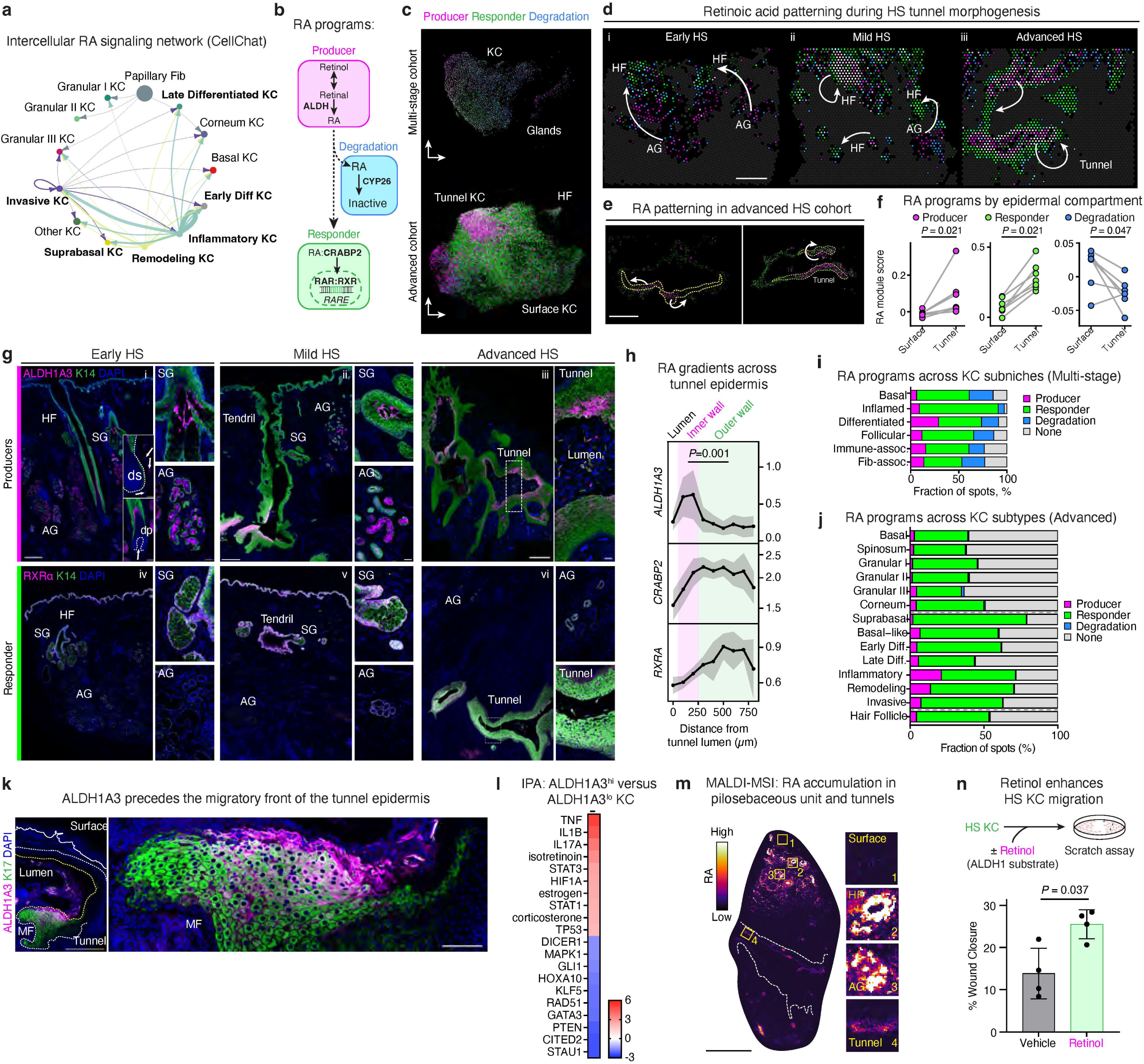
Spatial organization of retinoic acid-associated programs in HS lesions. **a**, The inferred RA signaling networks in HS. Advanced cohort samples (*n* = 4) were analyzed using spatially informed CellChat. Circle sizes are proportional to the number of cells in each group and edge width indicates the communication probability. **b**, Schematic of the major RA programs in epithelial cells, consisting of RA production, response, and degradation. RA producer and responder populations are RA target tissues whereas RA degradation indicates non-target tissues. **c,** Epithelial cells in HS exhibit multiple RA programs. Custom modules were created for each RA program and superimposed onto UMAPs. Each spot is colored by its module scores for RA production, RA response, and RA degradation. The color scale runs from low to high module score, with scores superimposed on cells expressing multiple programs. Top, UMAP of keratinocyte and glandular epithelium (*n* =13,032 spots) in the multi-stage cohort (*n* = 16 Visium). Bottom, UMAP of keratinocytes (*n* = 147,625 bins) in the advanced HS cohort (*n* = 4 Visium HD). **d,** Spatial maps of representative samples from the multi-stage HS cohort with histology spanning HS tunnel morphogenesis. Scale bar, 1 mm. **e**, Like panel d, spatial maps of advanced HS cohort. The yellow dashed lines represent spatial locations of the inflammatory keratinocytes from Fig. 2e. **f**, Tunnel keratinocytes exhibit higher RA production and response scores, and lower RA degradation scores, compared with surface keratinocytes. Per-sample module scores for RA production (left), RA response (middle), and RA degradation (right) in surface and tunnel keratinocytes. Each dot is the mean module score across all spots or bins in one sample. Grey lines connect paired regions of the same sample. Multi-stage HS cohort (*n* = 7 donors with paired surface and tunnel epidermis). A dermatopathologist annotated the surface and tunnel regions, like in Fig. 2. *P* values are from two-sided paired Wilcoxon signed-rank tests, adjusted for multiple comparisons with the Benjamini-Hochberg method. **g**, HS samples were ordered by histological progression from early to advanced HS. Top, RA producer states in keratinocytes (keratin 14, K14), as visualized by ALDH1A3 expression. Large image, Scale bar, 500 μm. For magnified regions, scale bar, 50 μm. Bottom, RA responder states in keratinocytes (keratin 14, K14), as visualized by RXRα expression. Large image, Scale bar, 500 μm. For magnified regions, scale bar, 50 μm. **h**, Distance-dependent expression of *ALDH1A3*, *CRABP2*, and *RXRA* from the tunnel lumen. Black lines indicate mean SCT-normalized expression in 8 tunnels with lumen from 5 HS samples profiled by Visium ST (multi-stage HS cohort), and shaded regions indicate standard error of the mean. Colored regions represent the inner tunnel epidermis (magenta) and outer tunnel epidermis (green). *P* values were calculated using paired pseudobulk comparisons between the inner and outer tunnel epidermis. **i**, The distribution of RA programs differs across keratinocyte subniches, notated as the fraction of spots on spatial map of RA producers, responders, degradation, or none from multi-stage cohort. **j**, Like panel i, keratinocyte subtypes express different RA programs in the advanced HS cohort. **k**, Immunofluorescence shows ALDH1A3 expression in the HS tunnel epidermis and migratory keratinocytes (keratin 17, K17). Scale bar, 500 μm (left image), scale bar 100 μm (right image). **l**, Upstream regulators of ALDH1A3^hi^ keratinocyte program. Ingenuity Pathway Analysis of ALDH1A3^high^ vs ALDH1A3^low^ keratinocytes from the advanced stage cohort. *n* = 4 samples. **m**, MALDI-MSI quantification of RA abundance and distribution in HS skin specimen. The dotted line outlines the tunnel epidermis. Boxed regions are magnified on the right. Scale bar, 2 mm. **n**, Retinol enhances migration in keratinocytes isolated from HS surface epidermis. Top, schematic of experimental design. Cells were treated with vehicle (ethanol) or 10 μM retinol at the time of scratch. Bottom, Quantification of wound closure 24 hours after scratch (*n* = 4 biological replicates, 3 technical replicates per donor). Each point is the mean percentage wound closure per donor. Bars represent standard deviation. P-value analyzed with two-sided paired t-test. RA, retinoic acid; CYP26, Cytochrome P450 family 26; CRABP2, Cellular Retinoic Acid-Binding Protein 2; RAR, Retinoic Acid Receptor; RXR, Retinoid X Receptor; RARE, retinoic acid response element; UMAP, Uniform Manifold Approximation Projection; KC, keratinocyte; HF, hair follicle; AG, apocrine gland; SG, sebaceous gland; ds, dermal sheath; dp, dermal papilla; immune, immune-associated keratinocytes; fibroblast, fibroblast-associated keratinocytes.

This alteration of paracrine to autocrine RA signaling during disease progression with the loss of degradation programs establishes HS tunnels as independent reservoirs of a potent morphogen at the advanced disease stage (**Extended Data Fig. 20-23**).

To confirm localization of ALDH1A3 and RXR, signature markers of RA producers and responders respectively, we performed multiplexed immunofluorescence (IF) on prospectively collected tissue mirroring the multistage cohort (**Fig. 3g**, **Extended Data Fig. 24-27**). In early HS, ALDH1A3 localized to appendages, including AGs, sebaceous ducts, HF inner root sheath (IRS), but also dermal papilla (DP) and dermal sheath (DS) cells (**Fig. 3gi**), before becoming enriched along the epithelialized tendrils (**Fig. 3gii**, mild HS) and tunnels (**Fig. 3giii**, Advanced HS). In contrast, ALDH1A3 expression in control skin was restricted to the AGs (**Extended Data Fig. 24, 26, 27**). Nuclear RXR expression persisted in sebaceous glands (SGs) and emerged across the tunnel epidermis **(Fig. 3giv-gvi).** By quantifying spatial gene gradients from the tunnel lumen, we also verified that *ALDH1A3* transcripts were highest in keratinocytes along the inner wall of the tunnel and declined outwards towards the stroma, with an opposing trend to *RXRA* and the cytosol-to-nuclear RA trafficker *CRABP2* (**Fig. 3h**). Fibroblasts also formed a stromal RA gradient through ALDH1A1, with transcripts increasing with distance from dilated HFs (**Extended Data Fig. 7a**, **Extended Data Fig. 19b**, **Extended Data Fig. 21b**). Using NicheNet to infer spatially informed signaling programs, we identified the major candidate regulators of *ALDH1A3* (BMP2, IL36B/G, PDGF, and TGFB2) and *CRABP2* (IL24, IGF1, FGF7)

### (Extended Data Fig 9b)

Within tunnel keratinocytes, the inflamed population was the major RA responder, whereas differentiated keratinocytes were the principal RA producers, supporting intraepithelial RA signaling within the tunnel epidermis (**Fig. 3i**). While the multi-stage cohort retained a spatially ordered RA hierarchy, advanced HS was characterized by a loss of this organization and enrichment of the most robust RA signaling programs within inflammatory, remodeling, and invasive keratinocyte populations (Fig. 3j). ALDH1A3⁺ keratinocytes preceded the K17⁺ migratory front of advanced tunnels (**Fig. 3k**), with *ALDH1A3*^hi^ cells enriched for invasive, migratory, and anti-apoptotic programs (**Extended Data Fig. 18e-g**). Top upstream regulators of ALDH1A3^hi^ keratinocytes were isotretinoin, TNFa, IL-17, STAT1/3, HIF1A, and IL1B, supporting a model in which RA signaling primes tunnel invasion and associated inflammation (**Fig. 3l**).

The identification of HIF1A was striking because, in conjunction with SOX9, it can prolong developmental regenerative responses in three-dimensional epithelial models^51^ (**Extended Data Fig. 16b**). Thus, it appears that sustained lineage plasticity in the hypoxic tunnel environment provides mechanistic context for HS GWAS and localization of ALDH1A3^hi^ keratinocytes along the tunnel lumen. Lastly, unbiased MALDI-MSI of prospectively collected multistage HS tissue confirmed RA levels in HF, along the inner wall of tunnel epidermis, and AGs, but not surface epidermis (**Fig. 3m**). To functionally validate the migratory response toward RA in HS, we treated primary HS keratinocytes with retinol and confirmed accelerated migration after wounding (**Fig. 3n**). In contrast to HS keratinocytes, retinol did not enhance migration of healthy keratinocytes (**Extended Data Fig. 18h**), suggesting that the HS genetic background may confer heightened RA responsiveness that promotes an invasive epithelial phenotype.

### RA-induced PITX1 couples regenerative epithelial reprogramming to HS tunnel identity and genetic risk

To identify transcriptional regulators linking RA signaling to tunnel epithelial identity, we performed TF enrichment analysis of genes selectively expressed by tunnel keratinocytes (**Fig. 4a**). The homeobox TF PITX1 emerged as a lead candidate, being consistently enriched across both ST cohorts (**Fig. 2b-d**, **Supplementary Table**) and induced by RA in human keratinocytes^19^, linking the developmental morphogen RA to acquisition of PITX1-dependent epithelial identity. Although largely absent from healthy skin keratinocytes (**Extended Data Fig. 28a**), PITX1 is a highly conserved TF, contributing to tissue patterning during development^31^, and adult oral mucosal programs where in conjunction with SOX2, promotes the rapid epithelial repair characteristic of oral epithelium^52,53^. In contrast to oral mucosa, HS tunnel keratinocytes expressed PITX1 without SOX2, suggesting acquisition of an HS-specific wound healing program (**Extended Data Fig. 29a-h**). Pathway analyses identified estrogen signaling among tunnel programs (**Fig. 2g**), which is highly relevant as estrogen can potentiate local RA availability^54^, accelerate cutaneous repair^55^ and directly regulate PITX1 expression^56^. These data raise the possibility that sex hormone signaling modulates the ALDH1A3-RA-PITX1 circuit in HS^56^, in line with sex hormones affecting HS disease activity^57–59^. Visium HD and RNAscope localized *PITX1*^+^ keratinocytes along the tunnel lumen (**Fig. 4b**, **Extended Data Fig 29h**), spatially associated with RA-producing ALDH1A3^+^ keratinocytes and distinct from *KRT4*^+^/*KRT13*^+^ keratinocytes at the stromal interface (**Fig. 4c, Extended Data Fig. 30c**). Thus, RA induction of PITX1 defines a spatially organized regenerative epithelial state within HS tunnels.

**Figure 4.**
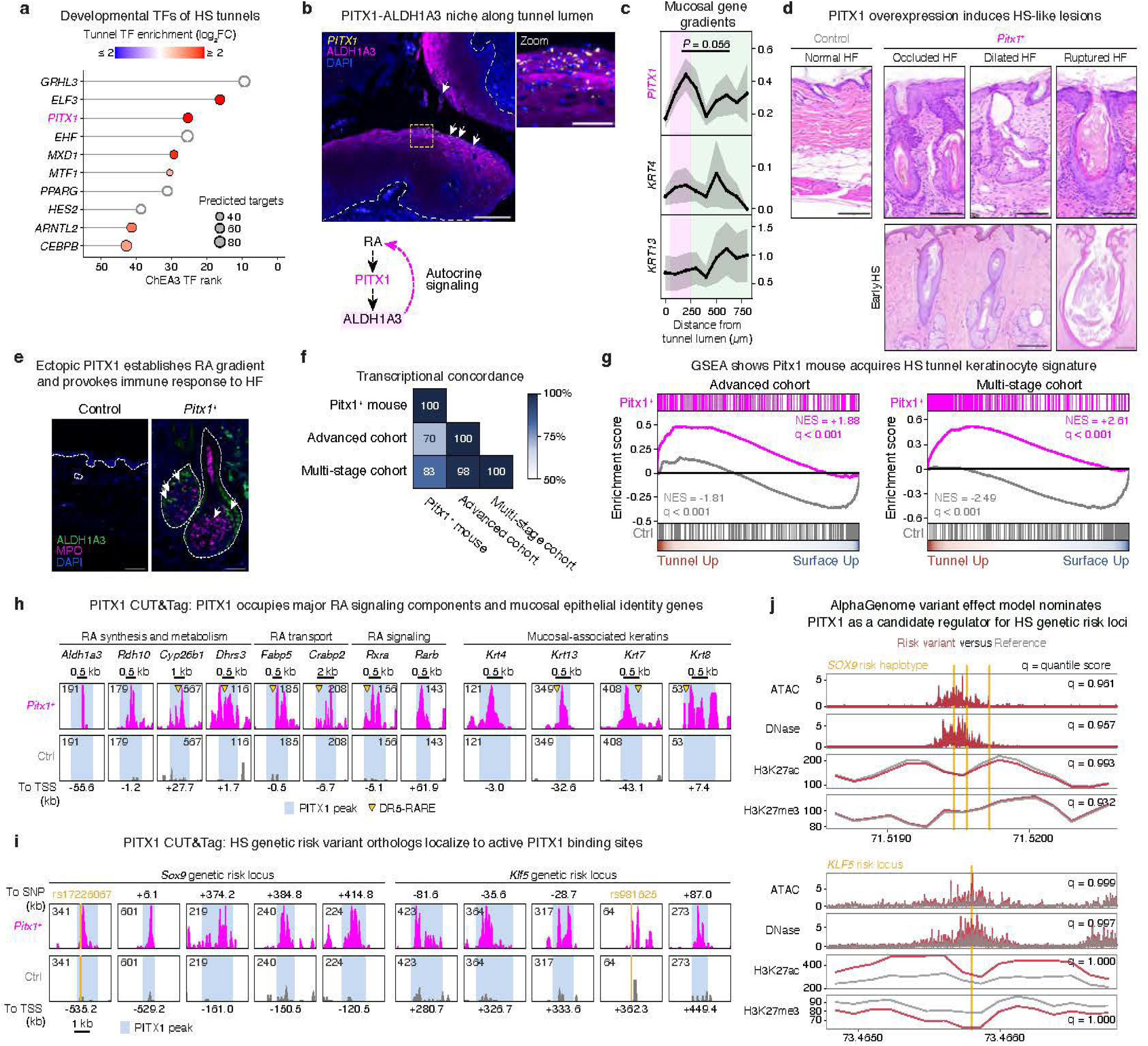
The developmental transcription factor PITX1 induces regenerative, mucosal-like reprogramming of tunnel keratinocytes. **a**, Transcription factor enrichment analysis identifies PITX1 as a lead regulator of tunnel epithelial identity. The top 300 tunnel-enriched genes, defined by *P*_adj_ < 0.05 and |log_2_fold-change| > 0.585 were used as input into ChEA3. The lollipop plot dot colors represent the enrichment of each TF among DEGs between tunnel vs surface keratinocytes in the advanced HS cohort (*n* = 4). White circles indicate no significant enrichment. **b**, Consistent with the spatial transcriptomic data, lumen-facing tunnel epidermis expresses *PITX1* and co-localizes with ALDH1A3. Representative RNAscope multiplexed with immunofluorescence. Scale bar, 200 μm. Zoom, scale bar, 50 μm. **c**, Distance-dependent expression of *PITX1*, *KRT4*, and *KRT13* across the tunnel epidermis. Black lines indicate mean SCT-normalized expression in 8 tunnels with lumen from 5 HS samples profiled by Visium ST (multi-stage HS cohort), and shaded regions indicate s.e.m. Colored regions represent the inner tunnel epidermis (purple) and outer tunnel epidermis (green). *P* values were calculated using paired pseudobulk comparisons between the inner and outer tunnel epidermis. **d**, Epidermal PITX1 overexpression in a doxycycline-inducible mouse model recapitulates an HS-like phenotype. Compared to normal histology in the control mice fed vehicle (water), Pitx1^+^ mice develop early histological changes of tunnel formation including tendrils, sebaceous gland hyperplasia, hyperkeratosis, and follicular rupture. Scale bar, 100 μm. Bottom shows a representative human HS sample with early HS histological changes synonymous to mouse histology. Scale bar, 500 μm. **e**, Immunofluorescence shows Pitx1^+^ mice exhibit MPO^+^ neutrophil infiltration of ALDH1A3^+^ dilated hair follicles. Scale bar, 100 μm. Zoom scale bar, 25 μm. **f**, Transcriptional concordance between Pitx1^+^ vs control mouse keratinocytes (scRNA-seq), tunnel vs surface keratinocytes (advanced cohort, Visium HD), and tunnel vs surface keratinocytes (multi-stage cohort, Visium). **g**, Gene set enrichment analysis (GSEA) of Pitx1+ mouse keratinocyte-associated (top, pink) or control-associated (bottom, grey) genes along the continuum of genes differentially expressed in surface and tunnel keratinocytes from the advanced cohort (left, Visium HD) and multi-stage cohort (right, Visium). **h**, PITX1 occupies genes involved in the RA pathway and mucosal epithelial identity formation. Shaded regions indicate PITX1 peaks. Arrows indicate DR5-RARE, Direct Repeat 5 Retinoic Acid Response Element (*n* = 3 mice per genotype). **i**, PITX1 CUT&Tag signal over *KLF5* and *SOX9*-associated HS genetic risk variant orthologs in Pitx1+ mouse epidermis (*n* = 3 mice per genotype). **j**, AlphaGenome variant effect prediction of HS genetic risk loci in human keratinocytes^12–14^. The genome tracks exhibit dysregulation of enhancer sites capable of being bound by PITX1, as established by panel **i**, and demonstrate differences between the HS genetic risk variants and reference sequences. Note that a quantile-score threshold of 1.0 is equivalent to a predicted effect superior to 99% of common human variants.

To test whether PITX1 is sufficient to induce this state, we evaluated previously established mice with doxycycline-inducible epidermal *Pitx1* overexpression^52^ (**Extended Data Fig. 30a**). PITX1 reproduced key features of early HS, including epidermal hyperplasia, follicular occlusion, dilation, and rupture (**Fig. 4d, Extended Data Fig. 30b-e**), and recreated the HS-like RA gradient, with ALDH1A3 concentrated along the inner lumen of dilated HFs (**Fig. 4e**)^20,21,60^. In addition, *Pitx1* elicited a potent neutrophil influx to the HF and cystic tubular structures (**Fig. 4e**), consistent with early HS. *Pitx1*-expressing keratinocytes also mimicked cytokine signatures of early HS, including induction of amphiregulin, TNF-α, CCL/C10, and CXCL2^60,61^ (**Extended Data Fig. 30g**). Strikingly, Pitx1-overexpressing epidermis reproduced 70-83% of the concordant transcriptional differences between tunnel and surface keratinocytes across both ST cohorts (**Fig. 4f**), with GSEA independently confirming enrichment of human tunnel epithelial signatures (**Fig. 4g**). These findings establish that PITX1 can evoke a major component of the tunnel epithelial program.

Next, we profiled the genomic binding targets of PITX1 with CUT&Tag (Cleavage Under Targets and Tagmentation) sequencing, revealing enrichment of PITX1 binding sites at RA response elements (RAREs) of genes controlling RA signaling and mucosal epithelial identity including *KRT4*, *KRT13*, *KRT7*, and *KRT8* (**Fig. 4h**). Critically, PITX1 also occupied regulatory elements of SOX9 and KLF5 corresponding to loci implicated by HS GWAS (**Fig. 4i**). AlphaGenome modeling^62^ in human keratinocytes further predicted that HS risk variants^12–14,63^ remodel histone states at the enhancer region adjacent to SOX9 and KLF5, potentially altering PITX1 accessibility (**Fig. 4j**). Together, these data position RA-induced PITX1 as a central regulator linking regenerative epithelial plasticity to mucosal tunnel identity, the SOX9/KLF5 circuit, and HS genetic susceptibility.

### Isotretinoin exposure is associated with surgery, and ALDH inhibition restrains keratinocyte migration

Isotretinoin, a systemic retinoid used in HS despite variable efficacy^64–67^, provided an opportunity to examine the clinical relevance of RA-associated tunnel reprogramming (**Fig. 2h**). Although recent guidelines caution against its use in HS, isotretinoin is not contraindicated^68^. Projected module scores of the keratinocyte response to isotretinoin, revealed significantly greater isotretinoin-response signatures in tunnel than surface epidermis (**Extended Data Fig. 28b**).

We next examined the association between systemic isotretinoin exposure and adverse HS outcomes in a propensity-score matched TriNetX cohort of patients with HS (*n* = 3,647 treated with systemic isotretinoin versus 3,744 with no systemic isotretinoin) (**Fig. 5a-c**, **Extended Data Fig. 31a,b**). The isotretinoin group had a shorter time to HS-related surgery (HR 2.30, 95% CI 1.792-2.946; log-rank *P* < 0.0001; **Fig. 5b**), and a greater overall frequency of surgery (**Fig. 5c**). Together, ST data and clinical observations link heightened retinoid responsiveness in tunnel keratinocytes with adverse disease trajectories in HS.

**Figure 5.**
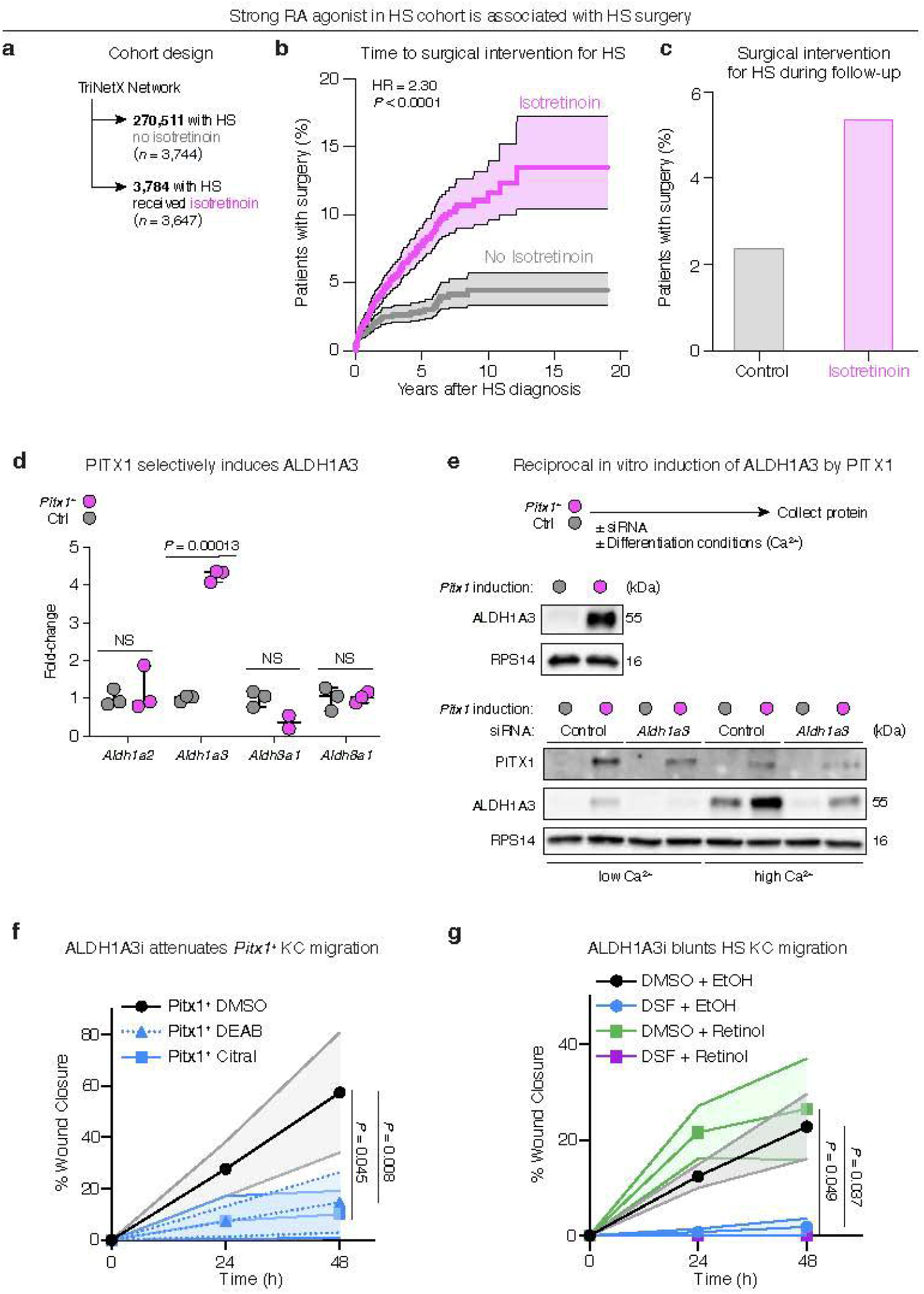
Therapeutic targeting of the ALDH1A3-RA-PITX1 circuit in HS keratinocytes. **a**, An HS cohort was designed consisting of patients with HS exposed to isotretinoin after diagnosis and propensity-score matched controls. Propensity score matching accounted for major confounding variables including current age, age at index, gender, race, acne, polycystic ovary syndrome, metabolic syndrome, body mass index, nicotine dependence, spironolactone use, and surgical complexity. The baseline characteristics between case and control cohorts were comparable and available in **Extended Data. b**, The isotretinoin cohort had a significantly shorter time to HS-related surgical intervention, suggesting more aggressive HS disease progression. Note that propensity score matching balanced surgical complexity between cohorts, making the observed difference unlikely to be due to earlier surgical eligibility. **c**, The proportion of each cohort with surgical intervention over 20 years after diagnosis. **d**, Pitx1 induces Aldh1a3, but not other Aldh isoforms. qPCR analysis of *Pitx1*^+^ primary mouse keratinocytes. *n* = ≥3 biological replicates. **e**, PITX1 and ALDH1A3 form an autoregulatory circuit. Top, representative immunoblot demonstrates that PITX1 induces ALDH1A3 protein expression in Pitx1^+^ primary mouse keratinocytes. Bottom, representative immunoblot shows that *Aldh1a3* siRNA knockdown reduces PITX1 expression under undifferentiated (low Ca^2+^) and differentiated conditions (high Ca^2+^). Differentiated conditions increase ALDH1A3 expression irrespective of *Pitx1* induction. Furthermore, Pitx1 induction partially restores ALDH1A3 expression in *Aldh1a3* siRNA-expressing keratinocytes. **f,** Pharmacological ALDH inhibition reduces scratch closure in *Pitx1*^+^ primary mouse keratinocytes. Quantification of wound closure over time after scratch. *n* = 4 biological replicates, 3 technical replicates per donor. Each point is the mean percentage wound closure at the corresponding time point. The shaded area represents standard deviation. P-values analyzed with repeated measures two-way ANOVA with Holm-Sidak’s multiple comparisons test. **g, Disulfiram inhibits HS surface keratinocyte migration** in the presence and absence of retinol. Cells were treated with vehicles (ethanol and/or DMSO) or treatment (10 μM retinol and/or 10 μM disulfiram). Quantification of wound closure over time after scratch; *n* = 3 biological replicates and 3 technical replicates per donor. Each point is the mean percentage wound closure at the corresponding time point. The shaded area represents standard deviation. P-values analyzed with repeated measures two-way ANOVA with Holm-Sidak’s multiple comparisons test.

We next tested whether targeting the ALDH1A3-RA-PITX1 circuit could reverse tunnel keratinocyte phenotype. In doxycycline-inducible *Pitx1* murine keratinocytes, PITX1 selectively induced ALDH1A3 at both RNA and protein levels (**Fig. 5d,e**), whereas *Aldh1a3* knockdown reduced PITX1 protein levels, supporting an autocrine ALDH1A3-RA-PITX1 regulatory circuit (**Fig. 5e**). Keratinocyte differentiation further increased ALDH1A3 expression, aligning with our ST data identifying differentiated tunnel keratinocytes, particularly those lining the tunnel lumen, as a major source of *ALDH1A3* (**Fig. 3e**). Pharmacological inhibition of ALDH activity with either DEAB or ALDH1A-family inhibitor citral markedly attenuated the PITX1-driven keratinocyte migration (**Fig. 5f**). We next translated these findings from the murine system to human HS. In patient-derived HS keratinocytes, disulfiram, a clinically available ALDH inhibitor^69^, suppressed migration even under retinol-supplemented conditions (**Fig. 5g**), indicating that ALDH inhibition counteracts the invasive phenotype despite increased substrate availability for RA synthesis.

## DISCUSSION

Regeneration of complex tubular organs remains challenging because repair requires a much more elaborate process than epithelial proliferation. Accordingly, lineage plasticity must be coordinated with polarity, stromal interactions, and spatial organization to reconstruct three-dimensional architecture. HS tunnels provide a rare human example in which adult cells undergo de novo tubular morphogenesis in situ within an inflammatory environment. Rather than passive cavities produced by tissue destruction, HS tunnels form branching epithelialized structures that invade the dermis, engage specialized stroma, and acquire features of multiple cutaneous appendages. HS therefore reveals a latent morphogenetic capacity of adult human epithelium, deployed without the positional information required to restore physiological skin architecture.

Intertriginous skin may be uniquely predisposed to this plasticity because it juxtaposes three epithelial progenitor niches, the HF, sebaceous gland and apocrine gland. The HF progenitors provide a wound-responsive SOX9-associated program, sebaceous progenitors contribute self-renewal and lipid/barrier functions, and the apocrine unit provides a regionally restricted tubular and secretory identity^70,71^. Our spatial data suggest that HS exploits the combined regenerative potential of these normally compartmentalized niches, recombining their identities within a hybrid tunnel epithelial program.

At the center of this plasticity is an RA-responsive SOX9-KLF5 plasticity state coupled to PITX1. This model converges with human genetic evidence identifying HS-associated variants near SOX9 and KLF5 within enhancer regulatory elements^12–14^. Extending this genetic association mechanistically, our data demonstrate PITX1 occupancy at relevant regulatory loci in human HS, providing a link between disease-associated regulatory architecture and the transcriptional program accompanying tunnel morphogenesis. Together with prior evidence that SOX9 and KLF5 super-enhancers can enable epithelial lineage plasticity^10,72^, our findings support a model in which increased accessibility of these regulatory networks permits normally lineage-restricted epithelial programs to be redeployed during HS tunnel formation PITX1 offers an important mechanistic link between this state, mucosal identity and regeneration, it reprograms cutaneous keratinocytes toward an oral epithelial state, enhances migration and proliferation, and accelerates wound closure^52,53^. PITX1 expression is also associated with increased ALDH1A3 and activation of RA biosynthesis programs. Thus, the ALDH1A3-RA-PITX1 axis may connect epithelial lineage plasticity with acquisition and maintenance of a regenerative, mucosal-like tubular identity in HS.

This epithelial state is further instructed by the mesodermal compartment. Fibroblast-derived BMP, FGF and TGFβ signals and extracellular matrix may establish a permissive corridor for epithelial extension, while PITX1 and RA stabilize the emerging tunnel program. HS may therefore hijack reciprocal epithelial–mesenchymal interactions normally used during development and repair, redirecting them toward persistent tubular morphogenesis.

Studies in the 1970s established that retinol induces mucin-producing and glandular-like differentiation in fetal chicken skin cultures^73^. Disulfiram inhibits endogenous RA synthesis during chick limb development and perturbs RA-dependent alveolar development and regeneration^74,75^. Functional perturbation of HS keratinocyte migration supports involvement of ALDH-associated pathways and RA dependence. Together with the spatial localization of ALDH1A3 and the PITX1-associated RA program, these findings provide support for RA as a functional component of tunnel morphogenesis.

Inflammation is integrated into this regenerative program. Whereas physiological repair transiently couples inflammatory signaling, fibroblast activation and epithelial plasticity before architecture is restored, HS may uncouple these events: reparative stroma and persistent inflammatory signals accompany sustained epithelial extension and branching. This framework may help explain why control of inflammation and resolution of established epithelialized structures can represent distinct therapeutic challenges^5,25^.

Remarkably, this extensive lineage plasticity is usually nonmalignant. Tunnel epithelium combines migration and matrix remodeling with preserved epithelial organization, suggesting that morphogenetic plasticity remains constrained despite prolonged growth. The rare development of squamous-cell carcinoma in longstanding HS^76^ highlights the biological boundary exposed by the disease: how adult epithelium sustains profound lineage plasticity and invasive growth while preserving tissue control remains to be determined.

Together, our findings redefine HS as a disorder of regeneration in which the extraordinary plasticity of human skin is redirected toward construction of a persistent epithelialized tubular structure. Three epithelial progenitor niches converge on a SOX9–KLF5 plastic state, while PITX1 and ALDH1A3–RA couple this permissive state to mucosal-like epithelial identity, morphogenesis and repair. HS therefore provides an unexpected human model for understanding how lineage restrictions are rewired to generate tubular architecture while preserving sufficient epithelial control to prevent transformation. These principles may ultimately inform regeneration of other complex tubular organs.

## METHODS

### Human skin samples

Skin was obtained from consenting patients undergoing HS excisional or elective surgery at the University of Miami (ethics protocol 20200187) and Ludwig Maximilian University of Munich (LMU Munich, Germany; ethics protocol 20-1058). Clinical metadata are provided in **Supplementary Table**.

### Spatial transcriptomics and data analysis

For the multi-stage HS cohort, samples from 16 individuals with Hurley stage I-III HS undergoing routine diagnostic or therapeutic procedures at LMU Munich were sequenced on Visium. FFPE sections (5 μm) were processed using the 10x Genomics Visium FFPE protocol, per the manufacturer’s instructions. Libraries were sequenced on an Illumina NovaSeq X Plus platform. ST data was processed with Space Ranger v2.1.0 (human transcriptome probe set, 17,943 genes; GRCh38-2020-A). A dermatopathologist annotated spots using matched H&E images. Data were analyzed in R using Seurat v5. Sections were normalized separately with SCTransform and merged, followed by principal component analysis and Harmony integration by section. A shared nearest-neighbor graph identified four broad niches, keratinocyte, stromal, immune, and glandular. Each niche was reanalyzed separately with SCTransform v2 normalization, principal component analysis, and Harmony integration. Spots from sections contributing too few spots to a niche to fit a normalization model were assigned to sub-niches by label transfer from the clustered spots. Marker-based annotation and manual merging yielded 25 sub-niches. Positive cluster markers were identified with the Seurat FindAllMarkers function (Wilcoxon rank-sum test). For the advanced HS cohort, samples from four individuals with Hurley stage II or III HS undergoing CO2 laser excision or deroofing for management of biologic refractory tunnels at the Resnik Skin Institute (Aventura, FL) were sequenced on Visium HD. Slides were analyzed per the Visium HD protocol (CG000684). Libraries were constructed (CG000685), assessed using an Agilent 5200 Fragment Analyzer System (Cat. # DNF-474-FR) and then quantified using the Qubit dsDNA High Sensitivity Assay (Thermo Fisher). For sequencing, the libraries were denatured according to Illumina’s standard guidelines and loaded at 110 pM (Illumina NovaSeq X). Sequencing data were demultiplexed into FASTQ files using Illumina BCL Convert and aligned to the reference genome and transcriptome using 10x Genomics Space Ranger. GO analysis was tested with clusterProfiler, using all tested genes as background. Pseudotime was inferred with Monocle 3 on the keratinocyte UMAP, rooted at basal keratinocytes or HF (stratified down sampling to 60,000 bins). The association of selected genes with the trajectory was quantified as Moran’s I. TF activity was scored per bin with AUCell, using CollecTRI regulons with at least 10 targets. Dependence on pseudotime was measured as R^2^ of a LOESS fit. Spatially informed intercellular communication networks were assessed with CellChat^77^ and NicheNet^78^. Differential expression of tunnel and surface epidermis was computed using paired pseudobulk DESeq2^79^. For the multi-stage HS cohort, a dermatopathologist annotated surface epidermis (upper and basal epidermis) and tunnel epidermis. For the advanced HS cohort, surface and tunnel keratinocyte clusters were identified by projecting unsupervised transcriptional clusters onto histology. The raw counts were summed per section and group, from six multi-stage cohort sections with surface and tunnel (at least 20 spots per compartment). The four advanced cohort sections were also analyzed separately with identical parameters. DESeq2 was fitted with section and group as covariates. Genes with a Benjamini–Hochberg *P*_adj_ < 0.05 and |log_2_fold-change| > 0.585 were considered significant. Gene Ontology biological process enrichment was performed separately for genes higher in each group using clusterProfiler, with all tested genes as the background.

### Module scores

RA states were scored with Seurat AddModuleScore for RA production (*ALDH1A1/2/3*, *RDH10*, *DHRS9*, *LRAT*), RA response (*RARRES1*, *CRABP2*, *DHRS3*, *RXRA*, *RARA*), and RA degradation (*CYP26A1, CYP26B1,* and *CYP26C1*). Scores were smoothed spatially within each section (Visium: each spot and its six nearest neighbors); Visium HD: neighboring bins within 16 μm). Isotretinoin response signatures were computed from isotretinoin-treated primary human keratinocytes (GSE346149)^19^. For induced genes, the top 50 genes induced by isotretinoin were selected of which 7 related to inflammation were excluded (*LCN2, KLK5, KLK7, HBEGF, SERPINB1, F3, CYP1B1*).

### Spatial gene gradients

Using the histological annotation, spatial gradients were evaluated in tunnels containing a lumen^80^. Tunnels were defined as groups of adjacent sinus-wall and lumen spots (spots within 1.5 spot spacings, about 150 μm, of each other); those with at least one lumen spot and at least five spots were kept, giving eight tunnels from five patients. For each spot, the distance to the nearest lumen spot was calculated. SCT-corrected expression of *ALDH1A3*, *RXRA*, *CRABP2*, *PITX1*, *KRT16*, *KRT13*, and *KRT4* was averaged in 100 μm distance bins, then across tunnels within each section, and curves show the mean ± SEM across sections. For statistics, spots were grouped into lumen (0 μm), inner wall (50-250 μm), and outer wall (≥250 μm); raw counts were summed per section and zone and compared between zones for each gene by paired t-tests across the five sections.

### Histology and immunostaining

Formalin-fixed paraffin-embedded (FFPE) tissues were sectioned at 5-6 μm, deparaffinized in xylene (EMD Millipore), and rehydrated with a gradient ethanol series. Heat-induced epitope retrieval (HIER) was performed by incubating slides in citrate buffer at 95°C for 30 min, followed by cooling for 20 min in an ice bath. Slides were blocked with image enhancer for 30 min and then 10 min with Background Punisher. For human tissue, primary antibodies were diluted in 1% normal goat serum (Sigma-Aldrich) in TBST (Tris-buffered saline with 0.05% Tween20), then applied on tissue sections overnight at 4°C in a humidified chamber. For mouse tissue, primary antibodies were diluted in 2% BSA TBST. Following overnight incubation, sections were incubated with species-specific fluorophore-conjugated secondary antibodies (Alexa Fluor 488, 594, or 647) for 1 h at RT. Nuclei were stained and slides were mounted with DAPI mounting medium. All sections (human and mouse) were imaged using the Olympus DP74 or Leica Stellaris 8. All antibodies used, including vendor, catalog number, and dilution, are listed in Supplemental Table 3.

### RNAscope

Spatial imaging of *PITX1* RNA molecules was performed in FFPE HS and healthy skin sections (6 μm) using the RNAscope Multiplex Fluorescent v2 Assay (Advanced Cell Diagnostics, ACD). For RNA and protein co-detection, the protease-free sample pretreatment workflow was used. Slides were baked in a HybEZ II Oven for 1 h at 60°C, deparaffinized in xylene (2 × 5 min, RT), rehydrated in 100% ethanol (2 min, 2 min, 30 min, RT) followed by water for 5 min at RT. A hydrophobic barrier was drawn around each tissue section, and hydrogen peroxide was applied for 10 min at RT, followed by two washes in water (2 min each). Target retrieval was performed in citric acid buffer for 30 min at 95℃, followed by cooling to RT. Sections were incubated with Manual Pretreat Pro reagent for 30 min at 40°C. Slides were then washed in water for (2 × 5 min, RT), and once in 1× Wash Buffer (ACD) for 5 min at RT. All tissue sections were hybridized with the C1-PITX1 probe (ACD, cat. no. 562741) and the C3-scramble probe (ACD, cat. no. 884021-C3) for 2 h at 40°C. Slides were washed in 1× Wash Buffer (2 × 2 min, RT), followed by three sequential amplification steps performed according to the manufacturer’s protocol. Probe signals were developed using the Opal 650 fluorophore (1:3000) through the channel corresponding to the target or scramble probe. After the completion of the RNAscope assay, immunofluorescent staining was performed with minor modifications to the standard protocol.

Slides were blocked in 5% goat serum in TBS-0.1% bovine serum albumin (BSA) for 30 min at RT. Primary antibodies were diluted in TBS-0.1% BSA and incubated for 1 h at RT. Secondary antibody was diluted in TBS-0.1% BSA and incubated for 30 mins at RT. Slides were stored at 4°C until imaging.

### MALDI-MSI

In situ imaging and quantification of RA in HS skin were performed by MALDI-MSI at Creative Proteomics. Flash-frozen HS skin tissue was sectioned (10 μm) and mounted onto indium tin oxide (ITO) slides (Delta Technologies). On-tissue chemical derivatization was performed using an HTX TM-Sprayer and a solution of 3 mM TMPA, 1.5 mM O-(7-Aza-1H-benzotriazol-1-yl)-N,N,N’,N’-tetramethyluronium hexafluorophosphate, and 1.5 mM 1-Hydroxybenzotriazole monohydrate in 90:10 ACN/H2O. Tissue was then coated with matrix using an HTX subliMATE sublimation device with 20 mg of Cyano-4-hydroxycinnamic acid (CHCA) placed on the metal wafer. After cooling to −55°C, the chamber was evacuated to 12 mTorr and the wafer was heated to 200°C for 5 min. After matrix deposition, tissues were imaged on a Bruker timsTOF flex MALDI II mass spectrometer. Slides were calibrated using red phosphorus and data were acquired in positive-ion mode over a mass range of m/z 100-1000 at 20 μm resolution. MALDI analysis regions were selected in FlexImaging to cover the entire skin section. Raw MALDI-MSI data were processed using SCiLS Lab (Bruker). Features were identified using T-ReX2 peak picking, matrix-related peaks were excluded, and candidate metabolites were annotated by accurate-mass matching against Metabolomics Workbench. RA was identified based on the accurate mass of the TMPA-derivatized analyte and used for subsequent spatial imaging and quantification.

### Mouse *Pitx1* overexpression model

As previously published^52^, adult TRE-*Pitx1*/*Krt5*-rtTA mice (P56-70; second telogen) were fed doxycycline (200 mg kg^-1^) or normal chow for 8 weeks to induce epithelial-specific *Pitx1* expression. This allowed for complete epidermal turnover prior to downstream experiments. Male and female mice were utilized in every experimental and control group. All experiments were approved by the NIH IACUC (protocol no. A022-01-01). After 8 weeks, mice were euthanized, photographed, and dorsal skin samples were collected. Skin was surgically removed from subcutaneous fat. Depending on downstream experiments, tissues were processed in one of three methods. For histology, tissues were fixed overnight in 4% PFA in 1X PBS and paraffin embedded. For RNA sequencing, tissues were either immediately processed for RNA extraction or stored in RNALater (Thermo-Fisher) at 4°C for up to 2 weeks or incubated overnight in 2U ml^-1^ dispase II in KMB-Gold at 4°C with gentle agitation for dermal-epidermal separation.

### Histology, microscopic, and gross lesion assessments

FFPE mouse skin was sectioned at 5 μm and stained with hematoxylin & eosin (H&E) by Histoserv (Germantown, MD). H&E images of dorsal skin sections were acquired on a VS120 Olympus slide scanner equipped with an x20 air lens. Histopathologic scoring of mouse H&E slides was performed by a trained mouse pathologist with blinding of the experimental groups. Gross mouse images were assessed for the presence or absence of a lesion by an independent examiner blinded to the experimental groups. SG hyperplasia was scored using QuPath v0.7.0^81^ by an interpreter blinded to the experimental groups. SG surface area was quantified across 2-3 mm of epidermis per stitched section, normalized to epidermis length (expressed as μm^2^ mm^-1^).

### Primary mouse keratinocyte isolation

Primary mouse keratinocytes were isolated from Pitx1 mouse skin and cultured as previously described^52^. Neonatal mice (P1-3) were euthanized and washed in povidone-iodine, 70% ethanol, and Millipore sterile water. Mouse skin was dissected and incubated overnight at 4°C in a dilution of 2 U ml^-1^ dispase II (Millipore-Sigma) in KBM Gold Keratinocyte Growth Basal Media (Lonza). Mouse skin was rinsed in PBS (Gibco) and further dissected into epidermal and dermal components. The tissue was incubated on warm 0.25% Trypsin-EDTA (Gibco) on a cell culture plate and carefully agitated for 10-15 min at RT until basal keratinocytes began to separate from the epidermis. Using an equivalent volume of trypsin inhibitor (Millipore-Sigma), the skin was further agitated to separate the keratinocytes. Keratinocytes in suspension were pooled in conical tubes over ice and filtered through 100 μm cell strainers (Fisher Scientific). Cell suspension was centrifuged at 300 *x* g for 5 min at 4°C. Cell pellets were resuspended in KBM-Gold and seeded in cell culture dishes coated with rat tail collagen I (Corning). Culture conditions were 37°C and 5% CO_2_.

### Mouse cell migration assays

Primary keratinocytes were isolated and seeded into a 24 well-plate (density, 1×10^6^ cells per well). To induce control or Pitx1^+^ conditions, cells were cultured in KBM-Gold with vehicle (PBS) or 2 µg ml^-1^ doxycycline (Sigma; #10592139). After 24 h at 37°C, cells were washed with PBS and replenished with vehicle (PBS) or doxycycline-containing KBM-Gold before scratching with a 200 µL pipette tip. For ALDH inhibitor treatment, 100 µM citral, 100 µM DEAB, or vehicle (DMSO) was added to the cell culture media. Three areas of the scratched area were marked and photographed at 0, 24, and 48 h post-scratching in the same areas at 20X (Zeiss Axio Vert.A1). The exposed area was quantified in ImageJ and the percentage of scratch area remaining open was normalized to the area at 0 h. Four independent experiments were conducted.

### Cytokine array

Primary keratinocytes were grown in 100 mm dishes per condition and grown until 70-80% confluence. Cells were washed twice in PBS and switched to serum-free media for 48 h. The conditioned media was harvested after centrifugation at 4000 x *g* for 15 min at 4°C, and filtrates were concentrated on 3000 MWCO spin filters to 0.5-1 ml volume. The resultant filtrates were subjected to mouse cytokine arrays (Raybiotech, AAM-CYT-1000-2) per the manufacturer’s instructions and imaged on the ChemiDoc XRS+ (Bio-Rad).

### siRNA knockdown and Western blot

Primary keratinocytes seeded into a 24 well-plate (density, 1×10^6^ cells per well) were transfected with either Aldh1a3 or control siRNA (10 µM), in Opti-MEM and Lipofectamine RNAiMAX, per manufacturer’s instructions. The cells were cultured in KBM-Gold for 48 h, followed by immunoblot analysis of cell lysates. Proteins were resolved on 10% gels in SDS running buffer and transferred onto PVDF membranes. Membranes were blocked in 5% fish gelatin in TBS-T (0.1% TX-100 in TBS) for 1h and then probed with anti-PITX1 (Proteintech; #108721AP) or ALDH1A3 antibodies diluted in blocking buffer overnight at 4°C. Membranes were washed in TBS-T and incubated with HRP-conjugated secondary antibodies diluted in blocking buffer for 1h at RT. Proteins were detected with Clarity ECL substrate (Bio-Rad) and imaged on the ChemiDoc XRS+. Anti-RPS14 antibody was used as loading control.

### CUT&Tag-seq and scRNA-seq

Previously published datasets from Pitx1^+^ and control mice were reanalyzed under NCBI GEO accession GSE280088)^52^. For epidermal PITX1 CUT&Tag-seq (*n* = 3 mice per genotype), reads were aligned (Bowtie2, mm10), peaks were called (SEACR), and differential PITX1 occupancy was assessed with DESeq2. Consensus PITX1 peaks were defined as SEACR stringent calls present in ≥2 of 3 replicates and not overlapping with IgG consensus peaks. For keratin genes (*Krt4*, *Krt13*, *Krt7*, *Krt8*), the strongest gained PITX1 peak was displayed for each gene. For the *Klf5* and *Sox9* genetic risk loci, the mm10 orthologs were visualized. Figures were generated in Python 3.10 with pyBigWig 0.3.26 and matplotlib 3.10.9. For whole skin scRNA-seq analyses (*n* = 8 mice per genotype), doxycycline-induced versus control keratinocyte DEGs were computed from unwounded Pitx1 mouse samples.

### AlphaGenome

For regulatory variant effect prediction of HS risk variants^13,14^, AlphaGenome (v0.8.0)^62^ was queried. Variants were specified on GRCh38. The KLF5 risk variant rs981625 (chr13:73,465,798 C>G) and SOX9 risk haplotype (rs17226067, chr17:71,519,473 A>G; rs17825774, 71,519,564 G>A; rs17825799, 71,519,720 G>A; modeled as a 248-bp multi-nucleotide variant) were analyzed. Variant effects were scored with AlphaGenome (score_variant; center-mask, DIFF_LOG2_SUM) and summarized using quantile scores for foreskin keratinocyte ATAC-seq, DNase-seq, H3K27ac, and H3K27me3 tracks.

### Human keratinocyte isolation and in vitro migration assays

Primary human keratinocytes were isolated from healthy and HS lesional skin. Skin was washed in iodine, 70% ethanol, and PBS, trimmed of subcutaneous fat, and scored into 2 mm strips. Tissue was incubated overnight at 4°C in 2.4 U ml^-1^ dispase II (Millipore-Sigma) in DMEM, followed by 2 h at 37°C. The epidermis was separated from the dermis with forceps and incubated in 0.05% trypsin-EDTA (Gibco) for 15 min at 37°C with gentle agitation every 5 min to release basal keratinocytes. Digestion was stopped with an equal volume of trypsin inhibitor (Millipore-Sigma), and the cell suspension was filtered twice through a 70 µm cell strainer and centrifuged at 1,500 rpm for 5 min at room temperature. Cell pellets were resuspended in keratinocyte serum-free medium (KSFM; Gibco) supplemented with EGF, bovine pituitary extract, and antibiotic-antimycotic, counted, and seeded onto culture flasks coated with rat tail collagen I (Corning; 50 µg ml^-1^). Cultures were maintained at 37°C and 5% CO₂. For the scratch assays 30,000 cells were seeded in 96-well plate. At 95% confluency, cells were starved with 1% KSFM for 8 h. To inhibit proliferation, cells were treated with 4ug ml^-1^ of mitomycin C for 1 h. Cells were either treated with vehicle, retinol, 10µM Disulfiram or combination left in 1% KSFM for 20 min Cells were treated with 10µM Retinol and/or 10µM Disulfiram and their corresponding vehicle controls before scratching with 96-pin wound making tool (WoundMaker, Sartorius).

### Retrospective isotretinoin cohort study

TriNetX is a database of real-world de-identified electronic health record and claims data. To evaluate the relationship between isotretinoin and HS clinical activity, cohorts of patients with HS and isotretinoin exposure after diagnosis and controls were defined. The cohorts were propensity-score matched for baseline characteristics including age, demographics, body mass index, history of nicotine dependence, polycystic ovarian syndrome, metabolic syndrome, and spironolactone exposure. The primary outcome was time to HS-related surgery. For Kaplan-Meier survival analysis, patients with outcome prior to time window were excluded.

### Statistics

Statistical analyses were performed in R (v4.6.2) or GraphPad Prism (v10.1.1). Statistical tests and numbers of technical and biological replicates are indicated in figure legends. Sample sizes were not predetermined statistically but estimated on the basis of experimental experience, prior literature, and limitations of prospective tissue collection. For imaging experiments, representative images are shown, with additional biological replicates provided in the Extended Data. Both male and female samples were included in all experiments.

## Ethics statement

This study was approved by the University of Miami (ethics protocol 20200187) and Ludwig Maximilian University of Munich (LMU Munich, Germany; ethics protocol 20-1058).

## Data availability

The transcriptomic data generated in this study will be made available on GEO. This study used publicly-available sequencing data from GEO, including Pitx1 mouse (GSE280088), isotretinoin-treated keratinocytes (GSE346149), inflammatory skin disease scRNA-seq (https://doi.org/10.64898/2026.05.15.725328), HS scRNA-seq (GSE220116), HS bulk RNA-seq (https://shiny.hfhs.org/hsomicsdb/), and esophagus/skin/oral mucosa keratinocyte scRNA-seq (https://cellxgene.cziscience.com).

## Acknowledgements

We are grateful to our patients affected by HS for their advocacy, inspiration, and feedback. We thank Dr. Ricardo Cibotti for his recognition of this work and longstanding dedication to HS. We also thank all the members of the Pastar, Tomic-Canic and Stone laboratories for constructive feedback, and Dr. Leigh Nattkamper for technical assistance.

## Author contribution statement

I.P. and M.T.-C. conceptualized the project. I.P., M.T.C., A.S.R., L.D., A.O., K.A., K.D.L., T.S., M.I.M. and L.E.F. designed the experiments. A.O. performed murine studies. A.S.R., L.D., and S.P. performed in vitro experiments. A.S.R., K.A., K.D.L., and T.S. carried out bioinformatics analyses. B.I.R., H.L.-T., L.C., G.B., S.P., and L.F. recruited patients, provided clinical care, captured clinical outcomes, and processed tissue specimens. D.M. analyzed the retrospective clinical cohort. A.S.R., L.D., A.O., K.A., K.D.L., T.S., S.P., L.F., R.R.N., T.G., N.C.B., A.P.S., R.C.S., T.C.W., W.S., L.C., H.L-T., R.S.K., M.I.M., L.E.F., M.T.-C., and I.P. contributed to methodology development and reagents. A.S.R., L.D., K.A., K.D.L., and T.S. generated visualizations. Funding was acquired by I.P., M.T.-C., H.L.-T., and L.E.F. Project administration and supervision was carried out by I.P. and M.T.-C. The original manuscript draft was written by A.S.R., L.D., I.P., and M.T.-C.

## EXTENDED DATA

**Extended Data Fig. 1. Subniche annotations the multi-stage HS cohort.** Dot plot represents marker gene expression for keratinocytes (**a**), stroma (**b**), immune (**c**), and glandular cells (**d**).

**Extended Data Fig. 2. Spatial mapping of coarse cell niches across the multi-stage HS cohort.** Each tissue section represents an individual donor labelled HS01-HS16. Deidentified demographic data is provided in Supplementary Table.

**Extended Data Fig. 3. Spatial mapping of histologic annotations across the multi-stage HS cohort.** Tissue sections were annotated by a board-certified dermatopathologist for the key histologic features of HS. The samples displayed dermis (16/16), inflammatory infiltrate (15/16), basal epidermis (13/16), upper epidermis (12/16), tunnel epidermis (9/16), tunnel lumen (5/16), subcutis (4/16), hair follicle (3/16), and abscess (1/16). Note that for transcriptomic analyses performed in Fig. 2, the surface epidermis merged basal and upper epidermis spots, whereas tunnel epidermis comprised tunnel spots (excluding tunnel lumen spots). Please refer to **Extended Data Fig. 4** for spatial maps of the surface, tunnel, and hair follicle epidermis compartments.

**Extended Data Fig. 4. Spatial mapping of surface, tunnel, and hair follicle epidermis across the multi-stage HS cohort**. The epidermal compartments comprised of surface (13/16), tunnel (9/16), and hair follicle (3/16). Note that surface epidermis merged basal and upper epidermis spots. The tunnel epidermis excludes the tunnel lumen.

**Extended Data Fig. 5. Genes differentially expressed between tunnel and surface epidermis in the multi-stage HS cohort. a**, The heatmap shows the top 50 DEGs between pathologist-annotated tunnel and surface epidermis spots, generated using the Visium platform. *n* = 6 pseudobulk samples with paired tunnel and surface epidermis. Patients with < 20 spots in both compartments were excluded. DEGs were calculated with DESeq2 (*P* < 0.05 and |log_2_FC| > 1). **b**, Spatial maps of WNT11 expression across early and late HS histology.

**Extended Data Fig. 6. Bulk RNA-seq reveals that retinoic acid pathway genes are induced in hidradenitis suppurativa.** Violin plots compare gene expression of RA pathway genes in lesional (*n* = 73), perilesional (*n* = 28), non-lesional (*n* = 30), and healthy control skin (*n* = 19). Data was obtained from HS-OmicsDB, a public database of bulk RNA-seq^82^.

**Extended Data Fig. 7. scRNA-seq analysis reveals induction of retinoic acid pathway genes in HS cell types.** Violin plots show comparison between hidradenitis suppurativa (HS) (*n*=8) and healthy control skin (*n*=11). The following genes are displayed, *ALDH1A1* (a), *ALDH1A3* (b), *ALDH1A2* (c), and *CRABP2* (d). Data was obtained from GSE220116. CPMs, counts per million. Each point represents a single donor. Mann-Whitney U test, \**P* < 0.05, \*\**P* < 0.01, \*\*\**P* < 0.001; ns, not significant. The red box denotes cell types with statistical significance. Aldehyde Dehydrogenase 1 Family Member A1, ALDH1A1; Aldehyde Dehydrogenase 1 Family Member A2, ALDH1A2; Aldehyde Dehydrogenase 1 Family Member A3, ALDH1A3; Cellular Retinoic Acid-Binding Protein 2, CRABP2.

**Extended Data Fig. 8. ALDH1A3 is uniquely upregulated in HS keratinocytes. a**, **scRNA**-seq was obtained from the Inflammatory Skin Disease Atlas^83^, an integrated dataset spanning 27 skin diseases and *n* = 441 samples. **b**, Expression of RA pathway genes in keratinocyte UMAP from multi-stage cohort (*n* = 4). **c,d**, ALDH1A3 expression by keratinocyte sub-niche (**c**) and histology (**d**) in multi-stage HS cohort. AA, alopecia areata; AD, atopic dermatitis; BP, bullous pemphigoid; CLE, cutaneous lupus erythematosus; CTCL, primary cutaneous T-cell lymphoma; dcSSc, diffuse cutaneous systemic sclerosis; EM, erythema migrans; GA, granuloma anulare; HS, hidradenitis suppurativa; LP lichen planus; LS, lichen sclerosus; PN, prurigo nodularis; PV, pemphigus vulgaris; rB-LP, reactive B cell-rich lymphoid proliferation; SLE, systemic lupus erythematosus; XG, xanthogranuloma; ALDH1A3, Aldehyde Dehydrogenase 1 Family Member A3, RA, retinoic acid.

**Extended Data Fig. 9. NicheNet analysis of retinoic acid pathway regulation in the multi-stage HS cohort. a**, NicheNet ligand activity ranking (AUPR-corrected) for the tunnel-enriched keratinocyte signature. **b**, NicheNet prior regulatory potential of the top-ranked ligands for retinoic acid pathway genes in receiver cells. Color indicates regulatory potential score from NicheNet model. **c**, RA-associated top ligands in NicheNet.

**Extended Data Fig. 10. High-resolution spatial transcriptomic profiling of the advanced HS cohort on Visium HD. a**, Schematic of ST analysis workflow and clinical specimens. **b**, UMAP of Visium HD ST data from individuals with HS. Each dot represents an 8 µm bin, colored by coarse cell type. **c**, Coarse cell-type composition per sample. **d**, Dot plot of markers for coarse cell-type annotation. **e**, Spatial maps of HS tissue sections, colored by cell-type annotations, encompassing histologic stages of tunnel formation including hair follicle (*), cyst, and tunnel. Colors correspond to coarse cell type annotations as in b. Scale bar, 1 mm. UMAP, uniform manifold approximation projection; ST, spatial transcriptomics.

**Extended Data Fig. 11. Keratinocyte and fibroblast heterogeneity in the advanced HS cohort. a**, Keratinocyte subtype composition per sample. **b**, UMAP of fibroblast subtypes in the advanced HS cohort, colored by subtype. **c**, Fibroblast subtype composition per sample. **d**, Dot plot of markers for fibroblast cell-type annotations. **e**, UMAP of immune cell subtypes in the advanced HS cohort, colored by subtype. **f**, Immune cell composition by sample, colored by immune cell type. **g**, Dot plot of markers for immune cell annotations. UMAP, uniform manifold approximation projection.

**Extended Data Fig. 12. Immune cell profiles in the advanced HS cohort.** Robust cell type decomposition was performed for CD4+ T cells (**a**), CD8+ T cells (**b**), Treg cells (**c**), B cells (**d**), mast cells (**e**), myeloid cells (**f**).

**Extended Data Fig. 13. Additional characterization of keratinocyte subpopulations in advanced HS cohort. a**, DEGs among tunnel keratinocyte and hair follicle clusters in the advanced HS cohort. Heatmap depicts top 100 DEGs. DEGs, differentially expressed genes. **b**, DEGs among keratinocyte clusters in the advanced HS cohort. Heatmap depicts top 100 DEGs. DEGs, differentially expressed genes. Bold indicates tunnel keratinocyte clusters.

**Extended Data Fig. 14. Differential gene expression between keratinocyte clusters in the advanced HS cohort.** Bold indicates tunnel keratinocyte population. Grey indicates non-significant genes.

**Extended Data Fig. 15. Keratinocyte pseudotime trajectory in the advanced HS cohort.** Heatmaps of inferred TF activity along Monocle 3 pseudotime in Visium HD keratinocyte bins in the advanced HS cohort (*n* = 4). The trajectory was rooted at the hair follicle. **a,b**, Tunnel keratinocyte trajectory. **c,d,** Global keratinocyte trajectory. Bins, split into 50 pseudotime intervals, and mean regulon activity (scored per bin with AUCell using CollecTRI TF-target regulons) were calculated per interval. Panels a and c show the top 20 TFs by R^2^. Panels b and d show the top 20 TFs by AUC. **e**, Expression of keratins along Monocle 3 pseudotime in Visium HD keratinocyte bins in advanced HS cohort (n=4). The trajectory was rooted at the hair follicle. TF, transcription factor; AUC, area under the curve.

**Extended Data Fig. 16. DEGs between tunnel and surface keratinocytes in the advanced HS cohort. a**, Heatmap of top 50 DEGs between tunnel and surface keratinocytes from Visium HD sections. Keratinocyte bins were assigned to surface (basal, spinosum, granular I, granular II, granular III) or tunnel (early differentiated tunnel, late differentiated tunnel, invasive tunnel, suprabasal tunnel, remodeling tunnel, inflammatory remodeling tunnel). Hair follicle bins were excluded. n=4 pseudobulk samples with paired tunnel and surface keratinocytes. DEGs were calculated with DESeq2 (*P* < 0.05 and |log_2_FC| > 1). **b**, Spatial maps of mesenchymal-derived signaling pathways across tunnel morphogenesis. DEGs, differentially expressed genes.

**Extended Data Fig. 17. CellChat analysis of the advanced HS cohort.** Bold indicates tunnel keratinocyte populations. **a**, The inferred RA signaling networks in HS. Advanced cohort samples (*n* = 4) were analyzed using spatially informed CellChat. Circle sizes are proportional to the number of cells in each group and edge width indicates the communication probability. **b**, Top ligand-receptor pairs among RA signaling.

**Extended Data Fig. 18. Additional characterization of retinoic acid signaling gradients in HS. a**, The top cell-cell communication pathways in the advanced HS cohort based on spatially-informed CellChat analysis. Pathways ordered by information flow in the advanced HS cohort. Spatially-informed CellChat evaluates cell-cell communication networks. **b**, Spatial maps of RA programs in advanced HS cohort samples. **c**, Tunnel keratinocytes show higher RA production and response, and lower RA degradation compared to surface keratinocytes. Per-sample module scores for RA production (left), RA response (middle), and RA degradation (right) in surface and tunnel keratinocytes. Comprehensive gene sets in Supplementary Methods. Each dot is the mean module score across all spots or bins in one sample. Grey lines connect paired regions of the same sample. Advanced HS cohort (*n*=4 donors with surface and tunnel). Bins were called surface or tunnel from their keratinocyte state (Fig. 2). **d**, Retinoic acid module scores (production, response, degradation) along the estimated epithelial differentiation trajectory (Monocle 3) in the advanced HS cohort (*n*=59,993 8-µm bins from 4 donors). Trajectory was rooted at hair follicle keratinocytes. Scores were fitted against pseudotime with a generalized additive model and scaled from 0 to 1. Line shows the mean across patients and shading indicates the standard error of the mean. dashed line indicates score of 0 (expression equivalent to control genes). **e,f** Volcano plots comparing *ALDH1A3*^high^ vs *ALDH1A3*^low^ keratinocytes from the spatial transcriptomics data in the advanced HS cohort. Tunnel ROI refers to the tunnel region of interest. Global refers to all keratinocytes. **g**, Heatmap from Ingenuity Pathway Analysis (IPA) showing diseases and functions in ALDH1A3 high vs ALDH1A3 low keratinocytes from spatial transcriptomics data of advanced stage cohort. **h**, Retinol treatment did not significantly alter cell migration of control primary human keratinocytes. Quantification of wound closure 24 hours after scratch (n=4 biological replicates, 3 technical replicates per donor). Bars represent standard deviation. P-values analyzed with two-sided paired t-test. APP, Amyloid-beta Precursor Protein; TSP, Thrombospondin; CXCL, C-X-C motif chemokine ligand; MIF, Macrophage Migration Inhibitory Factor; MK, Midkine; Cys-LT, Cysteinyl Leukotriene; PECAM, Platelet Endothelial Cell Adhesion Molecule-1.

**Extended Data Fig. 19. CellChat analysis of the multi-stage HS cohort. a**, Presence of RA signaling by CellChat in the multi-stage cohort. **b**, Top RA interactions between subniches in multi-stage cohort. **c**, Dot size is proportional to the mean signaling probability across all samples (*n* = 16). Color is proportional to the fraction of samples that are significant. **d**, Average RA signaling landscape across top subniches. Color indicates mean strength of signal.

**Extended Data Fig. 20. Retinoic acid pathway gene expression in keratinocyte clusters across the advanced HS cohort.**

**Extended Data Fig. 21. Retinoic acid pathway gene expression in fibroblast clusters in the advanced HS cohort.**

**Extended Data Fig. 22. Retinoic acid pathway gene expression in gland subtypes in the advanced HS cohort.**

**Extended Data Fig. 23. Retinoic acid pathway gene expression in immune subtypes in the advanced HS cohort.**

**Extended Data Fig. 24. Immunofluorescence of ALDH1A3, K14, DAPI of HS skin samples.**

Uncropped immunofluorescence stains, *n* = 4 related to Fig. 3gi-iii.

**Extended Data Fig. 25. Immunofluorescence of RXRα, K14, DAPI of HS skin samples.**

Uncropped immunofluorescence stains, *n* = 3 related to Fig. 3giv-vi.

**Extended Data Fig. 26. Immunofluorescence of ALDH1A3, K17, DAPI of HS skin samples.**

Uncropped immunofluorescence stains, *n* = 3 related to Fig. 3k.

**Extended Data Fig. 27. Immunofluorescence of ALDH1A3, K14, DAPI of healthy skin samples.** Uncropped immunofluorescence stains, *n* = 3.

**Extended Data Fig. 28. Validation of tunnel-associated epithelial programs and RA-responsive states. a**, Gene expression of PITX1, ALDH1A3, KRT7, and KRT8 in healthy epithelial tissues aggregated from publicly available scRNA-seq data on CZ CELLxGENE Discover^84^. Cells with low coverage (less than 500 genes expressed) were filtered out, and gene counts are normalized independently for each cell using ln(TTPM+1). **b**, spatial maps of representative surface and tunnel epidermis regions, Loupe browser, overlayed onto H&E. **c**, HS tunnel keratinocytes exhibit retinoic acid response genes. The y-axis represents an isotretinoin response module based on isotretinoin-treated NHEKs from GSE346149^19^. The module score was evaluated in surface and tunnel epidermis from the multi-stage HS cohort (*n* = 7 paired samples) on left and surface and tunnel keratinocytes from the advanced HS cohort (n=4 paired samples) on right.

**Extended Data Fig. 29. PITX1 gene expression across HS transcriptomic data. a**, bulk RNA-seq. **b**, scRNA-seq of HS (*n* = 8) and healthy control skin (*n* = 11). Data was obtained from GSE220116. CPMs, counts per million. Each point represents a single donor. Mann-Whitney U test, \**P* < 0.05, \*\**P* < 0.01, \*\*\**P* < 0.001; ns, not significant. Highlighted cell type denotes statistical significance. **c**, *PITX1* and keratin 13 (*KRT13*) gene expression in keratinocyte UMAP from multi-stage HS cohort. *KRT13* is a mucosal epithelial identity marker. **d**, *PITX1* expression in global UMAP from advanced HS cohort. **e**, *ALDH1A3* and *PITX1* expression by keratinocyte cluster in the advanced HS cohort. Bold indicates tunnel keratinocyte population**. f**, Differential expression analysis of *PITX1*/*ALDH1A3*-expressing keratinocytes. **g**, *ALDH1A3*^low^ *PITX1*^low^ keratinocytes precede *ALDH1A3*^high^ *PITX1*^high^ and *ALDH1A3*^high^ *PITX1*^low^ keratinocytes. Pseudotime analysis of keratinocytes from the advanced HS cohort. **h**, *ALDH1A3* and *PITX1* spatial maps from the advanced HS cohort.

**Extended Data Fig. 30. Additional confirmation that Pitx1 overexpression mouse resembles HS phenotype. a**, Photographs of mice. **b**, Gross examination at week 8 found that a subset of Pitx1+ mice developed persistent alopecia in dorsal and ventral skin, a phenotype that can be induced in mice and humans by a surplus of retinoic acid, or from a loss of the HF’s immune privilege^85–88^). Non-erythematous lesions developed in Pitx1+ mice (12 of 39 mice [30.77%]) but not in control mice (0 of 17 [0%] mice). Fisher’s exact test was used for comparison. Control mice had no gross abnormalities. **c**, Quantification of lesion presence by sex. Chi-squared test was used for comparison. **d**, Additional representative histology from control and dox-induced Pitx1 overexpression mice, respectively. Male and female samples are represented. Scale bar, 1 mm. **e**, The prominent features of *Pitx1* overexpression included sebaceous gland (SG) and the epidermal hyperplasia. The SG area per epidermis length was quantified. The Pitx1+ mice had significantly greater SG area than controls (median 14.91 µm² mm^-1^ [IQR 9.15-33.49] vs 2.93 µm² mm^-1^ [IQR 2.26-3.42]; *n* = 12 Pitx1^+^ mice, *n* = 9 controls; *P*<0.0001, Mann-Whitney U test). **f**, Quantification of sebaceous gland area (normalized to epidermis length) by sex. Chi-square test was used for comparison. **g**, Quantification of cytokine activity in *Pitx1*+ mouse keratinocytes relative to control (*n* = 2 pools of pups). h, Genome-wide DR5 RARE enrichment at PITX1 binding sites, detected by PITX1 CUT&Tag. H3K27ac CUT&Tag as active control.

**Extended Data Fig. 31. Additional analyses of the isotretinoin cohort. a**, The bar graph summarizes follow up time in the isotretinoin-treated cohort and the no isotretinoin cohort after the index event (HS diagnosis). **b**, Propensity score matching was performed on current age, age at index, gender, race, acne, polycystic metabolic ovarian syndrome (previously known as polycystic ovarian syndrome), metabolic syndrome, body mass index, nicotine dependence, spironolactone use, and procedural severity. Additional details are provided in the Supplementary Table.

