## Supplemental data for "Retinoic acid-mediated epithelial reprogramming drives tube morphogenesis in hidradenitis suppurativa"

### Extended Data Fig. 1

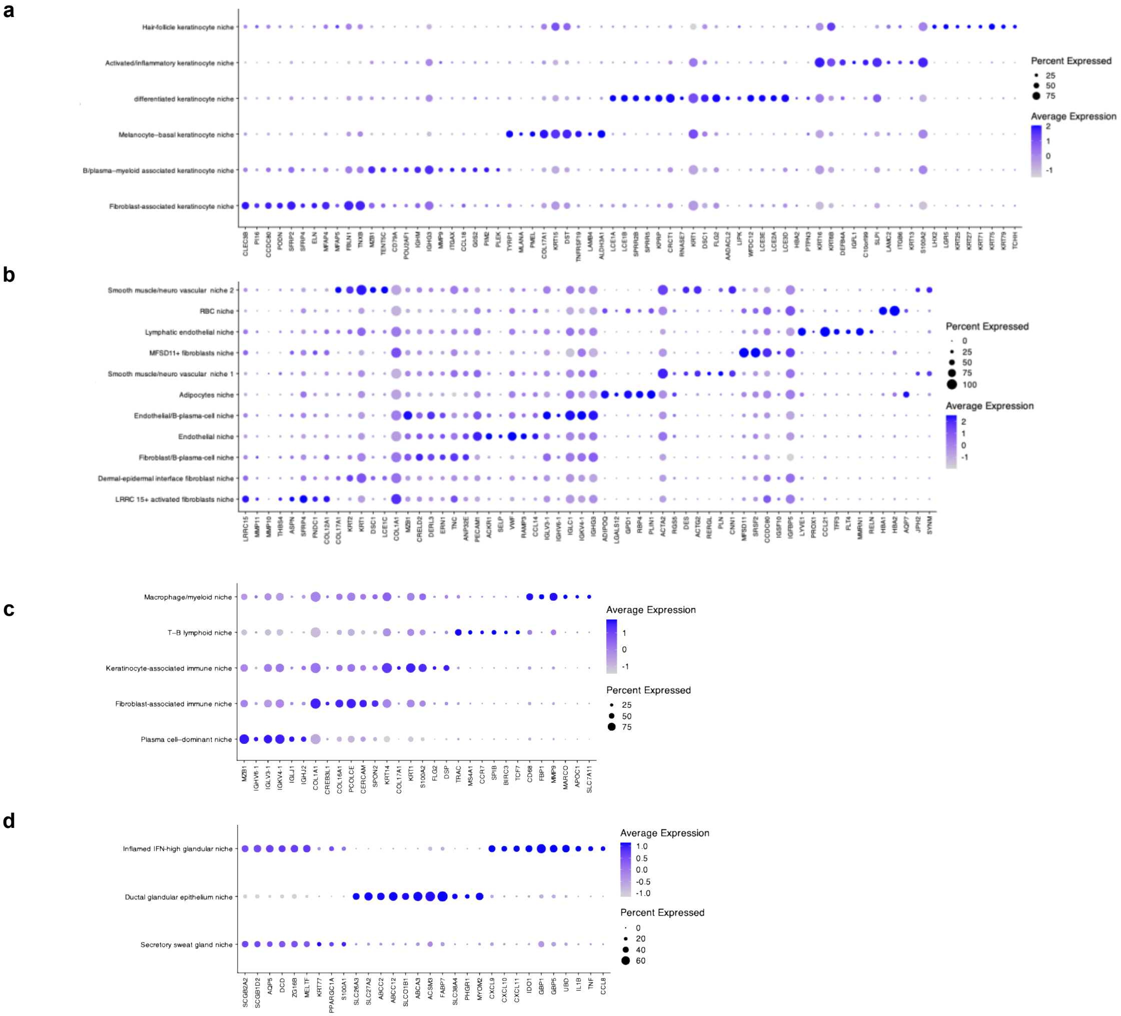

### Extended Data Fig. 2

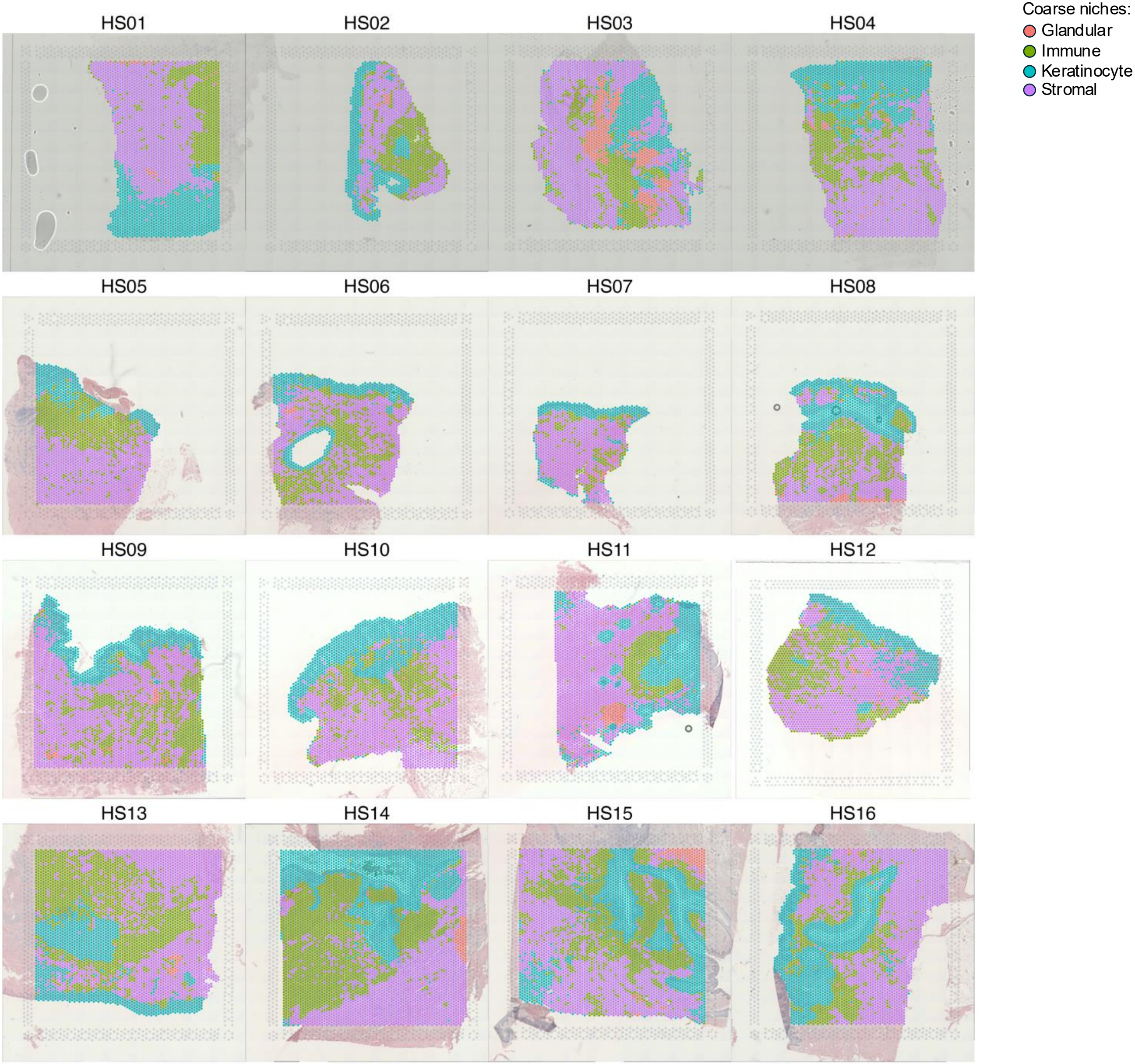

### Extended Data Fig. 3

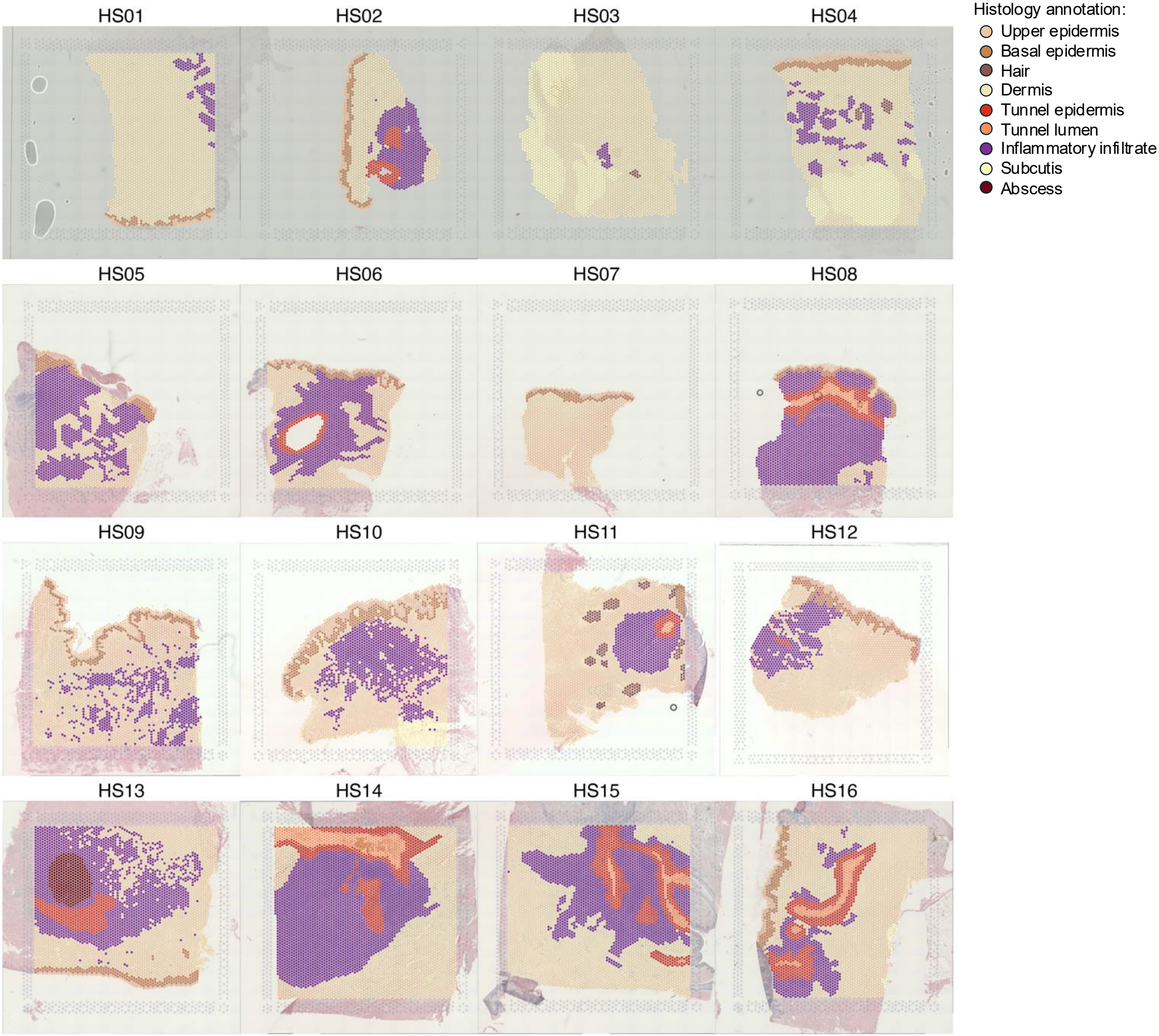

### Extended Data Fig. 4

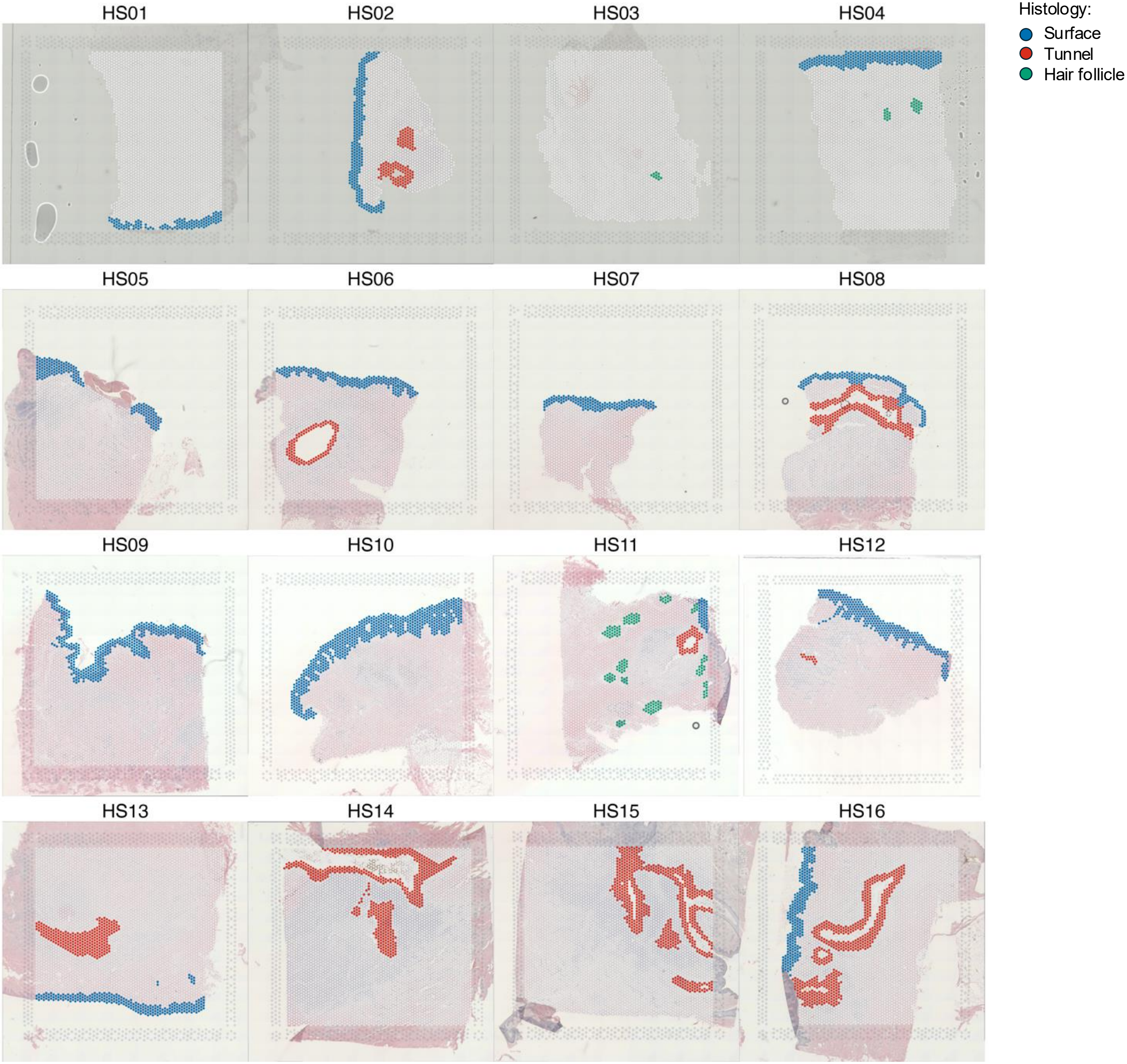

### Extended Data Fig. 5

**a** Tunnel vs surface epidermis

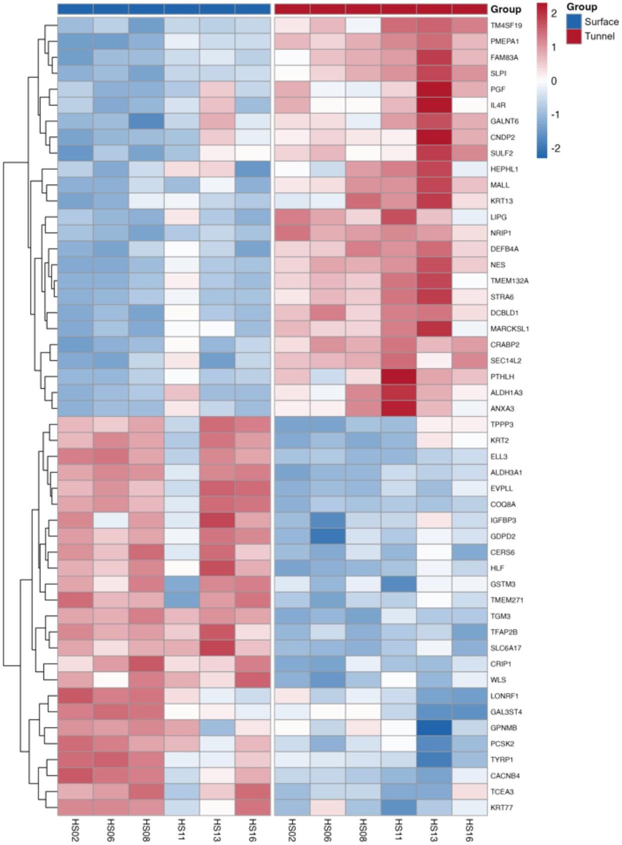



**b**

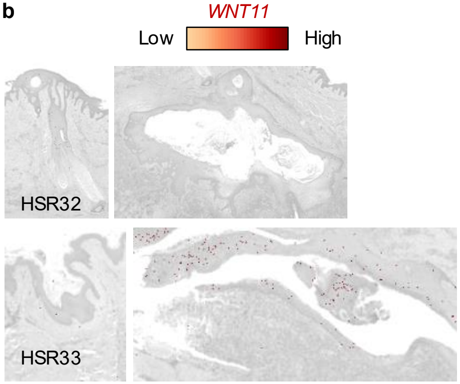

### Extended Data Fig. 6

Bulk-RNA-seq from HS-OmicsDB
Lesional Perilesional Non-lesional Control

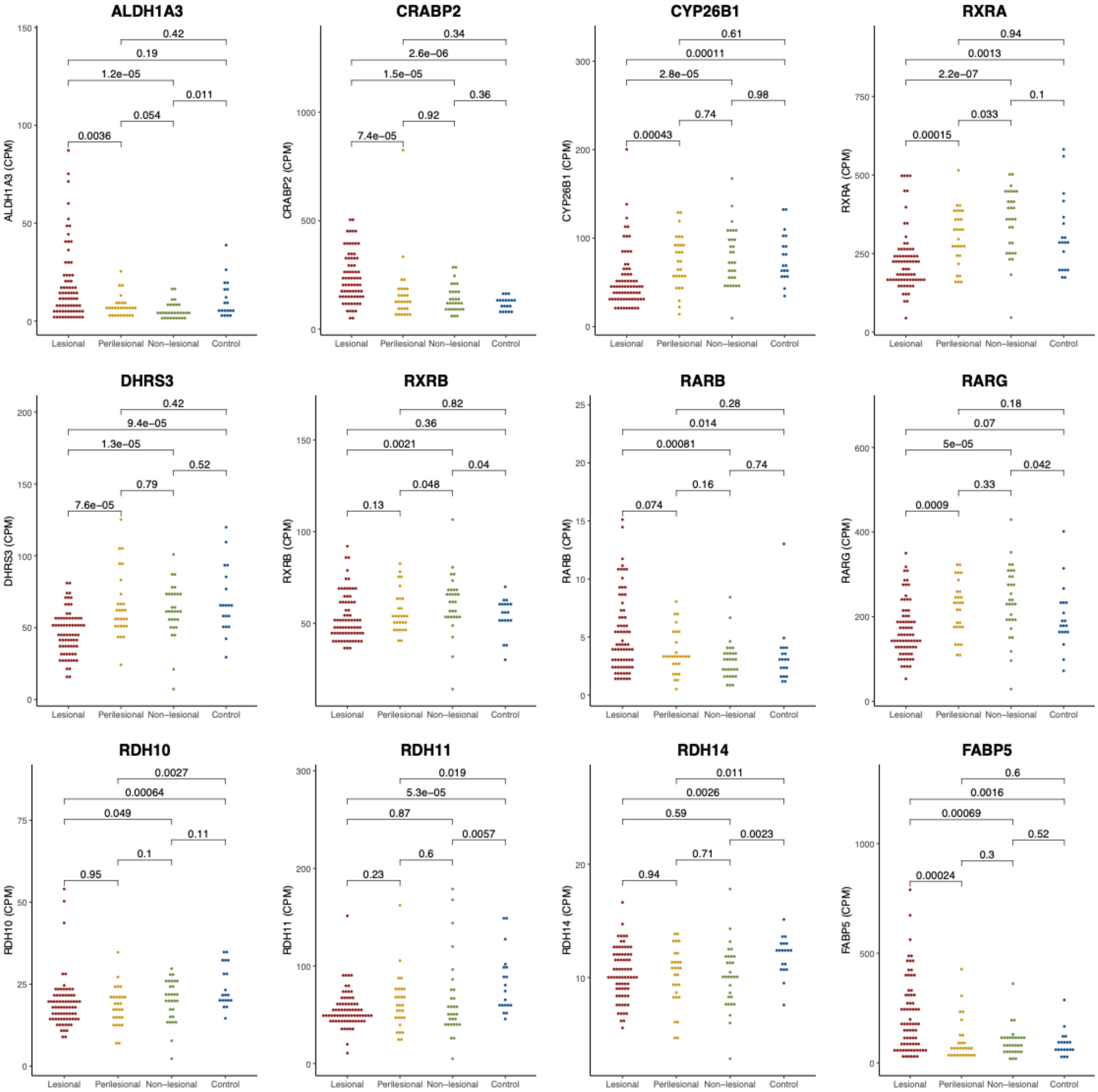

### Extended Data Fig. 7

scRNA-seq from GSE220116 HS Healthy

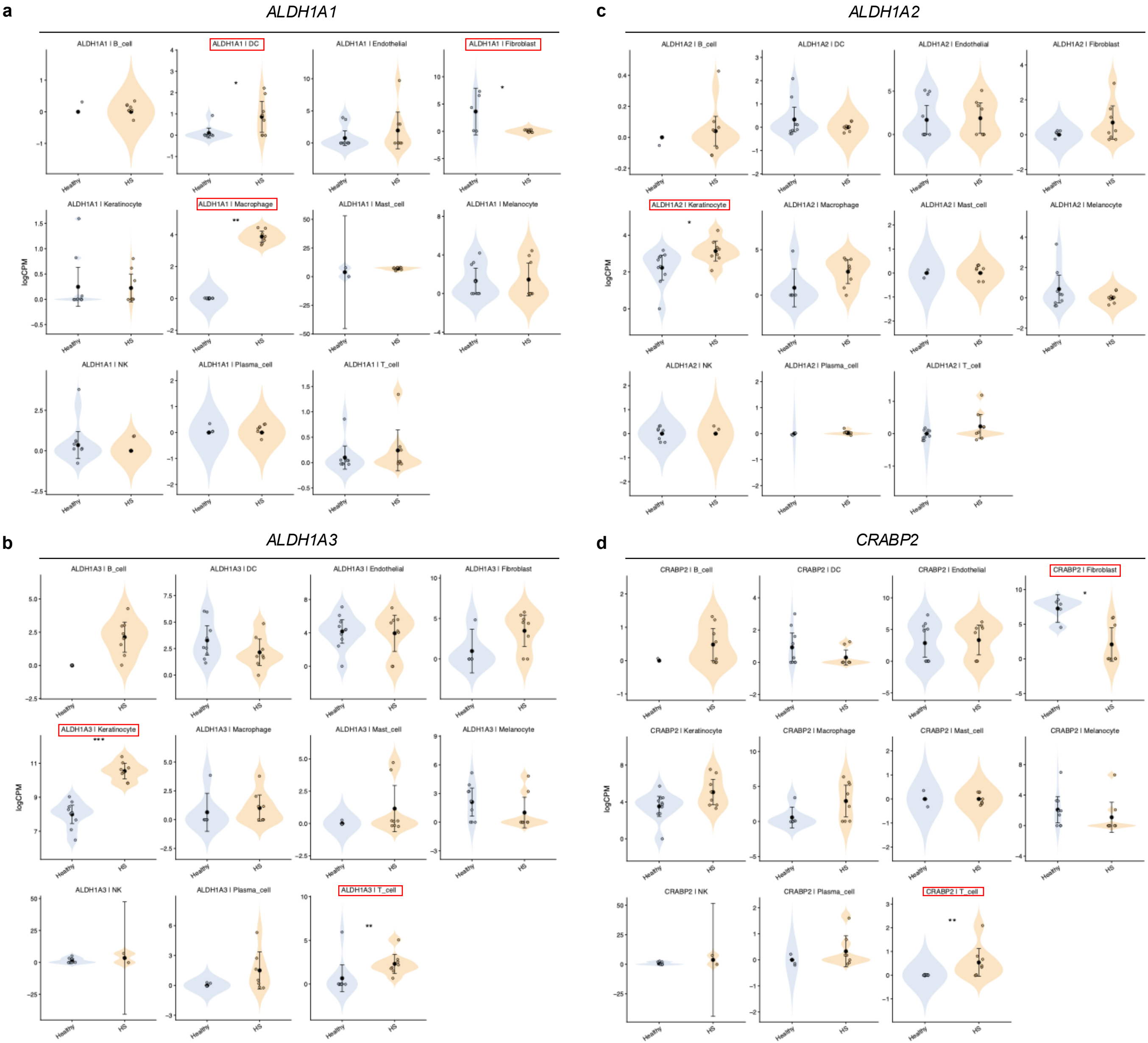

### Extended Data Fig. 8

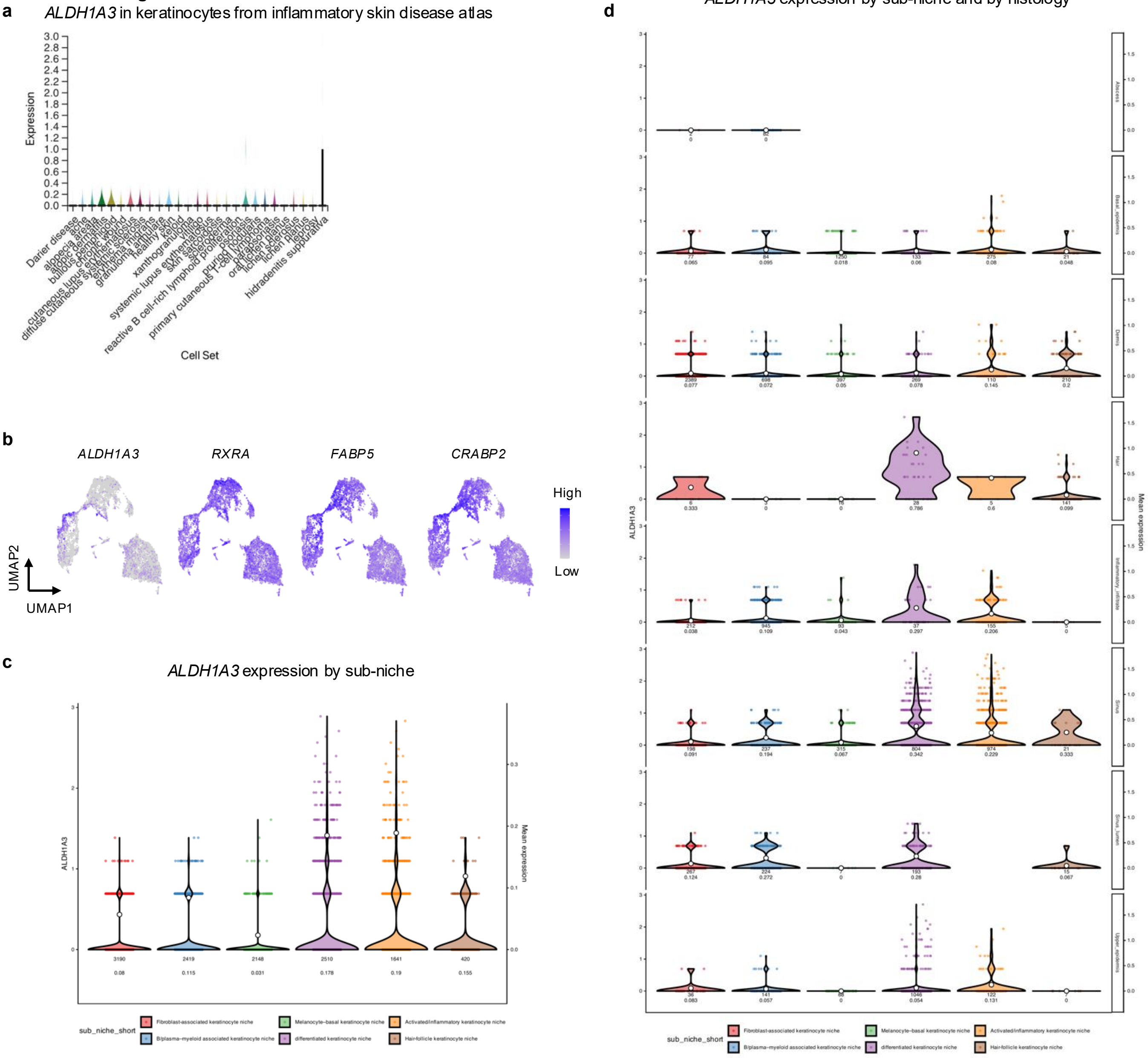

### Extended Data Fig. 9

NicheNet intercellular communication analysis in multi-stage HS cohort

**a** Top predicted ligands regulating tunnel signature

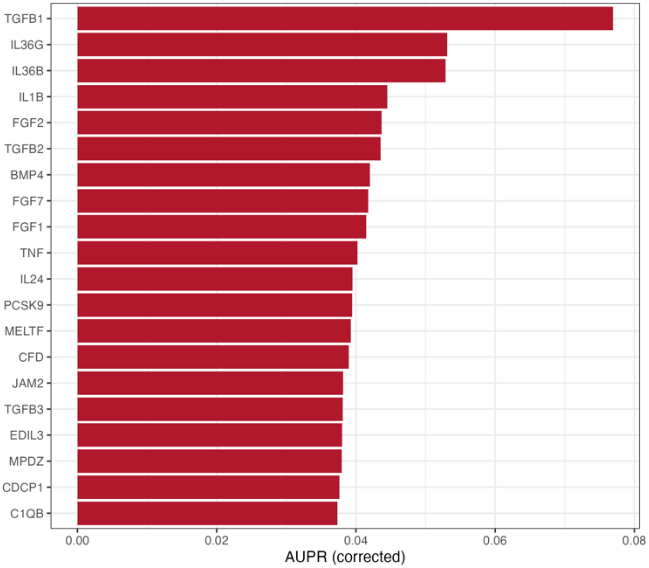



**b** Top predicted ligands regulating RA genes

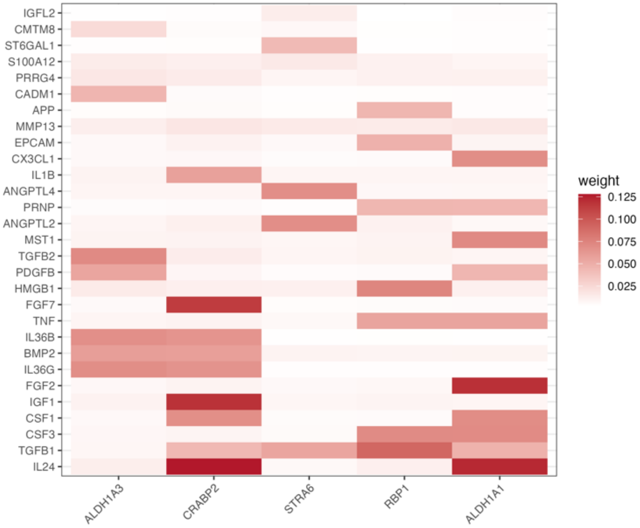



**c** RA-associated regulatory ligands by histology

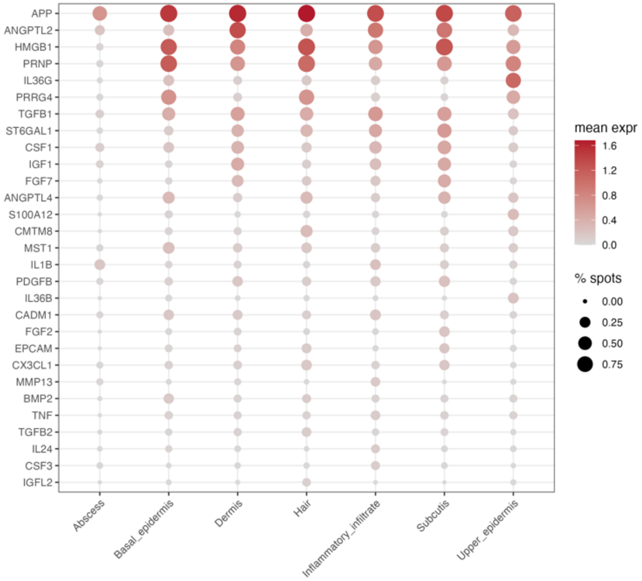

### Extended Data Fig. 10

**a** ST profiling of tunnel-containing HS skin

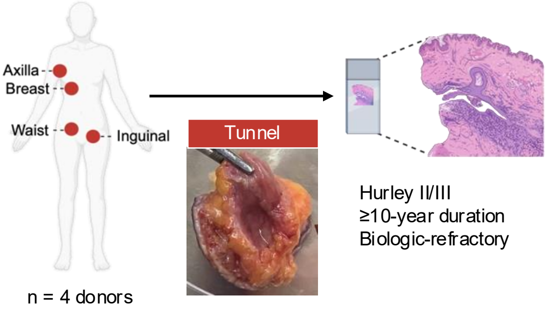


**b** Global HS transcriptome

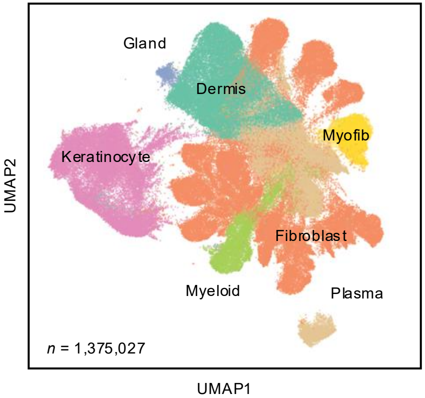


**c** Cell-type composition

| | HSR13 | HSR32 | HSR33 | HSR27 |
|---|---|---|---|---|
| Dermis | 17.0 | 22.7 | 11.8 | 26.1 |
| Fibroblast | 47.7 | 33.9 | 44.1 | 33.1 |
| Gland | 0.5 | 0.6 | 0.7 | 0.7 |
| Keratinocyte | 19.5 | 21.7 | 16.0 | 11.3 |
| Myeloid | 4.2 | 6.3 | 5.2 | 5.6 |
| Myofibroblast | 4.8 | 4.2 | 5.4 | 2.9 |
| Plasma cell | 6.2 | 10.6 | 16.9 | 20.3 |

Percent contribution: Low – High

**d**

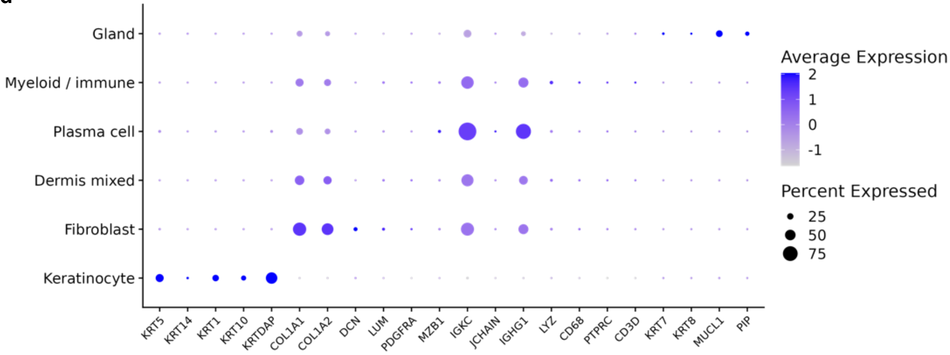


**e** Major HS cell types projected across the histologic spectrum of HS tunnel morphogenesis

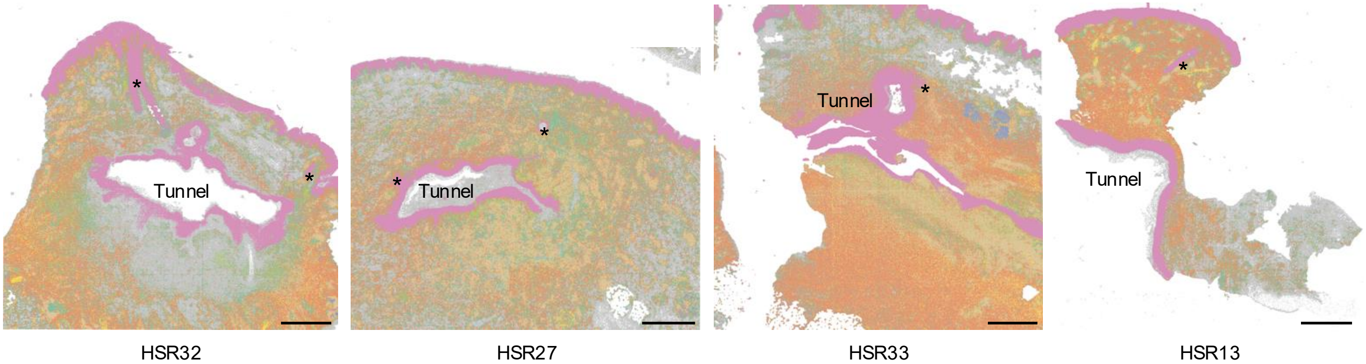

### Extended Data Fig. 11

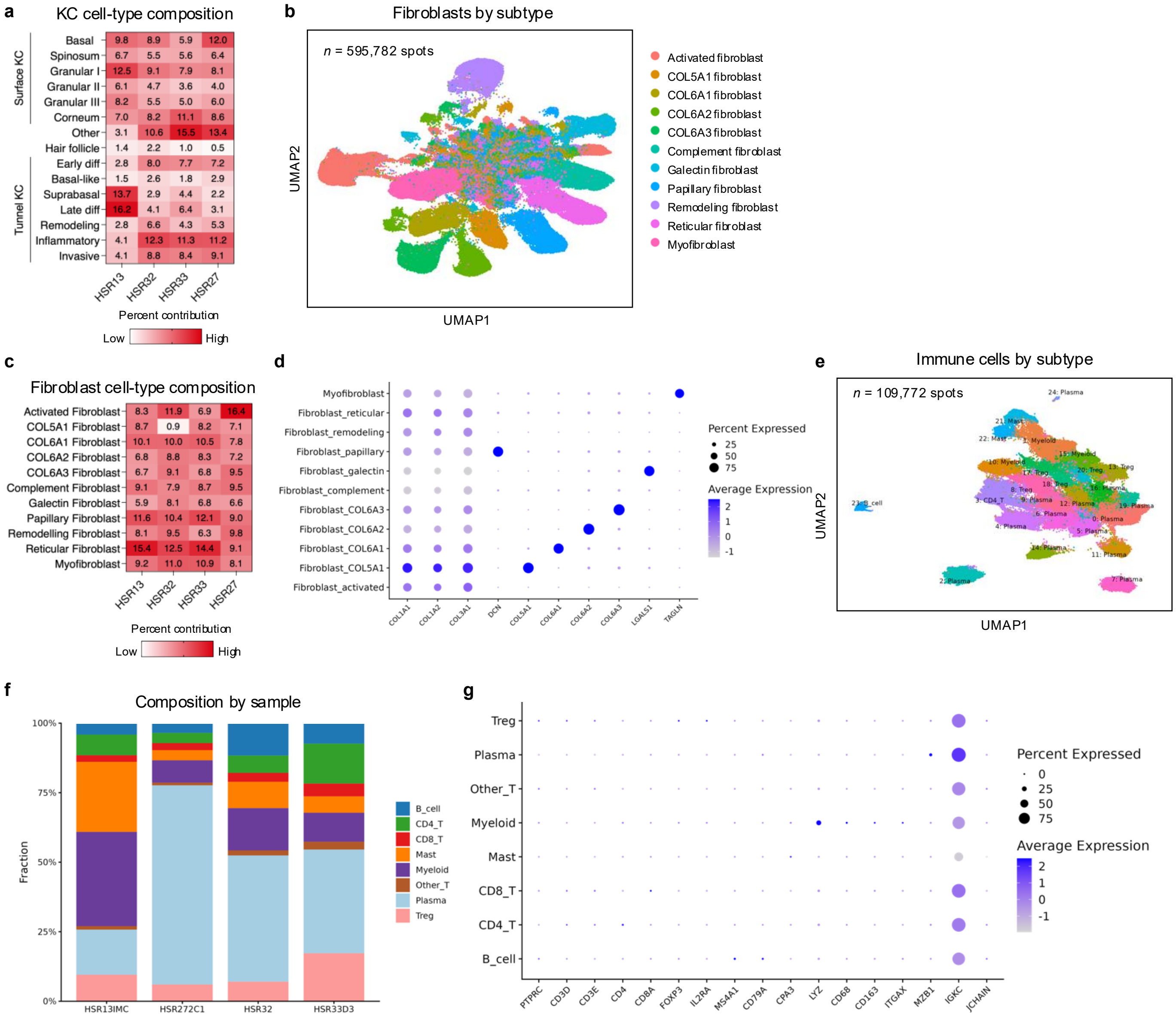

### Extended Data Fig. 12

**a** CD4$^+$ T cells by RCTD proportion

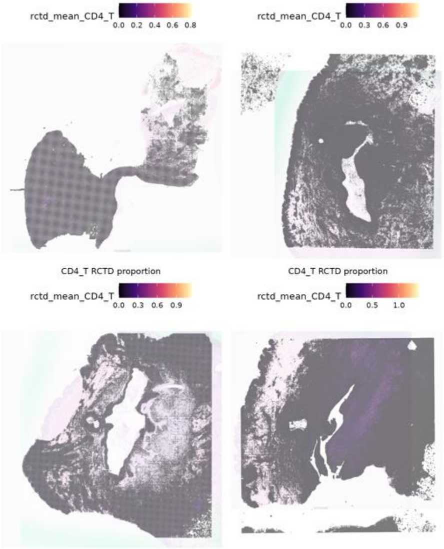


**b** CD8$^+$ T cells by RCTD proportion

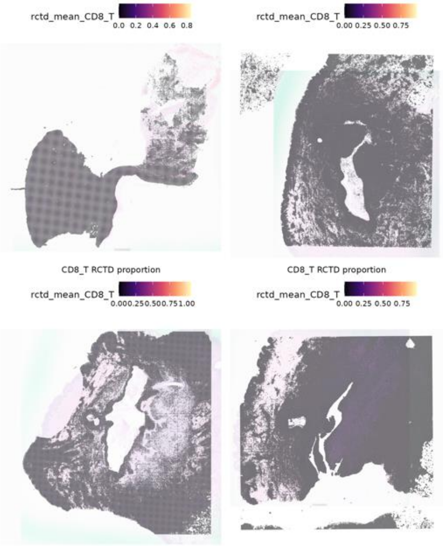


**c** Treg cells by RCTD proportion

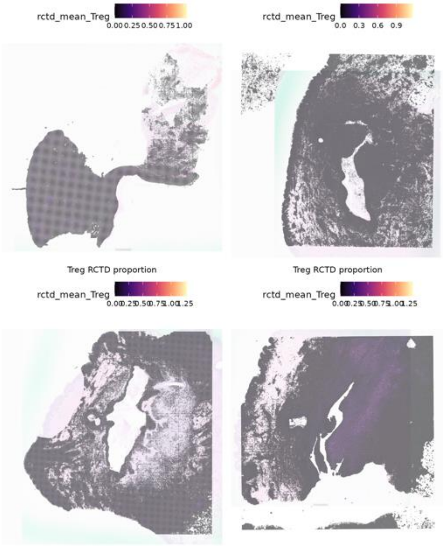


**d** B cells by RCTD proportion

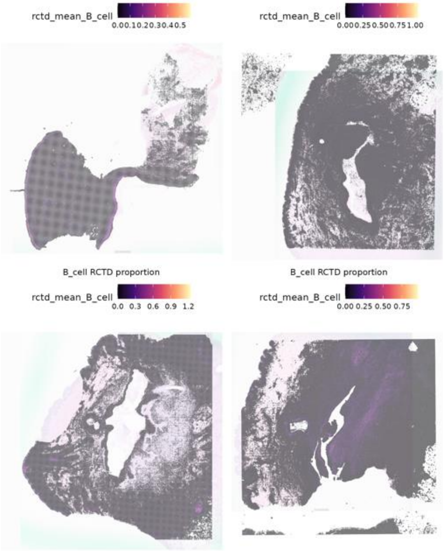


**e** Mast cells by RCTD proportion

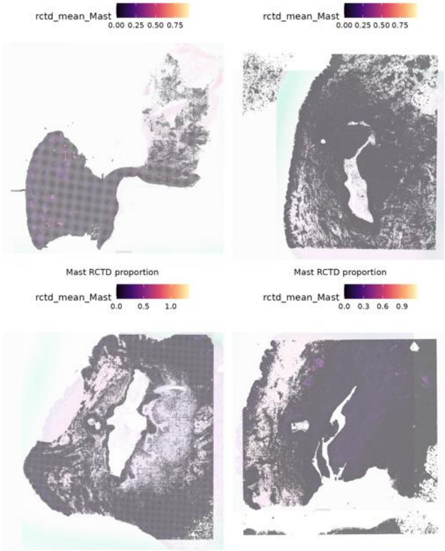


**f** Myeloid cells by RCTD proportion

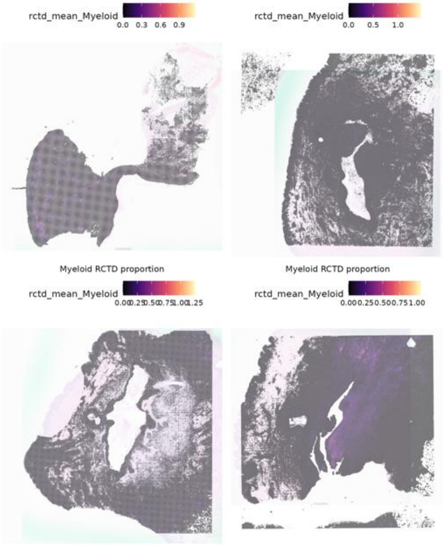

### Extended Data Fig. 13

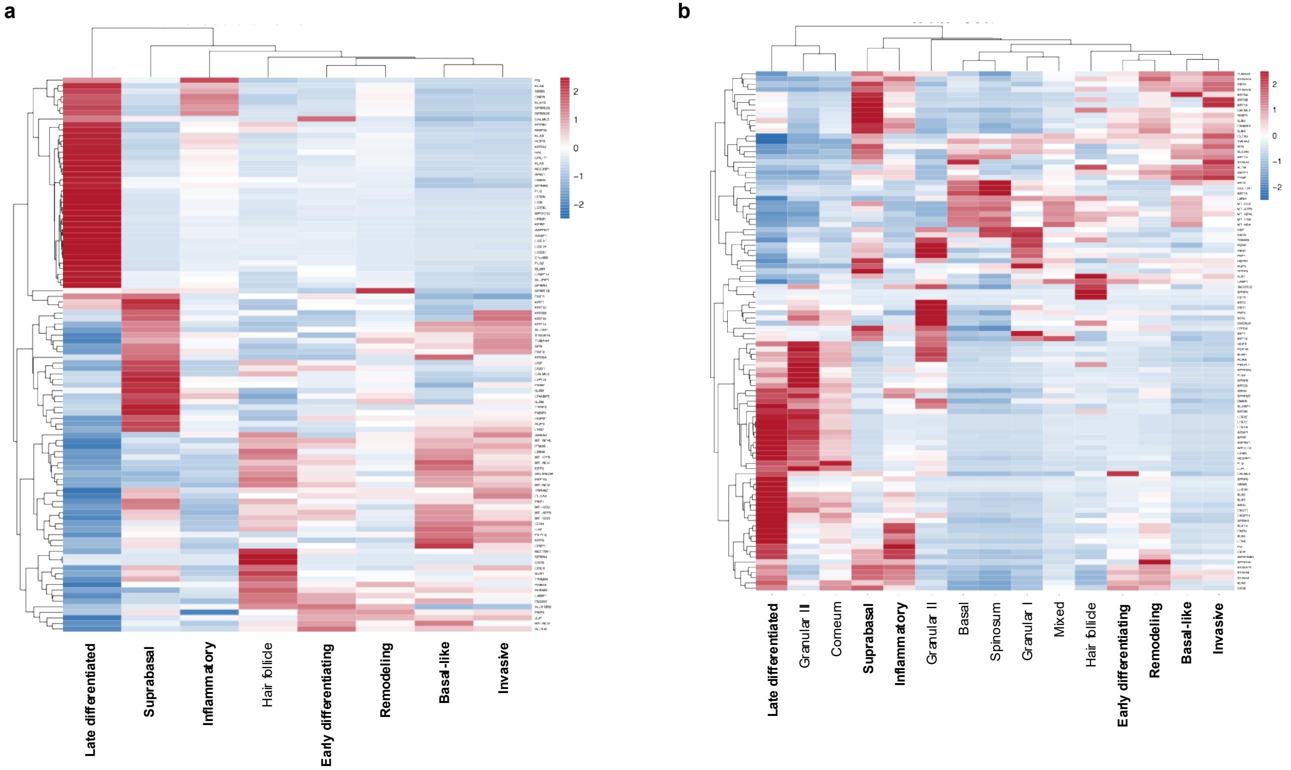

### Extended Data Fig. 14

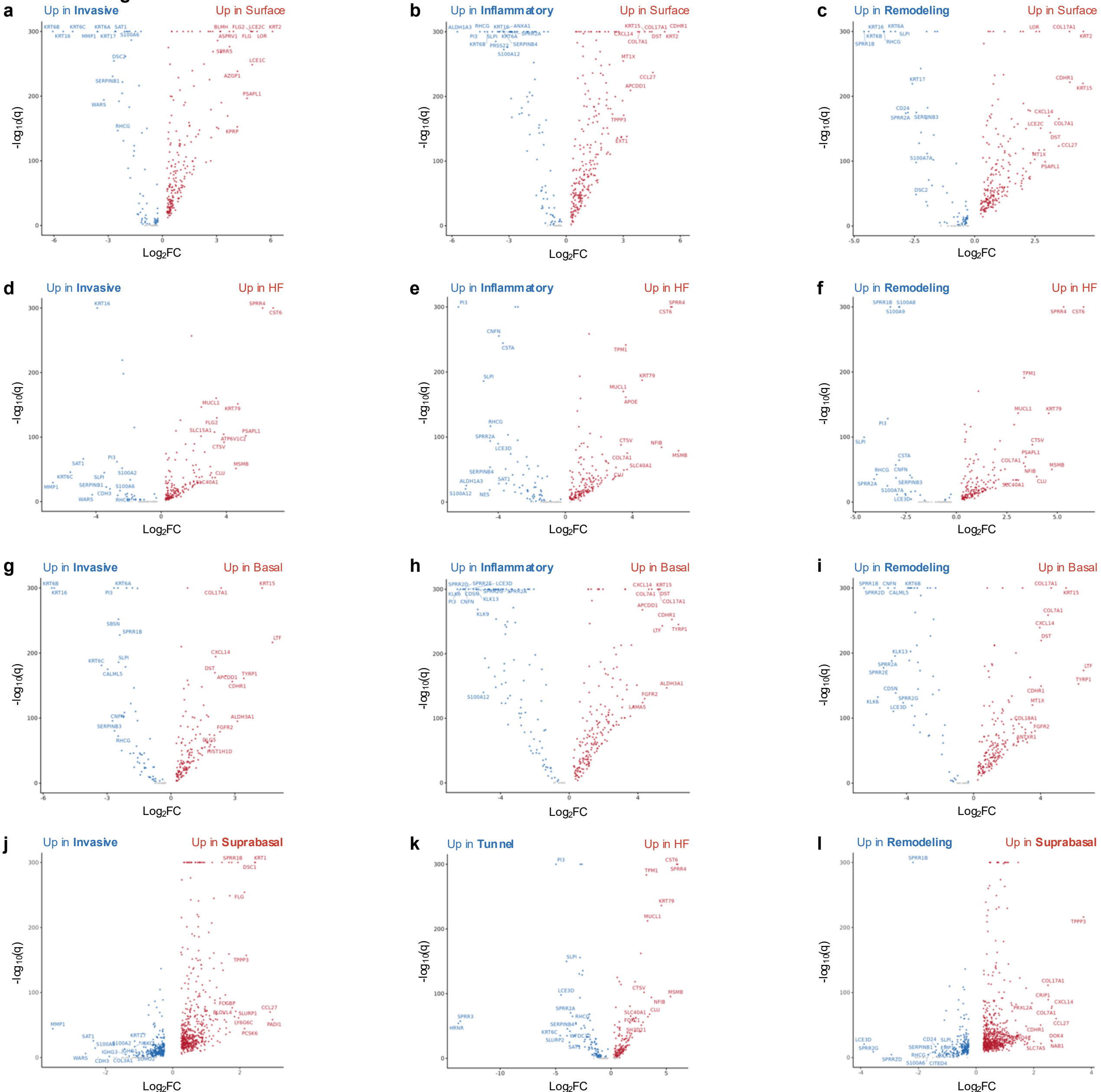

### Extended Data Fig. 15

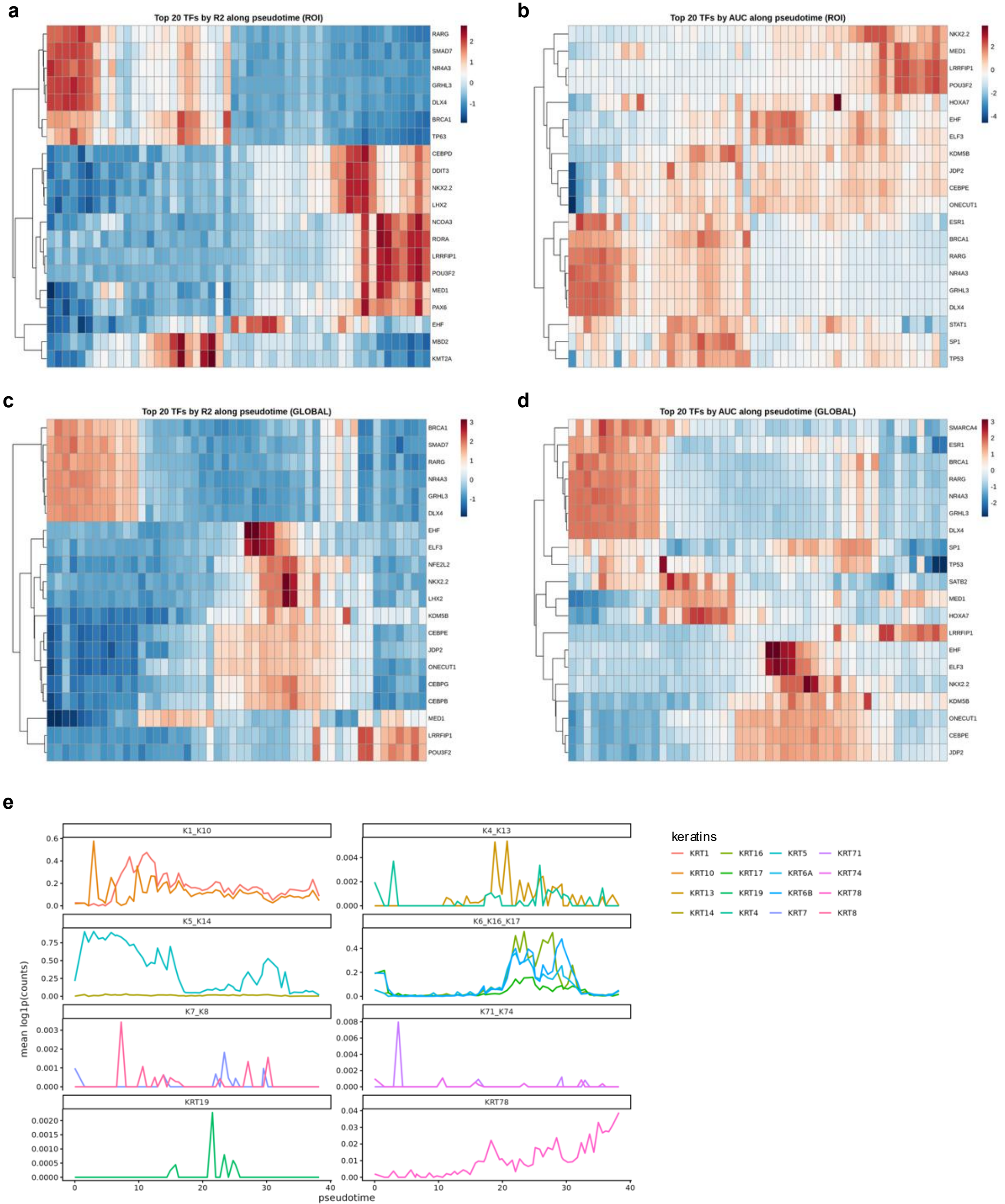

### Extended Data Fig. 16

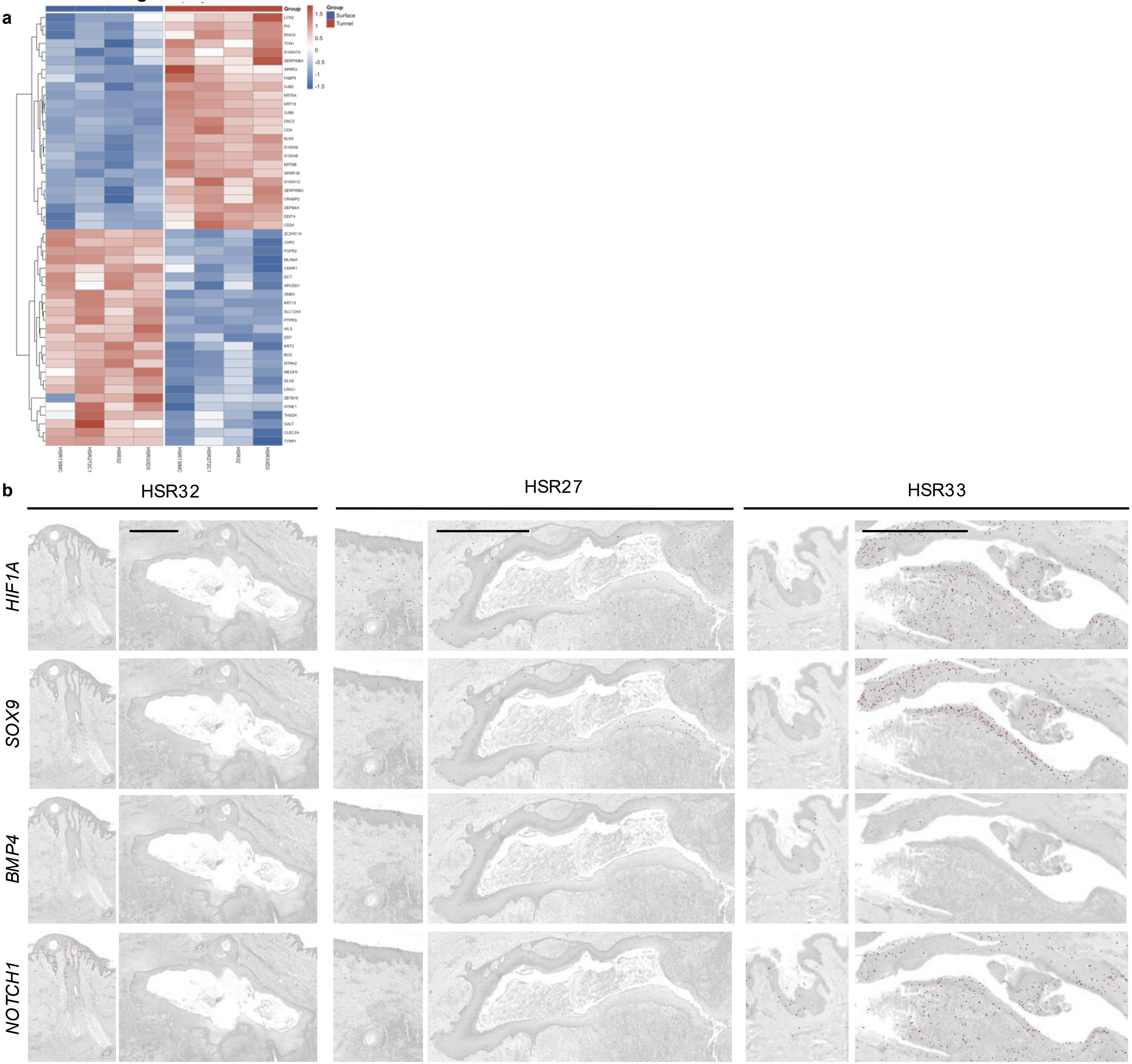

### Extended Data Fig. 17

**a** RA signaling landscape in advanced HS cohort (CellChat)

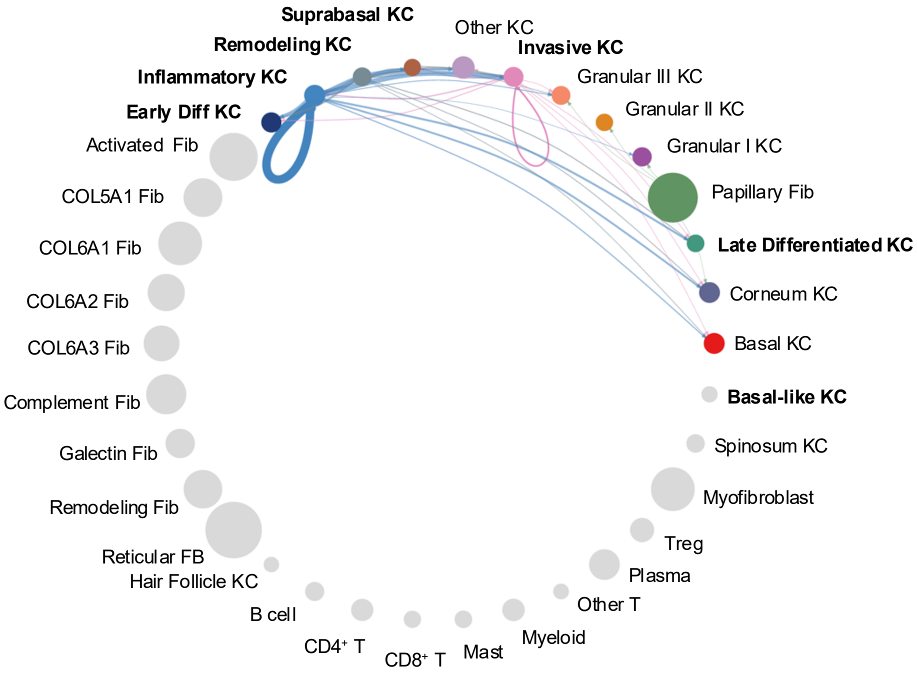


**b** Advanced HS Cohort: Top L-R pairs among RA signaling

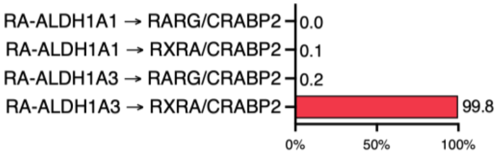

### Extended Data Fig. 18

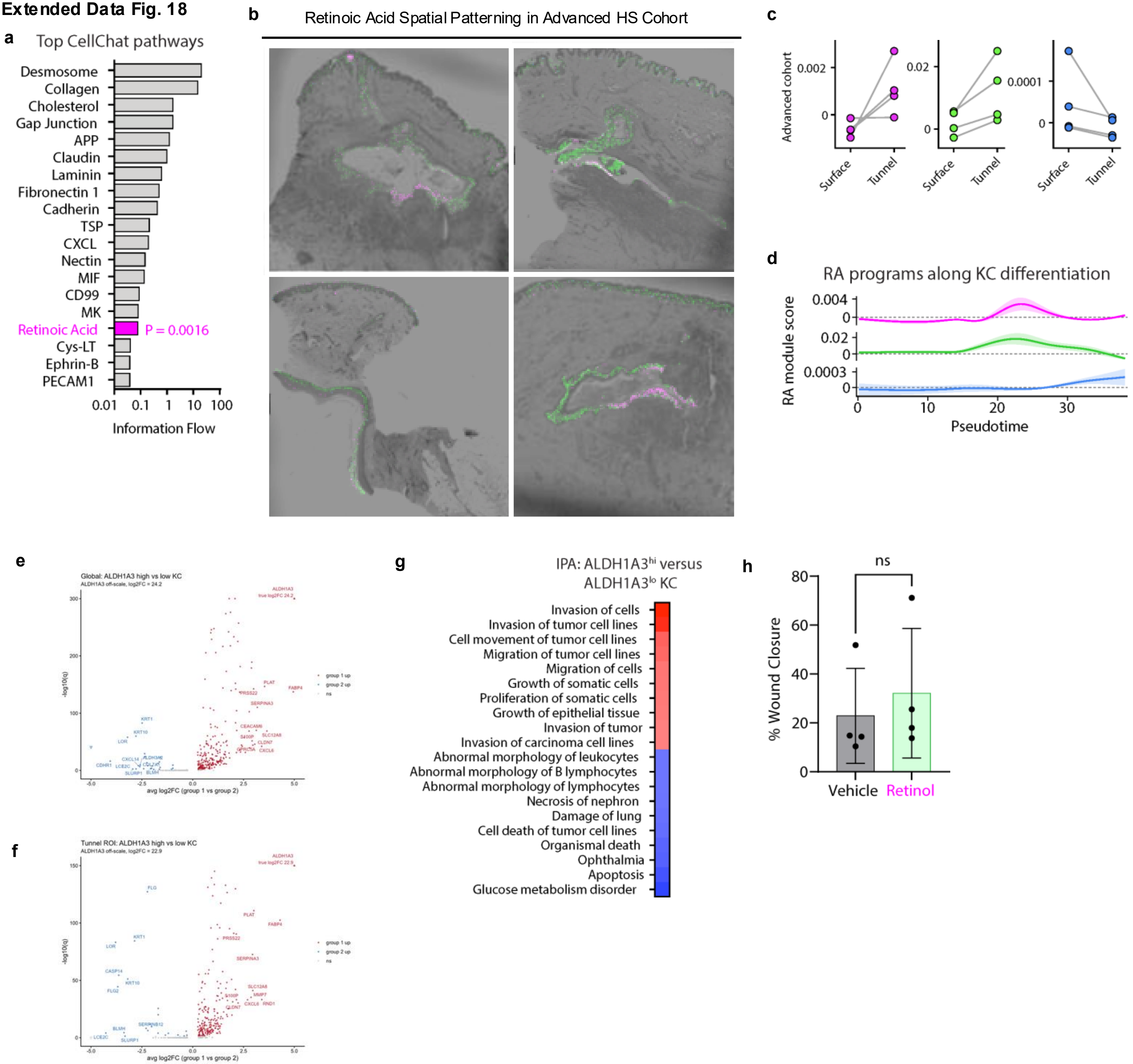

### Extended Data Fig. 19

**a**

| Sample | RA present | # interactions |
| --- | --- | --- |
| HS01 | Yes | 250 |
| HS02 | Yes | 169 |
| HS03 | Yes | 456 |
| HS04 | Yes | 405 |
| HS05 | Yes | 156 |
| HS06 | Yes | 213 |
| HS07 | Yes | 249 |
| HS08 | Yes | 200 |
| HS09 | Yes | 271 |
| HS10 | Yes | 56 |
| HS11 | Yes | 355 |
| HS12 | Yes | 257 |
| HS13 | Yes | 41 |
| HS14 | Yes | 207 |
| HS15 | Yes | 234 |
| HS16 | Yes | 7 |

**b**

| Source | Target | L-R pair | Samples sig. | Combined p |
| --- | --- | --- | --- | --- |
| Activated/inflammatory keratinocyte niche | Activated/inflammatory keratinocyte niche | RA-ALDH1A3 -> RARG_CRABP2 | 7/16 | 2.98e-14 |
| Activated/inflammatory keratinocyte niche | Activated/inflammatory keratinocyte niche | RA-ALDH1A3 -> RXRA_CRABP2 | 7/16 | 7.64e-14 |
| Activated/inflammatory keratinocyte niche | differentiated keratinocyte niche | RA-ALDH1A3 -> RXRA_CRABP2 | 7/16 | 1.37e-13 |
| LRRC 15+ activated fibroblasts niche | LRRC 15+ activated fibroblasts niche | RA-ALDH1A1 -> RARG_CRABP2 | 8/15 | 1.59e-13 |
| Dermal-epidermal interface fibroblast niche | Dermal-epidermal interface fibroblast niche | RA-ALDH1A1 -> RXRB_CRABP2 | 7/15 | 2.63e-12 |
| Dermal-epidermal interface fibroblast niche | Dermal-epidermal interface fibroblast niche | RA-ALDH1A1 -> RARA_RXRA_CRABP2 | 7/15 | 3.28e-12 |
| Dermal-epidermal interface fibroblast niche | Dermal-epidermal interface fibroblast niche | RA-ALDH1A1 -> RARA_CRABP2 | 7/15 | 3.28e-12 |
| Dermal-epidermal interface fibroblast niche | LRRC 15+ activated fibroblasts niche | RA-ALDH1A1 -> RARG_CRABP2 | 7/15 | 3.28e-12 |
| Dermal-epidermal interface fibroblast niche | LRRC 15+ activated fibroblasts niche | RA-ALDH1A1 -> RXRA_CRABP2 | 6/15 | 4.47e-12 |
| Activated/inflammatory keratinocyte niche | differentiated keratinocyte niche | RA-ALDH1A3 -> RARG_CRABP2 | 7/16 | 4.61e-12 |

**c**

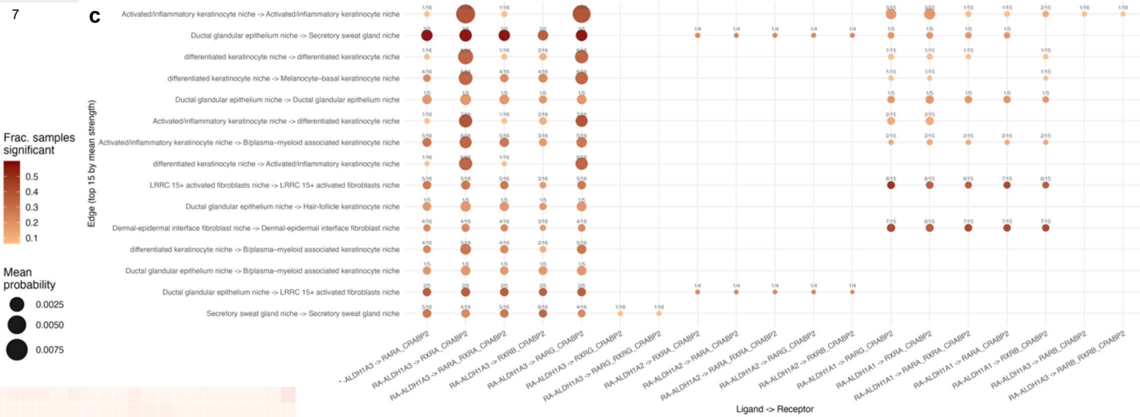


**d**

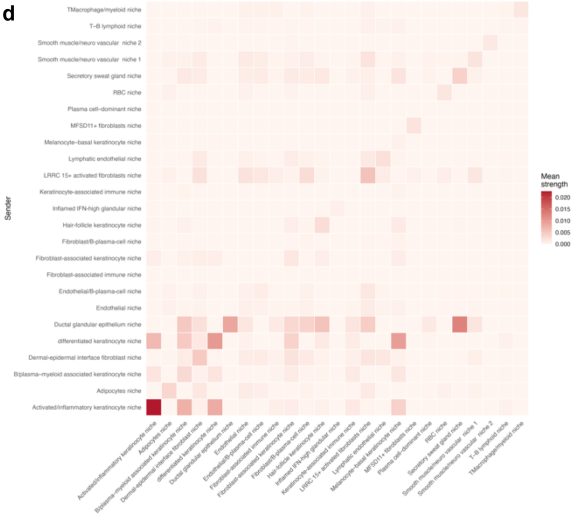

### Extended Data Fig. 20

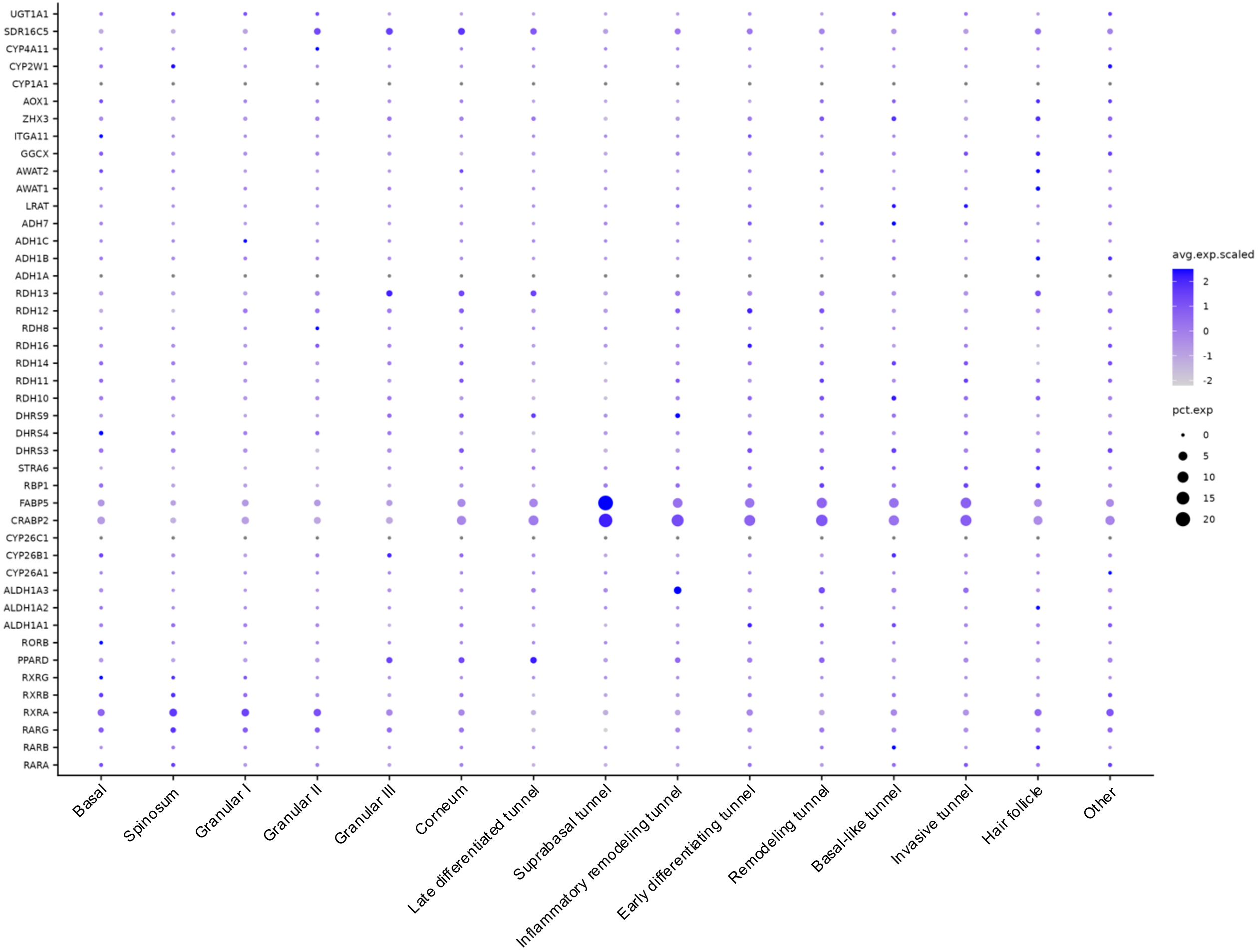

### Extended Data Fig. 21

**a**

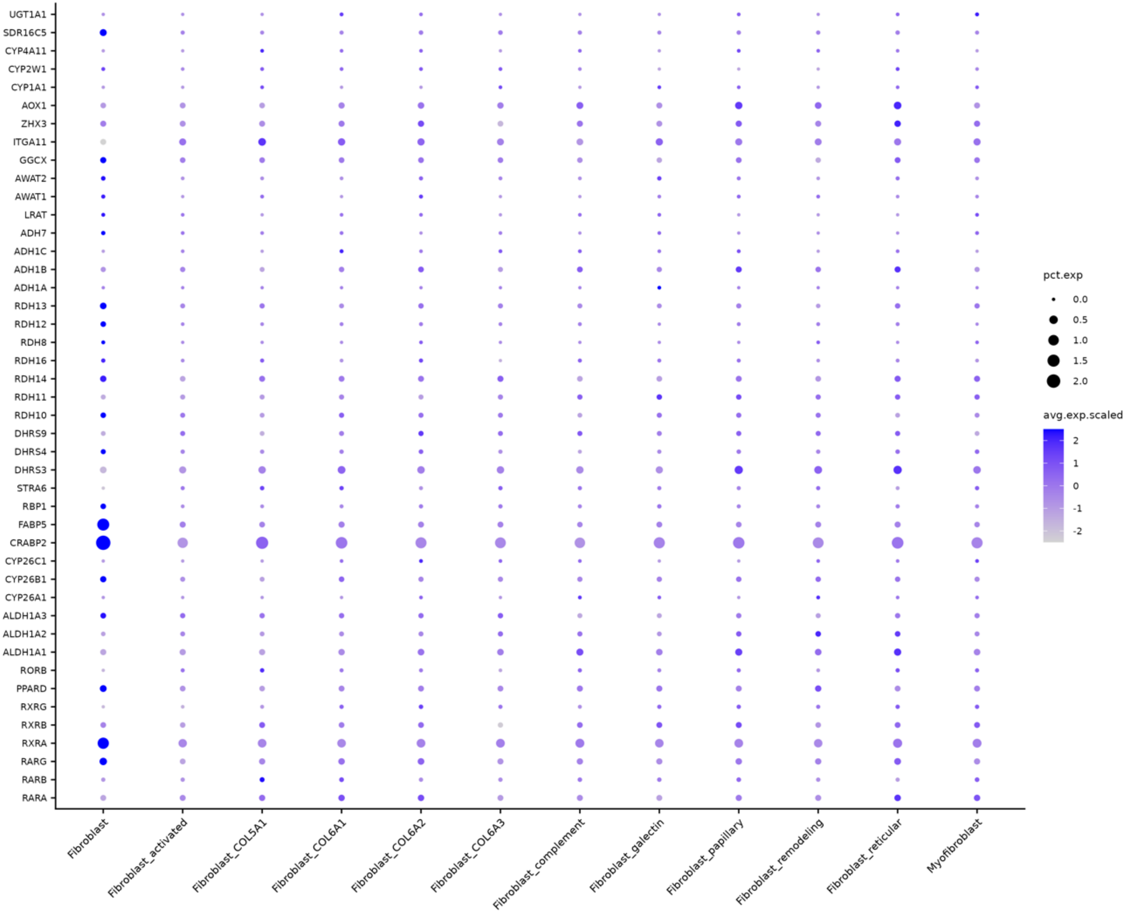



**b**

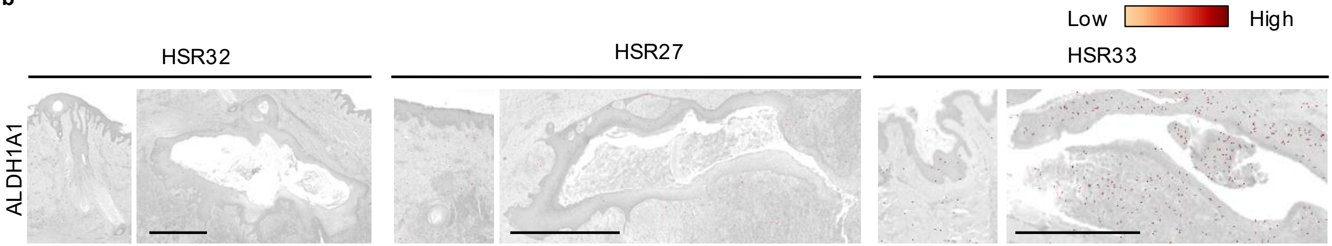

### Extended Data Fig. 22

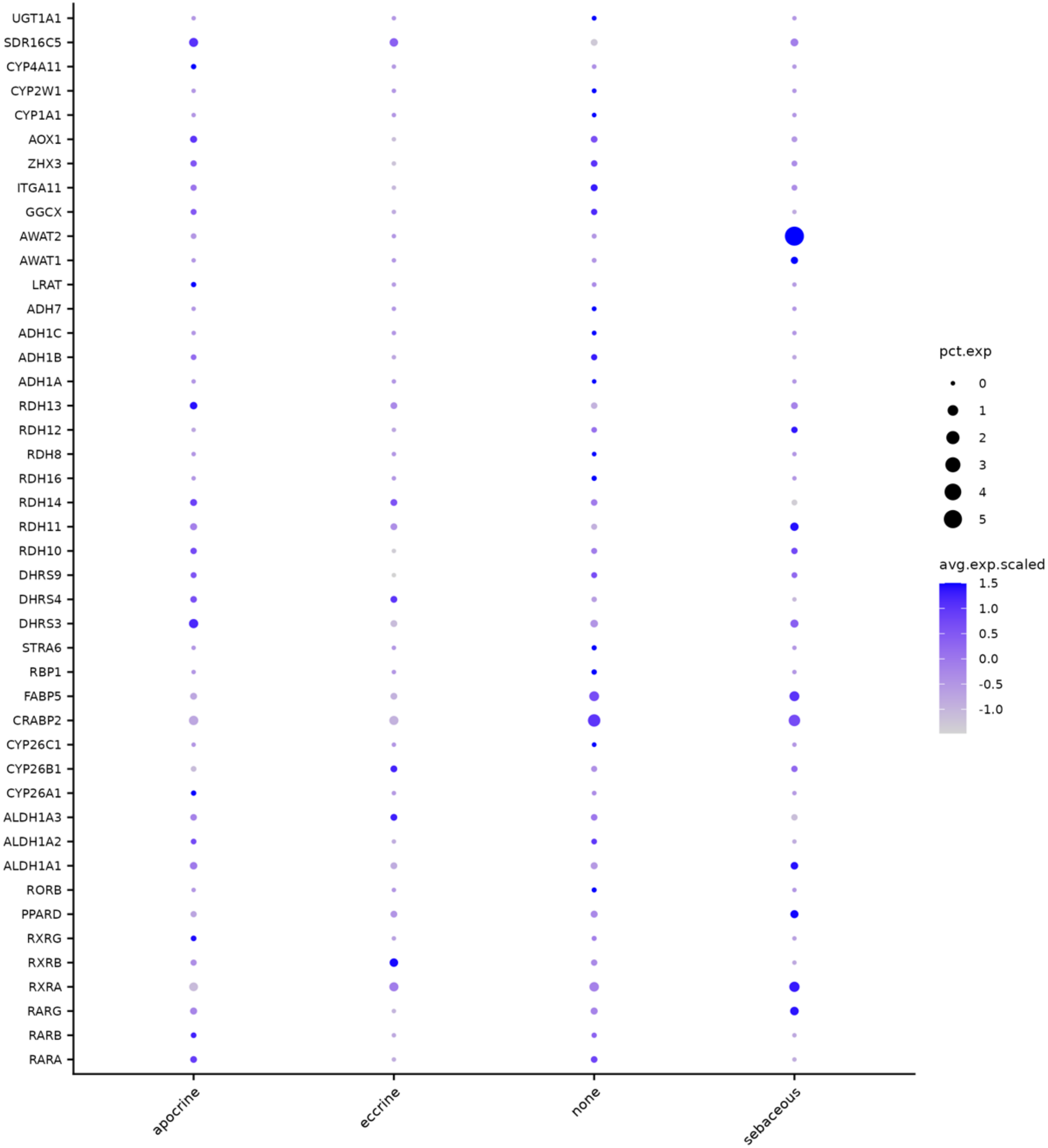

### Extended Data Fig. 23

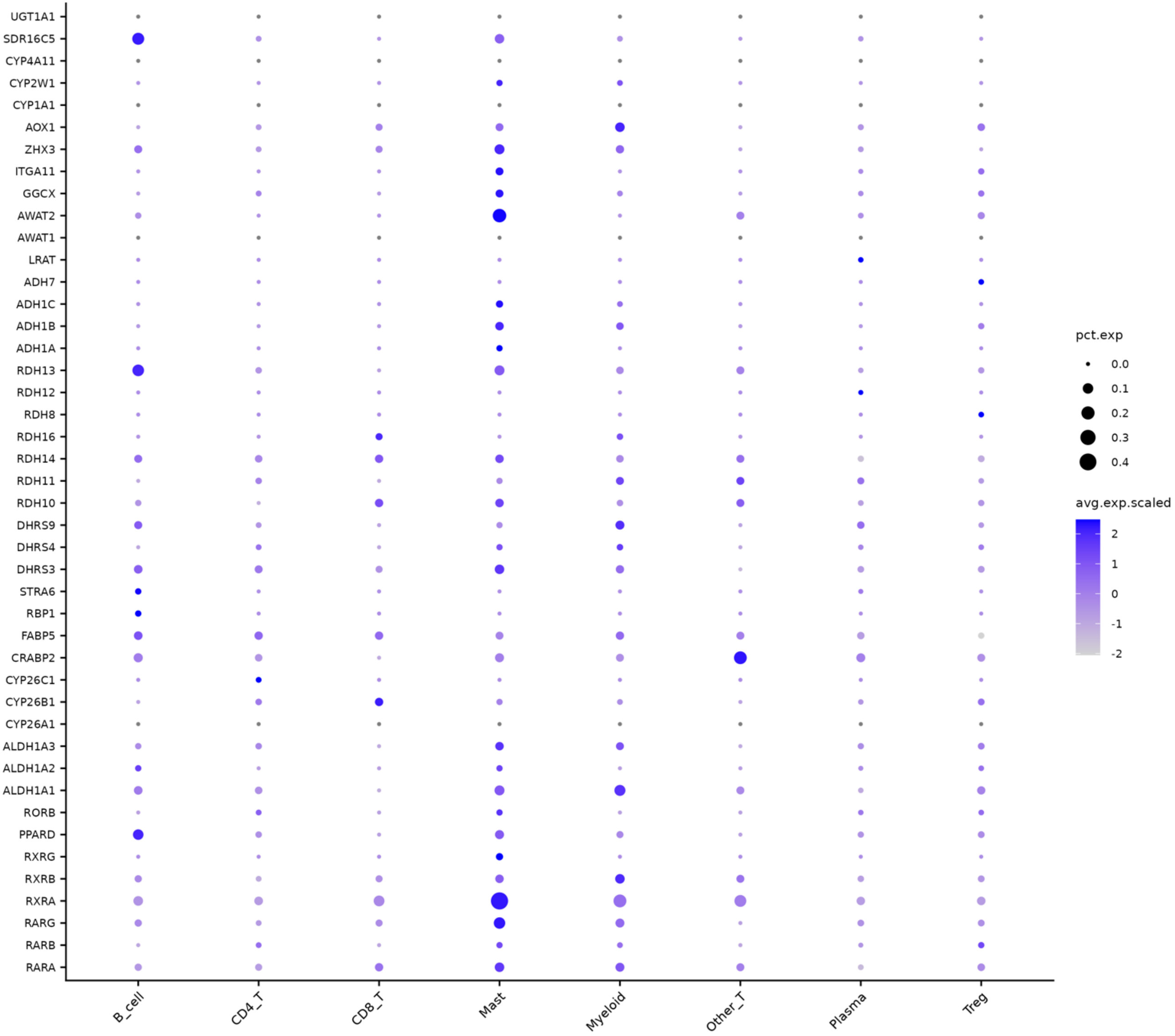

### Extended Data Fig. 24

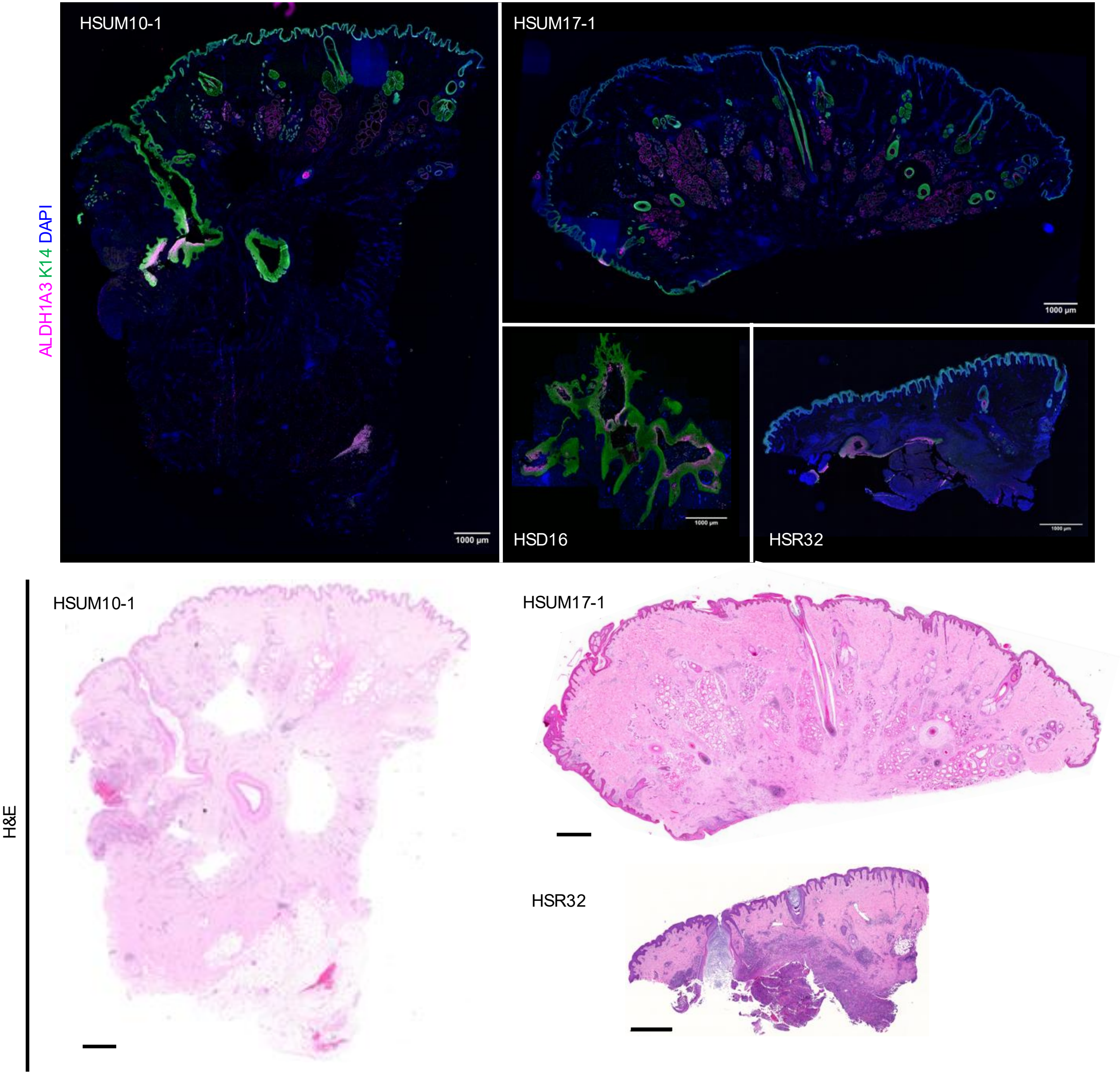

### Extended Data Fig. 25

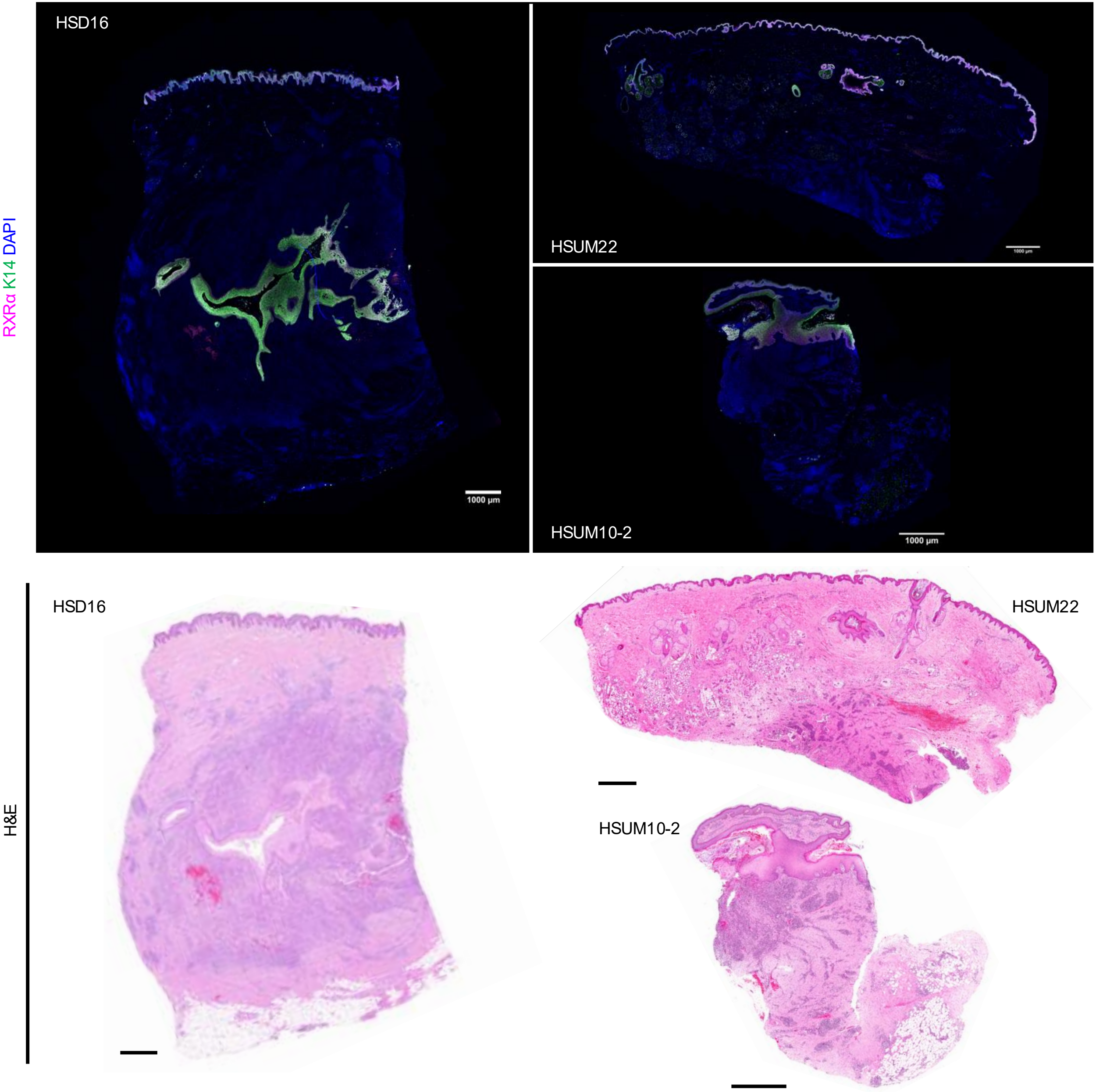

### Extended Data Fig. 26

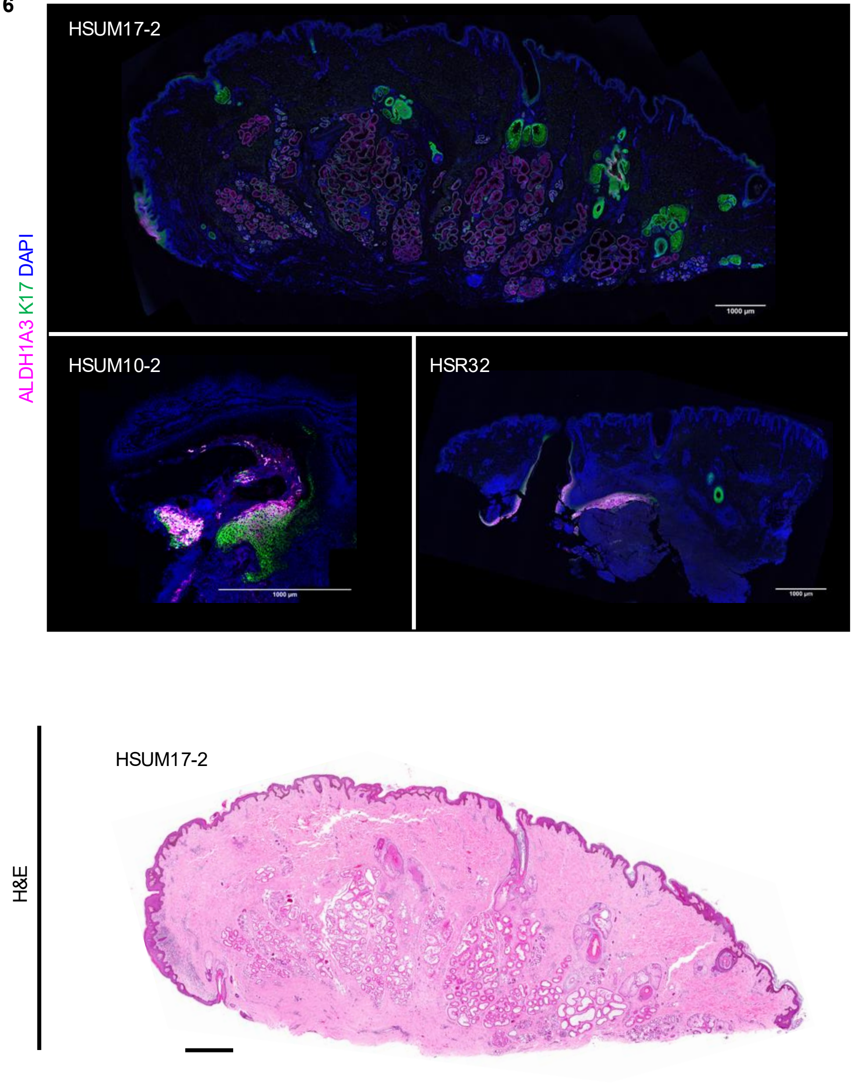

### Extended Data Fig. 27

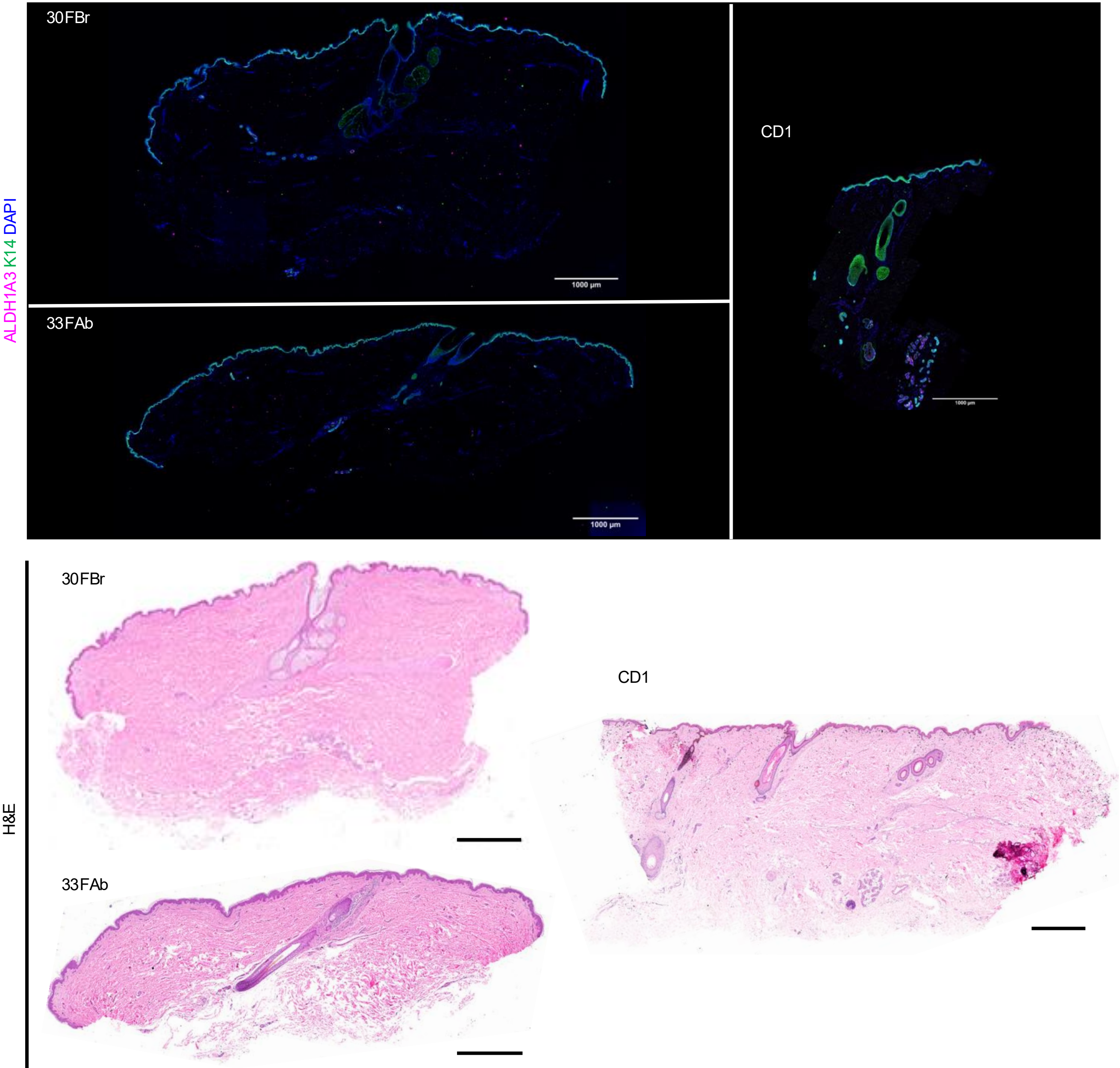

### Extended Data Fig. 28

**a**

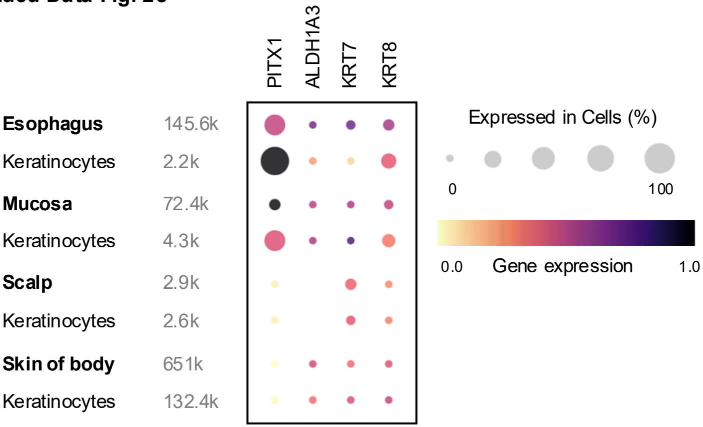


**b**

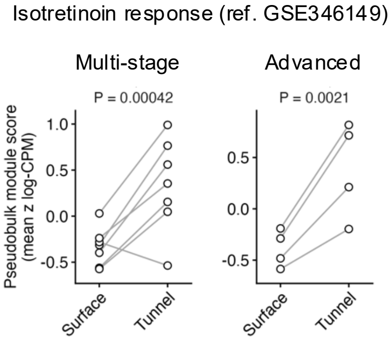

### Extended Data Fig. 29

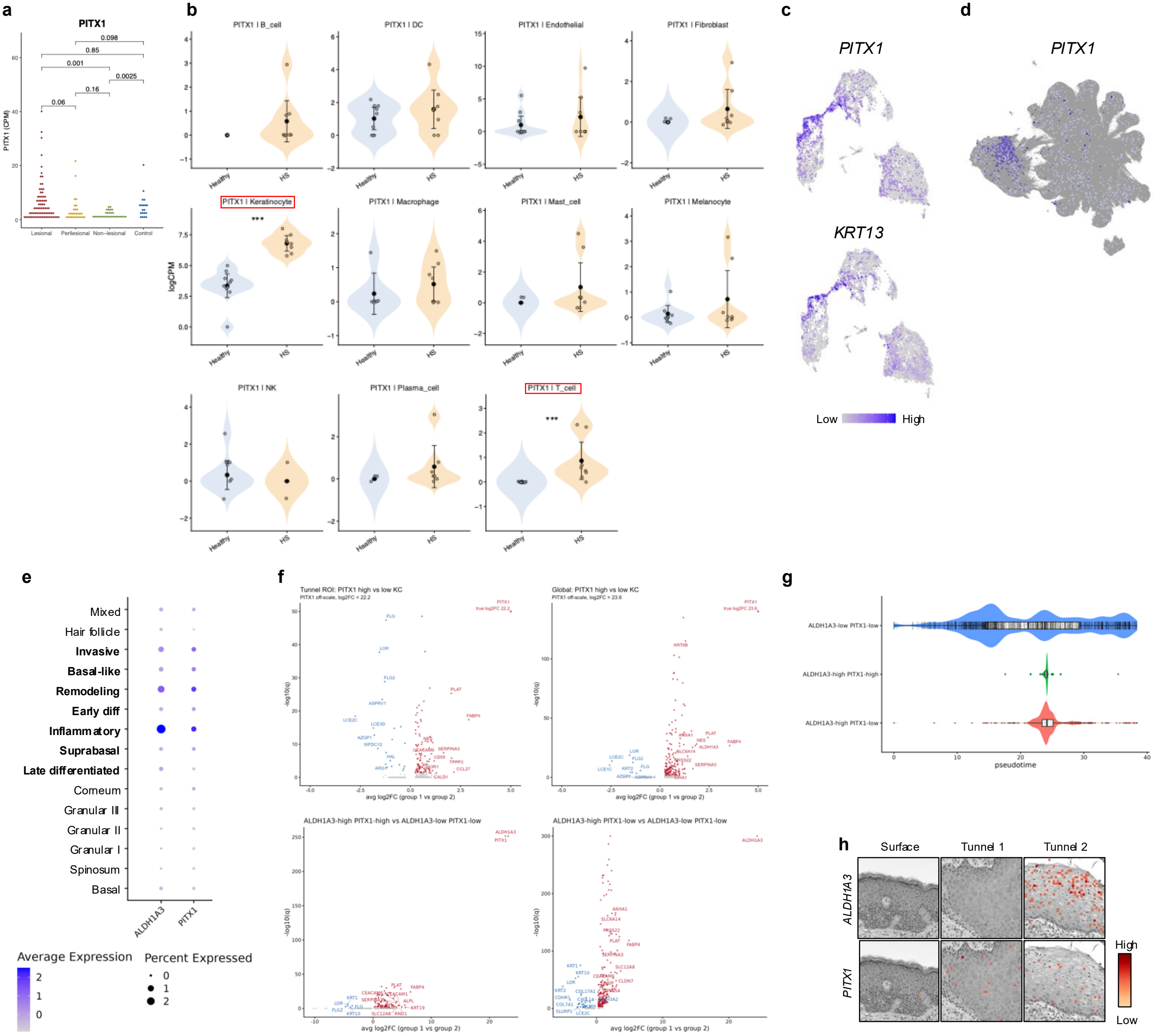

### Extended Data Fig. 30

**a** Dox-inducible Pitx1 epidermal overexpression

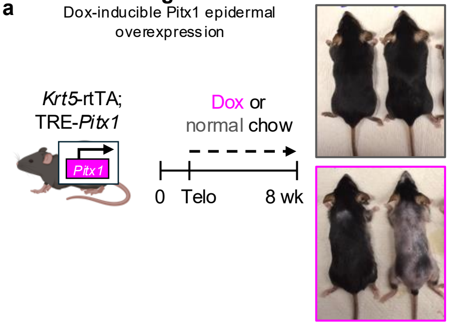


**b** Presence of lesion

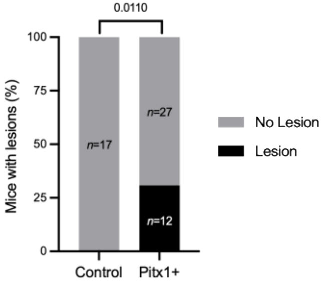


**c**

| | Sex | Total mice | Mice with lesion (%) | *P* |
| --- | --- | --- | --- | --- |
| Control | Male | 11 | 0 (0) | 1 |
| | Female | 6 | 0 (0) | |
| *Pitx1+* | Male | 25 | 6 (24) | 0.22<br>10 |
| | Female | 14 | 6 (43) | |

**d**

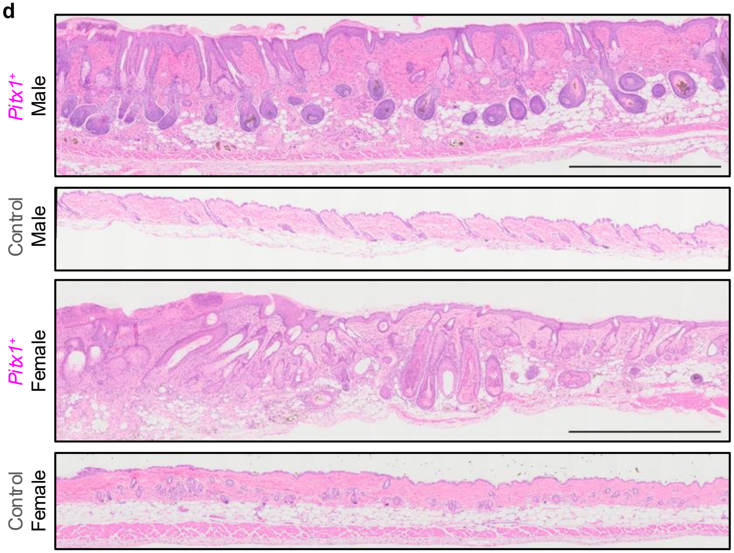


**e** SG area

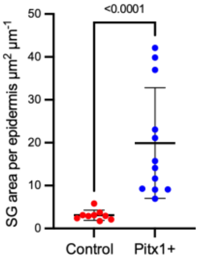


**f** SG area

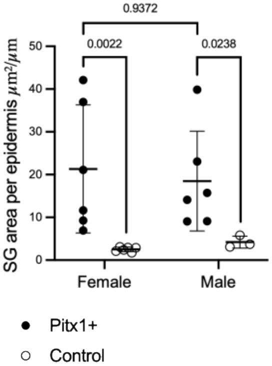


**g** Cytokine activity in $Pitx1^+$ keratinocytes

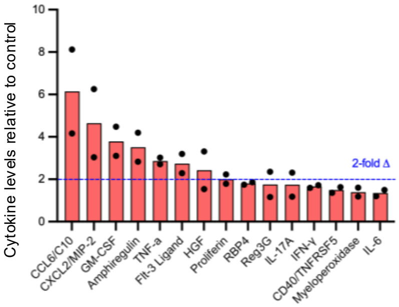


**h** DR5 RARE enrichment at PITX1 sites

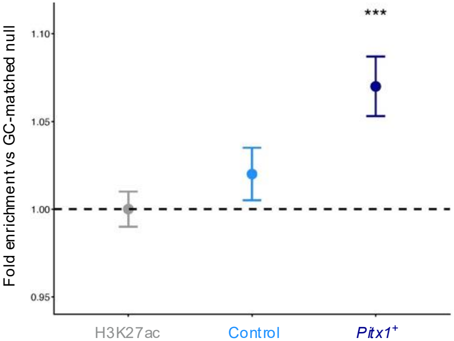

### Extended Data Fig. 31

**a** Follow-up time in Isotretinoin Cohort versus No Isotretinoin Cohort

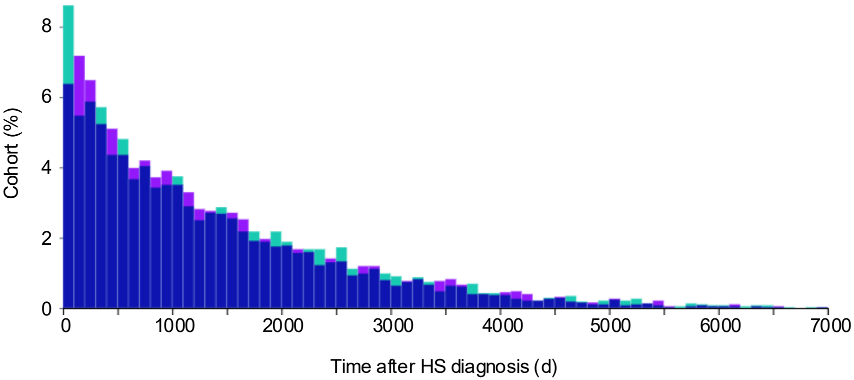


**b** Propensity score matching of Isotretinoin Cohort and No Isotretinoin Cohort

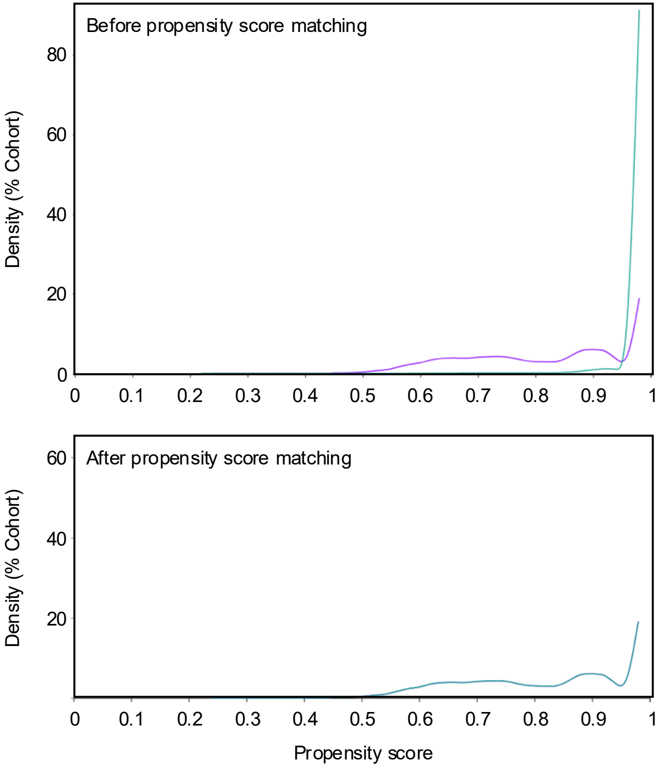
