## Supplemental Table 1. for "Retinoic acid-mediated epithelial reprogramming drives tube morphogenesis in hidradenitis suppurativa"

Supplementary Table 1. Baseline characteristics of hidradenitis suppurativa cohort

| Study Code | **Disease** | **Application** | **Gender** | **Age** | **Ethnicity** | **Clinical severity** | **HS duration** | **Location** |
| --- | --- | --- | --- | --- | --- | --- | --- | --- |
| HSR32-C11 | HS | Visium HD spatial transcriptomics | F | 26 | White | Hurley 3 | >10 years | Inguinal |
| HSR33-D3v2 | HS | Visium HD spatial transcriptomics | F | 46 | Hispanic | Hurley 3 | >10 years | Axilla |
| HSR27-2C1 | HS | Visium HD spatial transcriptomics | F | 36 | Hispanic, White | Hurley 3 | >10 years | Medial Waist |
| HSR13-IMC | HS | Visium HD spatial transcriptomics | F | 48 | White | Hurley 2 | >10 years | Intermammary cleft |
| HS01 | HS | Visium spatial transcriptomics | F | 21 | White | Hurley 1 | 5 years | Inguinal |
| HS02 | HS | Visium spatial transcriptomics | M | 29 | White | Hurley 2 | ≥0.5 years | Axilla |
| HS03 | HS | Visium spatial transcriptomics | F | 26 | White | Hurley 2 | ~1 year | Axilla |
| HS04 | HS | Visium spatial transcriptomics | M | 27 | MENA | Hurley 2 | 7 years | Gluteal |
| HS05 | HS | Visium spatial transcriptomics | M | 50 | MENA | Hurley 3 | 12 years | Axilla |
| HS06 | HS | Visium spatial transcriptomics | F | 41 | White | Hurley 2 | 10 years | Inguinal |
| HS07 | HS | Visium spatial transcriptomics | F | 27 | MENA | Hurley 2 | ~10 years | Inguinal |
| HS08 | HS | Visium spatial transcriptomics | M | 41 | MENA | Hurley 2 | ~19 years | Axilla |
| HS09 | HS | Visium spatial transcriptomics | M | 66 | White | Hurley 3 | Since childhood | Gluteal, perineum |
| HS10 | HS | Visium spatial transcriptomics | F | 15 | White | Hurley 2 | 3 years | Inguinal |
| HS11 | HS | Visium spatial transcriptomics | F | 21 | White | Hurley 2 | ~6 years | Inguinal |
| HS12 | HS | Visium spatial transcriptomics | M | 35 | MENA | Hurley 3 | ~1–2 years | Axilla |
| HS13 | HS | Visium spatial transcriptomics | F | 39 | White | Hurley 3 | ~9 years | Inguinal |
| HS14 | HS | Visium spatial transcriptomics | M | 53 | White | Hurley 2 | 15 years | Axilla |
| HS15 | HS | Visium spatial transcriptomics | M | 36 | White | Hurley 2 | ~9 years | Axilla |
| HS16 | HS | Visium spatial transcriptomics | F | 49 | White | Hurley 2 | >5 years | Inguinal |
| HSUM14 | HS | IF: CRABP2/FABP5/K14 | F | 34 | White, Hispanic | Hurley 2 | 15 years | Axilla |
| HSR48 | HS | IF: CRABP2/FABP5/K14 | F | 31 | Black | Hurley 3 | / | Axilla |
| HSUM10 | HS | IF: CRABP2/FABP5/ALDH1A3/K14; ALDH1A3/K17/DAPI; RXRA/ALDH1A3/DAPI; RNAscope PITX1/ALDH1A3/K14/DAPI | M | 46 | White | Hurley 2 | 31 years | Axilla |
| HSUM17 | HS | IF: ALDH1A3/K14/DAPI; ALDH1A3/K14/K17; Alclan Blue-PAS Staining | F | 19 | Black | Hurley 2 | / | Axilla |
| HSD16 | HS | IF: ALDH1A3/K14/DAPI; RXRA/ALDH1A3/DAPI; Alclan Blue-PAS Staining | F | 18 | Black, Non-hispanic | Hurley 3 | 8 years | Thigh |
| HSR33 | HS | IF: CRABP2/FABP5/K14 | F | 46 | Hispanic | Hurley 3 | / | Axilla |
| HSR32 | HS | IF: CRABP2/FABP5/ALDH1A3/K14 | F | 26 | White | Hurley 3 | / | Axilla |
| HSR22 | HS | IF: RXRA/ALDH1A3/DAPI | F | 22 | White | Hurley 2 | / | Axilla |
| HSR68 | HS | Alclan Blue-PAS | M | 47 | White, Hispanic | Hurley 3 | / | Thigh |
| CD01 | Healthy | Alclan Blue-PAS; Migration Assay | F | 53 | Black, Non-hispanic | / | / | Breast |
| HSR71 | HS | Tunnel outgrowth assay | M | 78 | White | Hurley 3 | / | Thigh |
| HSR72 | HS | Tunnel outgrowth assay | M | 72 | White, Hispanic | Hurley 3 | / | Axilla |
| HSUM29 | HS | Tunnel outgrowth assay | M | 31 | White, Non-hispanic | Hurley 2 | / | Axilla |
| 40Fthigh | Healthy | Migration assay | F | 40 | / | / | / | Thigh |
| CD05 | Healthy | Migration assay | F | 31 | Black | / | / | Breast |
| CD08 | Healthy | Migration assay | F | 55 | Black | / | / | Axilla |
| HSR52 | HS | Migration assay | F | 37 | White, Hispanic | Hurley 3 | / | Axilla |
| HSR65 | HS | Migration assay | F | 13 | White, Hispanic | Hurley 3 | / | Axilla |
| HSR66 | HS | Migration assay | F | 22 | | | | |
| HSD01 | HS | Migration assay | F | 28 | / | Hurley 3 | / | Axilla |
